# Targeting Aging-Associated GDF-15 Enhances Antitumor Immunity in Pancreatic Cancer

**DOI:** 10.64898/2026.12.06.767341

**Authors:** Emma Kartalia, Sara E. Young, Johnathan D. DeBetta, Iyinye Okulate, Benjamin Barrett, Nicole E. Gross, Alexei G. Hernandez, Yanyi Sun, Jae W. Lee, Kayla J. Bendinelli, James M. Leatherman, Soren Charmsaz, Edwin Y. He, Kerui Li, Todd D. Armstrong, Jayalaxmi Suresh Babu, Saumya Y. Maru, Jose Medina-Echeverz, Jacquelyn W. Zimmerman, Amanda L. Huff, Mark Yarchoan, Mitchell E. Fane, Yash Chhabra, Markus Haake, Jörg Wischhusen, Eric S. Christenson, Luciane Kagohara, Won Jin Ho, Ashani T. Weeraratna, Elizabeth M. Jaffee, Neeha Zaidi, Daniel J. Zabransky

**Author notes:** **Corresponding author information:** Daniel Zabransky, MD, PhD.

## Abstract

Pancreatic ductal adenocarcinoma (PDAC) predominantly affects older adults, yet how aging shapes antitumor immunity in PDAC remains unclear. GDF-15 emerged as a therapeutic target linked to age-associated suppression of antitumor immunity. Across mouse models, human datasets, and clinical samples, aging and GDF-15 were linked to impaired antitumor immunity. GDF-15 neutralization preferentially suppressed tumor growth in aged hosts, with efficacy dependent on host-derived GDF-15 and the presence of T-cells. Improved tumor control was accompanied by enrichment of antigen-receptor and cytokine-response programs without consistent increases in intratumoral CD8+ T-cell abundance, suggesting enhanced responsiveness beyond T-cell recruitment alone. Among patients receiving vaccine-based immunotherapy, higher baseline GDF-15 was associated with older age and shorter overall survival. Adding GDF-15 blockade to the combination of mutant KRAS vaccination and dual checkpoint inhibition further reduced tumor burden in aged mice. These findings support targeting age-associated immune constraints alongside antigen-specific stimulation to enhance PDAC immunotherapy.

**Statement of significance:** GDF-15 is an aging-associated cytokine that constrains antitumor immunity in the pancreatic tumor microenvironment. Its blockade strengthens T-cell-mediated tumor control and improves vaccine-based immunotherapy in aged hosts. Our findings highlight the value of age-appropriate models for identifying actionable immune constraints and support targeting age-associated signals to improve pancreatic cancer immunotherapy.

## Introduction

Pancreatic ductal adenocarcinoma (PDAC) predominantly affects older adults (1), but most preclinical studies use young animals and do not account for age-associated changes in the tumor microenvironment. Aging alters stromal secretion, extracellular matrix organization, and immune composition, with potential consequences for cancer progression and treatment response (2). Understanding these effects is particularly important in PDAC, where interactions among cancer cells, fibroblasts, and immune cells influence tumor growth and resistance to therapy (3).

We previously showed that aged pancreatic fibroblasts secrete factors that promote cancer-cell growth and invasion (4). Subsequent work by others linked host aging to increased fibrosis and reduced T-cell infiltration and demonstrated that introducing young fibroblasts into aged hosts increased immune infiltration and reduced metastasis (5). Together, these findings establish host aging as a contributor to PDAC progression and raise the question of which molecular signals underlie this phenotype and whether they can be targeted to improve T-cell-mediated tumor control in aged hosts.

Growth differentiation factor 15 (GDF-15) is a candidate mediator of age-associated immune constraints that may promote PDAC progression. Circulating GDF-15 increases with age (6), and our previous work identified it within the tumor-promoting secretome of aged pancreatic fibroblasts (4). GDF-15 also suppresses macrophage-mediated surveillance in PDAC and inhibits T-cell recruitment through effects on integrin-mediated adhesion (7,8). Consistent with these immune effects, GDF-15 neutralization combined with nivolumab has shown early clinical activity in patients with immune checkpoint inhibitor (ICI)-refractory disease in cancer types for which ICIs are established treatments (9,10). In these studies, therapeutic activity was accompanied by increased intratumoral CD8+ T-cell abundance. Whether GDF-15 neutralization can also improve T-cell-mediated tumor control without a corresponding increase in intratumoral T-cell abundance remains unclear, particularly in aged hosts.

This question is particularly relevant to immunotherapy development in PDAC. Immune checkpoint blockade has limited activity in unselected patients (11), motivating approaches that generate tumor-directed T-cell responses while addressing barriers to their activity. Therapeutic cancer vaccines can elicit new tumor-specific T-cell responses or expand pre-existing ones, with clinical studies of personalized neoantigen vaccines and vaccines targeting recurrent KRAS mutations demonstrating their potential (12–15). However, eliciting antigen-specific T-cells does not necessarily correlate with effective tumor control or translate into clinical benefit (16).

Vaccine-induced T-cells must encounter cancer cells and function within the tumor microenvironment (TME), where immunosuppressive signals may dampen their activity. Age-associated changes to the host and the TME may therefore influence the benefit of cancer vaccines, a consideration compounded by the underrepresentation and limited reporting of outcomes for older adults in clinical trials (17). Therefore, whether targeting GDF-15 can strengthen these responses in the aged PDAC microenvironment remains unresolved.

Here, we integrated complementary orthotopic PDAC models, human PDAC datasets, and samples from patients receiving vaccine-based immunotherapy to examine the relationship among aging, GDF-15, and antitumor immunity. Older age was associated with both reduced T-cell infiltration and a diminished contribution of T-cells to tumor control. GDF-15 neutralization improved T-cell-dependent tumor control in aged hosts. This improvement was accompanied by changes in T-cell spatial organization, signaling, and phenotype, while intratumoral T-cell abundance did not consistently increase. GDF-15 neutralization also provided additional tumor control when combined with mutant *KRAS* vaccination and dual checkpoint inhibition, extending its therapeutic potential to a regimen designed to stimulate antigen-specific immunity. Together, these findings show that targeting an age-associated host signal can improve T-cell-mediated control of PDAC and provide additional benefit during immunotherapy for PDAC.

## Materials and methods

### Animals

C57BL/6 mice were obtained from The Jackson Laboratory, Charles River Laboratories, the National Institute on Aging aged rodent colonies, or internal breeding colonies. *Gdf15*-knockout mice were obtained from Dr. Randy Seeley and were generated on a C57BL/6 background as previously described (18). Knockout mice were genotyped at weaning by real-time PCR using allele-specific probes (Transnetyx). Female NSG mice were obtained from Johns Hopkins Research Animal Resources. Young NSG mice were 8 weeks old and aged NSG mice were ≥12 months old. Young mice were 6-12 weeks old and aged mice were ≥12 months old at the time of the experiments, with the ages used in each experiment specified in the corresponding figure legends. Male and female mice were used in the study, with tumor-bearing mice being sex-matched to the sex of the cell line used in the particular study.

Animal studies were approved by the Johns Hopkins University Institutional Animal Care and Use Committee under protocols MO25M148 and MO22M98. Mice were housed in a vivarium maintained at 20 ± 2°C and 42% humidity on a 12-hour light-dark cycle, with free access to standard diet and water. Animals were housed at up to five mice per cage.

Treatment allocation used cage-level randomization, with whole cages assigned to treatment groups and mice within each cage receiving the same treatment. Investigators were aware of treatment allocation during treatment administration. Sample sizes were chosen on the basis of expected effect sizes from prior published studies and the results of preliminary experiments.

Animals were monitored by investigators daily for the first 2-3 days after surgical procedures and several times per week thereafter, in accordance with institutional guidelines. Humane endpoints included hunched posture or lethargy, as defined in the approved animal protocol. Euthanasia was performed in accordance with the approved animal protocol.

### Cell lines and culture

KPC and KPCY pancreatic cancer cell lines were obtained from Dr. Elizabeth Jaffee’s laboratory in 2022 and 2023, respectively. KPCY lines included 6422c1 (C1; RRID:CVCL_YM23), 2838c3 (C3; RRID:CVCL_YM18), and 6419c5 (C5; RRID:CVCL_YM21). The CD8+ Jurkat NFAT-GFP reporter cells (19) were obtained by Dr. Elizabeth Jaffee from Dr. Beatriz Careno from the University of Pennsylvania in 2023. The HLA-A*02:01 lymphoblastoid cell lines (LCLs) were obtained from Dr. Mark Yarchoan in 2025.

KPC cells were maintained in RPMI 1640 (Thermo Fisher Scientific, 11875093) supplemented with 10% heat-inactivated fetal bovine serum (Gemini, 100-106), 100 U/mL penicillin-streptomycin (Thermo Fisher Scientific, 15070063), 1x MEM nonessential amino acids (Thermo Fisher Scientific, 11140050), 2 mM L-glutamine (Thermo Fisher Scientific, 25030081), and 1 mM sodium pyruvate (Sigma-Aldrich, S8636). KPCY cells were maintained in high-glucose DMEM (Thermo Fisher Scientific, 11965092) supplemented with 10% fetal bovine serum, 1x L-glutamine and 1x penicillin-streptomycin. HCV-specific NFAT-GFP reporter Jurkat cells were maintained in RPMI supplemented with 10% fetal bovine serum and 1x penicillin-streptomycin. LCLs were maintained in RPMI supplemented with 20% fetal bovine serum, 1x L-glutamine and 1x penicillin-streptomycin. Cells were maintained at 37°C in 5% CO₂ and used within eight passages after thawing.

Cells were routinely tested for mycoplasma through the Johns Hopkins Genetic Resources Core Facility or IDEXX. Cell stocks were authenticated by short tandem repeat profiling through IDEXX or the American Type Culture Collection.

### Orthotopic tumors and *in vivo* treatments

Orthotopic pancreatic tumors were established as previously described (20). Briefly, mice were anesthetized with 1-3% inhaled isoflurane, and the pancreas was exposed through an abdominal incision. Depending on the experiment, 50,000-100,000 KPC or KPCY cells suspended in 50 µL of 95% growth-factor-reduced Matrigel (Corning, supplied by Sigma-Aldrich, CLS356231) and 5% phosphate-buffered saline were injected into the pancreas. The incision was closed with sutures, and analgesia consisted of sustained-release buprenorphine or carprofen, depending on the experiment, in accordance with the approved animal protocol. Sustained-release buprenorphine was administered at 1 mg/kg subcutaneously 1-2 hours before surgery. Alternatively, carprofen was administered at 5 mg/kg intraperitoneally in 100 µL on the day of surgery and once daily for 48 hours after surgery.

Treatment antibodies and their corresponding isotype controls were administered intraperitoneally. Anti-GDF-15 neutralization antibody (10 mg/kg) was provided by CatalYm, with mouse IgG1 clone HKSP84 (Leinco Technologies, I-117; 10 mg/kg) as control. Depletion used anti-CD4 clone GK1.5 (Bio X Cell, BE0003) and anti-CD8 clone 2.43 (Bio X Cell, BE0061), each at 250 µg/dose. Rat IgG clone LTF-2 (Bio X Cell, BE0090) was used at 500 µg total per dose for combined CD4/CD8-depletion controls. Dual immune checkpoint blockade used anti-PD-1 (clone RMP1-14; Leinco Technologies, P362) and anti-CTLA-4 (clone 9H10; Leinco Technologies, C1614), each at 100 µg per mouse per injection. Corresponding controls were rat IgG2a (clone 1-1; Leinco Technologies, I-1177) and polyclonal Syrian hamster IgG (Leinco Technologies, I-444), each at 100 µg per mouse per injection. Checkpoint blockade was administered twice weekly, alone or with anti-GDF-15 and/or mutant KRAS vaccination, as indicated in the figure legends. Treatment initiation and collection endpoints are specified in the corresponding figure legends. All groups in the six-arm combination experiment received CpG adjuvant. Reagent identifiers and RRIDs are provided in **Supplementary Table S1**.

For mouse experiments, carrier-free recombinant mouse GDF-15 (R&D Systems, 8944-GD-025) was reconstituted in 4 mM HCl and diluted in PBS to working concentrations. Mice received recombinant mouse GDF-15 at 0.1 mg/kg body weight intraperitoneally twice weekly. Vehicle controls received the same HCl/PBS preparation without recombinant protein.

Mice received an mKRAS vaccine containing six peptides representing KRAS G12A, G12C, G12D, G12R, G12V and G13D (Peptide 2.0), at 50 µg of each peptide per mouse per dose, with 10 µg CpG adjuvant (InvivoGen, vac-1826-1), administered by subcutaneous injection at the base of the tail. Peptide sequences are provided in **Supplementary Methods**.

### Tissue preparation and flow cytometry

For histologic analysis, tissues were fixed in 10% neutral-buffered formalin for 24-48 hours before paraffin embedding.

Tumors used for flow cytometry were dissociated using the mouse Tumor Dissociation Kit (Miltenyi Biotec, 130-096-730), according to the manufacturer’s protocol. Tumors used for the mouse CyTOF experiment were processed using a collagenase II/dispase-based procedure with subsequent tumor/non-tumor fractionation as detailed in the **Supplementary Methods**.

Spleens were mechanically dissociated by passage through a 70-µm cell strainer, and red blood cells were removed using ACK lysis buffer.

Peripheral blood was collected by tail bleeding into EDTA-containing tubes, and red blood cells were removed by ACK lysis. Additional details are provided in the **Supplementary Methods**.

For flow cytometry, samples were stained with Zombie NIR Fixable Viability Kit (BioLegend, 423106), and Fc receptors were blocked using purified rat anti-mouse CD16/CD32 (Mouse BD Fc Block; BD Biosciences, 553142). Zombie NIR (1:1,500) and Fc block (1:50) were applied together for 15 minutes at room temperature in the dark. Antibody staining was performed for 1 hour on ice. Antibodies used in these studies are listed in **Supplementary Table S1**. Intracellular staining used the eBioscience Foxp3 fixation/permeabilization kit (Thermo Fisher Scientific, 00-5523-00). Flow cytometry was performed on a Cytek Aurora (Cytek Biosciences) or a CytoFLEX platform (Beckman Coulter).

Data were analyzed using FlowJo version 10.10.0 (RRID:SCR_008520). Singlets were selected, and live cells were identified using Zombie NIR staining. Fluorescence-minus-one (FMO) controls guided gate placement for viability and markers of interest.

### Immunohistochemistry

Paraffin-embedded tissue sections were cut at the Johns Hopkins Oncology Tissue and Imaging Services core facility. Sections were deparaffinized in xylene, rehydrated through graded ethanol solutions, rinsed in water and washed in PBS. Antigen retrieval was performed by steaming in antigen unmasking solution (Vector Laboratories, H-3300-250) for 20 minutes. Sections were treated with peroxide blocking buffer (Abcam, ab64218) for 20 minutes and protein block (Abcam, ab64226) for 5 minutes. Primary antibodies (**Supplementary Table S1**) were prepared in antibody diluent (Dako/Agilent Technologies, S080983-2) and incubated with sections overnight at 4°C in a humidified chamber.

After washing with PBS, sections were incubated with biotinylated anti-rabbit secondary antibody (Abcam, ab64256) for 1 hour at room temperature, followed by streptavidin-HRP (Abcam, ab64269) for 20 minutes at room temperature. Staining was developed using DAB (Cell Signaling Technology, 8059). Sections were then washed in water, counterstained with Mayer’s hematoxylin (Abcam, ab220365), rinsed and mounted in VectaMount (Vector Laboratories, H-1900-10).

Slides were imaged using a Hamamatsu NanoZoomer XR digital slide scanner. IHC staining was quantified in QuPath version 0.7.0 (RRID:SCR_018257) (21) using positive cell detection and user-defined threshold presets.

### T-cell activation assays

#### IFN gamma ELISpot

Splenocytes collected after vaccination were plated at 500,000-750,000 cells per well, depending on the experiment, for measurement of IFN-γ secretion by ELISpot. Cells were cultured in RPMI supplemented with 10% fetal bovine serum, 1x L-glutamine, 1x penicillin-streptomycin and β-mercaptoethanol (MilliporeSigma, M6250-10ML). Stimulation with peptides was performed overnight, individually in separate wells at a final concentration of 2.5 µg/mL in 200 µL per well. OVA peptide served as a stimulation control. Peptide sequences and coating and detection procedures are provided in **Supplementary Methods**.

IFN-γ secretion was detected using anti-mouse IFN-γ capture and biotinylated detection antibodies with ABC-HRP and AEC development.

### HCV specific Jurkat reporter assay

HCV-specific NFAT-GFP reporter Jurkat cells were pretreated for 48 hours with recombinant human GDF-15 (R&D Systems, 9279-GD-050) at 0, 5, 50 or 100 ng/mL before co-culture with LCLs. LCL stimulation conditions comprised no peptide (unstimulated control), an irrelevant SARS coronavirus peptide (CTFEYVSQPFLMDLE; synthesized by AAPPtec), or the cognate HCV peptide (CINGVCWTV; JPT, SP-MHCI-0066-3). LCLs were pulsed for 24 hours with peptides at a final concentration of 1 µg/mL, washed, and cocultured with Jurkat cells at a 1:1 ratio.

After 24 hours of coculture, Jurkat reporter cells were identified by mCherry expression with reporter activation indicated by GFP positivity and quantified as the percentage of GFP-positive cells within the mCherry-positive Jurkat population. The GFP-positive gate was set using the unstimulated control. Activation in each well was normalized to the mean GFP-positive percentage of the three 0 ng/mL GDF-15 control wells, which received HCl vehicle-only pretreatment and the same HCV stimulation.

### Human participants and clinical samples

This correlative investigation utilized samples collected from patients enrolled in a trial evaluating GVAX-based immunotherapy (NCT02451982) (22). This study was approved by the Johns Hopkins Institutional Review Board (IRB) and Institutional Biosafety Committee (IBC), as well as the FDA Center for Biologics Evaluation and Research and the National Institutes of Health Recombinant DNA Advisory Committee. The trial was conducted according to the Good Clinical Practice guidelines of the International Conference on Harmonization and Declaration of Helsinki. Informed, written consent was obtained from all patients for clinical trial participation and associated sample collection.

Serum and peripheral-blood samples were obtained from patients with resectable pancreatic ductal adenocarcinoma enrolled in the GVAX-based immunotherapy trial (NCT02451982). Correlative GDF-15 analyses included the arms A-C. All three arms received the GM-CSF-secreting pancreatic cancer cell vaccine GVAX with low-dose cyclophosphamide; arm B additionally received nivolumab, and arm C received nivolumab and the CD137 agonist urelumab. Samples were collected before treatment (D0) and approximately 2 weeks later (D14), before resection. The parent trial received Johns Hopkins Institutional Review Board approval, and participants provided written informed consent.

The paired-serum cohort comprised 42 patients. Survival analyses included 38 patients with paired serum measurements, recorded surgery, and survival data measured from first dose of study drug. Paired CyTOF analyses used a separately defined cohort of 41 patients. Serum and PBMC collection, processing, and storage procedures are described in the **Supplementary Methods**.

### GDF-15 quantification by ELISA

Mouse serum GDF-15 was measured using the Quantikine Mouse & Rat GDF-15 ELISA (R&D Systems, MGD150); human serum GDF-15 was measured using the human GDF-15 Quantikine ELISA (R&D Systems, DGD150). Optical density was measured using a SpectraMax M3 microplate reader (Molecular Devices) at the manufacturer-recommended measurement and reference wavelengths, with wavelength correction according to the manufacturer’s instructions.

For mouse serum, blood was collected from the tail vein and allowed to clot. Samples were centrifuged at 2,000 x g for 20 minutes, and serum was collected. Equal volumes of serum were assayed for each sample.

### Clinical survival analysis

Overall survival was measured from first dose of study drug to death from any cause; surviving patients were censored at their recorded last follow-up. Median follow-up was estimated using the reverse Kaplan-Meier method. Exploratory baseline GDF-15 groups were defined using the median of the 38-patient survival cohort, with values above the median classified as high (n = 19) and values at or below the median classified as low (n = 19). Cox proportional-hazards models were fitted using the survival package version 3.8-6 (RRID:SCR_021137; Therneau, A Package for Survival Analysis in R, https://CRAN.R-project.org/package=survival) in R. Sensitivity analyses restricted to trial arms A-B retained the baseline GDF-15 high/low classification defined in the full survival cohort; Cox models were unadjusted or adjusted for trial arm, or age and trial arm. To examine whether changes during treatment were associated with overall survival, we modeled log2(D14/D0 GDF-15) as a continuous predictor, adjusting for log2 baseline GDF-15. The corresponding hazard ratio represents the mortality hazard per doubling of the D14/D0 ratio. The proportional-hazards assumption was assessed using Schoenfeld-residual tests and plots.

### Mouse CD8+ T-cell RNA sequencing

Tumor-derived CD8+ T-cell-enriched fractions were isolated by negative selection using the EasySep Mouse CD8+ T-cell Isolation Kit (STEMCELL Technologies, 19853). RNA was extracted using a QIAGEN RNeasy kit (74104). RNA was submitted to Novogene for globin depletion, library preparation and sequencing. Reads were aligned to mm39 using HISAT2 and quantified using featureCounts. The complete gene-count matrix for the ten libraries was analyzed using DESeq2. Read-processing filters, normalization, ranking, gene-set handling, software versions and PCA procedures are provided in the **Supplementary Methods**.

### Imaging mass cytometry

A tissue microarray (TMA) was constructed with the Johns Hopkins Oncology Tissue Services core facility using cores from mouse PDAC tumor samples. TMA sections were cut at 4 µm, and individual tumor cores served as regions of interest for imaging mass cytometry (IMC). Staining, acquisition, and image processing were performed by the Johns Hopkins Mass Cytometry Core Facility. Images were acquired using a Hyperion Imaging System (Standard BioTools) at a pixel size of 1 x 1 µm. Antibodies are listed in **Supplementary Table S1**, and staining, segmentation, and clustering procedures are described in the **Supplementary Methods**.

CD8+ T-cells comprised the Tc_I, Tc_II and Tc_III annotations. Young-versus-aged IMC abundance, composition, and spatial comparisons used mouse-level linear models with age group and experiment as fixed effects. Models were fitted to the original mouse-level measurements. For relative plots, values were normalized to the corresponding experiment’s young-group mean. Abundance comparisons used mouse-level summaries; pooled-cell spatial comparisons are described in the **Supplementary Methods**. Combination-treatment marker comparisons used mouse-level summaries. Detailed cohort sizes, ROI aggregation, normalization, phenotype definitions and multivariate analyses are provided in the **Supplementary Methods**.

### Mouse and human mass cytometry

Mouse tumor cytometry by time of flight (CyTOF) analyzed the non-tumor-enriched fraction obtained after collagenase II/dispase digestion. Cryopreserved human PBMCs from the GVAX-based immunotherapy trial were thawed before staining. Samples were stained with species-specific metal-conjugated antibody panels and acquired on a Helios mass cytometer (Standard BioTools). Antibody details are provided in **Supplementary Table S1**, and sample preparation, staining, acquisition, and preprocessing are described in the **Supplementary Methods**.

Human PBMC antibody intensities were transformed as asinh(x/5), clustered using FlowSOM and hierarchical consensus metaclustering, and consolidated into 22 phenotypes. All antibody channels contributed to clustering, including markers subsequently analyzed as endpoints. Paired analyses were restricted to trial arms A-C. Dataset-specific clustering and downstream analyses are described in the **Supplementary Methods**.

### Public human datasets

Published pancreatic cancer and normal-tissue datasets were analyzed at the patient or donor level (23–25). Recovered T-cell composition analyses combined 24 Peng and 11 Steele treatment-naïve PDAC samples using Sivakumar et al. common-reannotation counts; age associations used cohort-adjusted partial rank correlations, with BH correction across three cell-fraction tests. Fractions describe recovered classified cells rather than absolute tissue density. Peng expression analyses used deposited annotations and counts from 24 donors, with age-adjusted GDF15 association models and T-cell pseudobulk program analyses. Detailed cell definitions, expression processing and exploratory program selection are provided in the **Supplementary Methods**.

CPTAC analyses included 82 patients with PDAC and paired tumor RNA and protein measurements. RNA-protein association was evaluated using two-sided Spearman correlation. TCGA analyses used 150 PDAC cases selected by published specimen-level curation independently of GDF15 expression or immune outcomes. Gene-wise associations used limma-voom, and preranked enrichment used fgsea. TCGA-CDR survival was measured from diagnosis, with Kaplan-Meier/log-rank and continuous Cox analyses; clinical-trial survival was measured from first dose of study drug as described above. Cohort exclusions, expression transformations, covariate specifications and sensitivity analyses are provided in the **Supplementary Methods**.

HPA pancreatic-cancer blood-protein analyses used published summary statistics. Additional details are provided in the **Supplementary Methods**.

### Quantification and statistical analysis

Statistical tests, sample sizes, and multiple-comparison procedures for individual experiments are specified in the figure legends. Statistical analyses were performed using GraphPad Prism 11 (GraphPad Software; RRID:SCR_002798) or R (RRID:SCR_001905). Analysis-specific R packages and versions are detailed in the **Supplementary Methods**.

## Results

### Host aging is associated with reduced T-cell infiltration and diminished T-cell-mediated tumor control in PDAC

To determine how host aging influences antitumor immunity in PDAC, we examined multiple orthotopic mouse models. We first implanted KPC cells into the pancreata of young (6–10-week-old) and aged (≥12-month-old) syngeneic C57BL/6 mice. At day 21, KPC tumors were larger in aged hosts, consistent with our previous findings (4). While there was no significant difference in CD45+ cell density (**Supplementary Figure S1A**), tumors from aged hosts contained lower densities of CD8+ and CD4+ T-cells (**Figure 1A-D**). Tumors formed by the KPCY-derived clone 6419c5 (C5), previously characterized by low T-cell infiltration (26), likewise showed increased tumor weight and a lower CD8+ T-cell fraction among CD45+ leukocytes in aged hosts, without a significant difference in overall CD45+ leukocyte representation (**Supplementary Figure S1B-E**).

**Figure 1.**
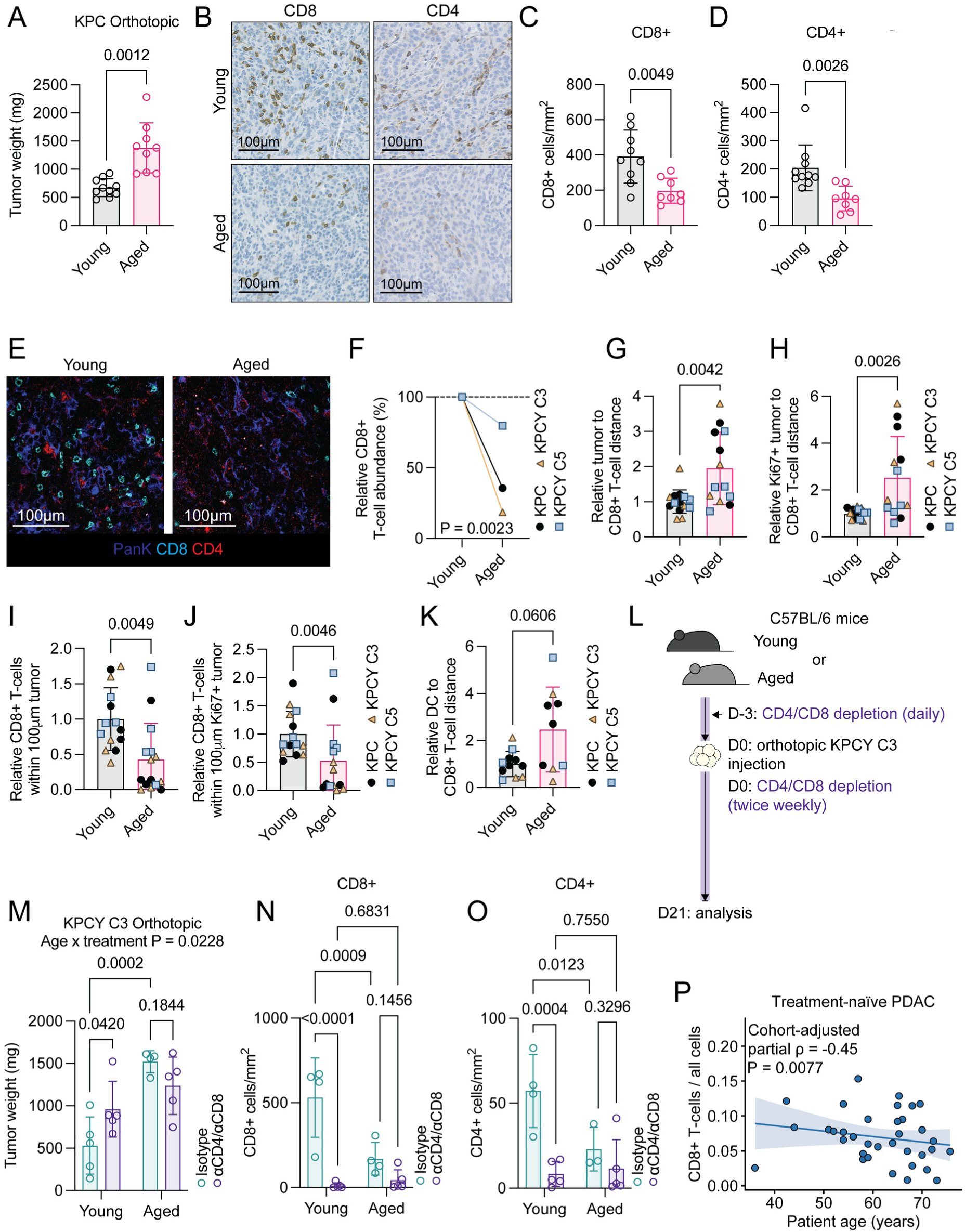
Age-associated differences in orthotopic pancreatic tumor growth and immune cell infiltration. **(A)** Tumor weights 21 days after orthotopic injection of KPC cells in young (8-week-old) and aged (17-19-month-old) female C57BL/6 mice (n = 10 young and 9 aged). **(B)** Representative immunohistochemical staining for CD8 and CD4 in tumors from the experiment shown in **A**. Original magnification, x 20; scale bars, 100 µm. **(C)** CD8+ and **(D)** CD4+ cell densities in areas of viable tumor (C: n = 9 young and 8 aged; D: n = 10 young and 8 aged). **(E)** Representative imaging mass cytometry (IMC) images of orthotopic KPC tumors from young and aged female C57BL/6 mice. PanK, blue; CD8, cyan; CD4, red. Scale bars, 100 µm. **(F)** Relative CD8+ T-cell abundance across three independent experiments using KPC, KPCY C3, and KPCY C5 tumors. CD8+ T-cells comprise the Tc_I, Tc_II, and Tc_III clusters. Points represent age-group means normalized to the corresponding young-group mean within each experiment; lines connect experimental groups. Sample sizes were 5 young and 5 aged KPC mice, 5 young and 5 aged KPCY C3 mice, and 4 young and 5 aged KPCY C5 mice. The P value was obtained from the age coefficient in a mouse-level linear model of CD8+ cell proportions before normalization, adjusted for experiment. **(G)** Relative distance from tumor cells to the nearest CD8+ T-cell. Each mouse’s median distance was divided by the mean of the young mouse medians from the same experiment. n = 14 young and 13 aged mice; distances were undefined for two aged mice without detected CD8+ target cells. **(H)** Relative distance from Ki67+ tumor cells to the nearest CD8+ T-cell, calculated as the median distance per mouse and normalized to the mean of young-mouse medians within each experiment (14 young and 13 aged mice). Two aged mice lacked CD8+ target cells and therefore had undefined distances. **(I)** Relative mean number of CD8+ T-cells within 100 µm of tumor cells, normalized to the corresponding experiment’s young mouse group mean. n = 14 young and 15 aged mice. **(J)** Relative number of CD8+ T-cells within 100 µm of Ki67+ tumor cells, calculated as the mean neighbor count per mouse and normalized to the young-group mean within each experiment (14 young and 14 aged mice). One aged mouse had no Ki67+ tumor cells and therefore had an undefined measurement; valid zero neighbor counts were retained. **(K)** Relative distance from DCs to the nearest CD8+ T-cell. Median distances were calculated within each region, averaged within each mouse, and normalized to the young-group mean within the corresponding experiment. Distances were evaluable in 11 young and 9 aged mice; samples lacking DC source cells or CD8+ target cells had undefined distances and were omitted from this analysis. **(L)** Experimental timeline for CD4/CD8 depletion in young (10-week-old) and aged (12-14-month-old) female C57BL/6 mice. CD4/CD8-depleting antibodies were administered daily on days -3, -2, and -1, then twice weekly starting on day 0. KPCY C3 cells were injected orthotopically on day 0, and tumors were analyzed on day 21. **(M)** Tumor weights in isotype control and CD4/CD8-depleted groups (young: n = 5 per group; aged: n = 4 isotype control and 5 CD4/CD8-depleted). **(N)** CD8+ and **(O)** CD4+ cell densities quantified by immunohistochemistry in areas of viable tumor from the experiment shown in **L**. For N, n = 4 isotype control and 5 depleted mice in each age group; for O, n = 4 young isotype control, 5 young depleted, 3 aged isotype control, and 5 aged CD4/CD8-depleted mice. **(P)** Association between patient age and the fraction of CD8+ T-cells among all classified cells in treatment-naïve PDAC from the Peng (n = 24) and Steele (n = 11) cohorts, using published reannotated cell counts. Each point represents one patient. The line and shading indicate the unadjusted pooled linear fit and pointwise 95% confidence interval. The reported statistic is the cohort-adjusted partial rank correlation, with an approximate two-sided t-test P value. (A, C-D, G-K, M-O) Each dot represents one mouse (biological replicate); n denotes the number of mice. Bars show mean ± SD. Statistical comparisons used two-sided unpaired Welch’s t tests (A, C-D), mouse-level linear models with age group and experiment as fixed effects (G-K), or ordinary two-way ANOVA with age and treatment as factors followed by Fisher’s LSD comparisons (M-O). The models in G-K were fitted to distances or mean neighbor counts before normalization, and the reported P values are two-sided tests of the age coefficient. Fisher’s LSD comparisons were made between the indicated groups in M-O. The age x treatment interaction P value is shown in M; bracketed P values indicate pairwise comparisons.

To assess systemic age-associated immune differences independently of tumor-associated effects, we examined peripheral blood from a cohort of tumor-free mice. Aged mice had a lower circulating CD3+ T-cell fraction; within T-cells, the CD8+ fraction did not differ significantly, whereas the CD4+ fraction was reduced (**Supplementary Figure S1F-H**). Relative to CD45+ leukocytes, CD8+ T-cell frequency was 35% lower in aged than young mice in blood and 77% lower in C5 tumors. An exploratory comparison of the two cohorts, normalized to each cohort’s young-group mean, supported a greater proportional reduction in tumors than in blood (age-by-source interaction P = 0.0171; **Supplementary Figure S1I**).

Immune composition and spatial relationships were examined by imaging mass cytometry (IMC) across independent experiments with KPC, C5, and the KPCY-derived clone 2838c3 (C3), previously characterized by high T-cell infiltration (26). Cell populations were defined by marker expression (**Supplementary Figure S2A**). Aged tumors had lower CD8+ T-cell abundance after adjustment for experiment (P = 0.0023, **Figure 1E-F** and **Supplementary Figure S2B**). CD4+ T-cell abundance was also lower in aged tumors (P = 0.0195), whereas dendritic cell (DC) abundance did not differ significantly (P = 0.2051, **Supplementary Figure S2C-D**). Foxp3+ Tregs accounted for a numerically smaller fraction of annotated CD4+ T-cells in aged than in young tumors (11.6% versus 19.4% before normalization, experiment-adjusted P = 0.0824, **Supplementary Figure S2E**). Four tumor-associated macrophage (TAM) populations were examined: TAM_I (CD68+MHC-II+), TAM_II (CD11b+F4/80+), TAM_III (CD68+F4/80+Arg1+), and TAM_IV (CD68+CD206+). The Arg1- and CD206-expressing TAM_III/IV populations exhibited marker profiles associated with immunosuppressive phenotypes (27). The combined TAM_I/II fraction among all annotated cells was numerically lower in aged tumors (P = 0.1050). Neither its share of total TAMs nor TAM_III/IV representation differed significantly by age (**Supplementary Figure S2F-I**).

Spatial analysis assessed whether reduced CD8+ T-cell abundance in aged tumors was accompanied by altered spatial relationships. Cancer cells in aged hosts were farther from their nearest CD8+ T-cell (P = 0.0042), a pattern also observed for proliferating Ki67+ cancer cells (P = 0.0026, **Figure 1G-H**). Fewer CD8+ T-cells were found within 100 µm of both cancer cells overall (P = 0.0049) and Ki67+ cancer cells (P = 0.0046, **Figure 1I-J**). The distance from dendritic cells to the nearest CD8+ T-cell tended to be greater in aged tumors (P = 0.0606, **Figure 1K**). Greater spatial separation from cancer cells may partly reflect lower overall CD8+ T-cell abundance. These findings prompted an assessment of whether T-cells retained their functional contribution to tumor control in the aged microenvironment.

To examine whether the age-associated difference in tumor growth depended on host immune context, we compared orthotopic KPC tumors in young and aged C57BL/6 and immunodeficient NSG mice. Tumors were larger in NSG than C57BL/6 hosts among young mice, whereas this relationship was reversed among aged mice (age-by-genotype interaction P = 0.0007; **Supplementary Figure S2J**). This pattern suggested that the contribution of host immunity to tumor control differed with age. Because NSG mice have broad immune deficiencies and differ in genetic background from C57BL/6 mice, we next used selective depletion to test the contribution of T-cells within the same host background.

We performed combined CD4/CD8 depletion in young and aged mice bearing KPCY C3 tumors, a relatively T-cell-rich model (**Figure 1L**). T-cell depletion increased tumor weight in young mice but did not significantly alter tumor weight in aged mice, with a significant age-by-treatment interaction (P = 0.0228; **Figure 1M**). In isotype-treated controls, aged tumors contained fewer CD8+ and CD4+ cells, extending the age-associated infiltration deficit to this model, with depletion reducing both populations as expected (**Figure 1N-O**). Together, these findings indicate that host aging is associated with both reduced T-cell infiltration and a diminished contribution of T-cells to tumor control.

We then asked whether the infiltration deficit observed in mice extended to human PDAC. We analyzed treatment-naïve specimens from the Peng (n = 24) (23) and Steele (n = 11) (24) datasets using the harmonized cell-type annotations published by Sivakumar et al. (25). The cohorts predominantly represented middle-aged and older adults, with median ages of 59 and 68 years, respectively (**Supplementary Figure S3A**). Increasing patient age was associated with a lower CD8+ T-cell fraction among all classified cells after adjustment for cohort (partial ρ = −0.45, P = 0.0077, FDR = 0.0232; **Figure 1P**). Overall cell recovery was not significantly associated with age (**Supplementary Figure S3B**). Older age was also associated with a lower total T-cell fraction at nominal significance (P = 0.048), although this association did not remain significant after BH correction (FDR = 0.071); the CD8+ fraction within T-cells did not differ significantly with age (**Supplementary Figure S3C-D**). The inverse association between age and CD8+ T-cell representation was directionally consistent across cohorts, although more pronounced in the Steele dataset (**Supplementary Figure S3E-F**). Together, these findings associate aging with reduced T-cell infiltration in mouse and human PDAC and demonstrate that T-cells contribute less to tumor control in aged hosts. These observations prompted us to investigate factors that could contribute to both reduced T-cell representation and impaired immune control in the aged tumor microenvironment.

### GDF-15 is associated with aging, reduced T-cell infiltration, and altered T-cell programs in PDAC

Reduced T-cell infiltration and a diminished contribution of T-cells to tumor control in aged hosts prompted an investigation of factors that could contribute to these changes in PDAC. We examined Human Protein Atlas data comparing circulating protein abundance in patients with pancreatic cancer, healthy individuals, and patients with other cancers (28). GDF-15 was elevated in pancreatic cancer in both comparisons (**Figure 2A-B**). Together with our previous identification of GDF-15 in the tumor-promoting secretome of aged pancreatic fibroblasts (4), these findings prompted us to examine its relationship with the tumor immune microenvironment.

**Figure 2.**
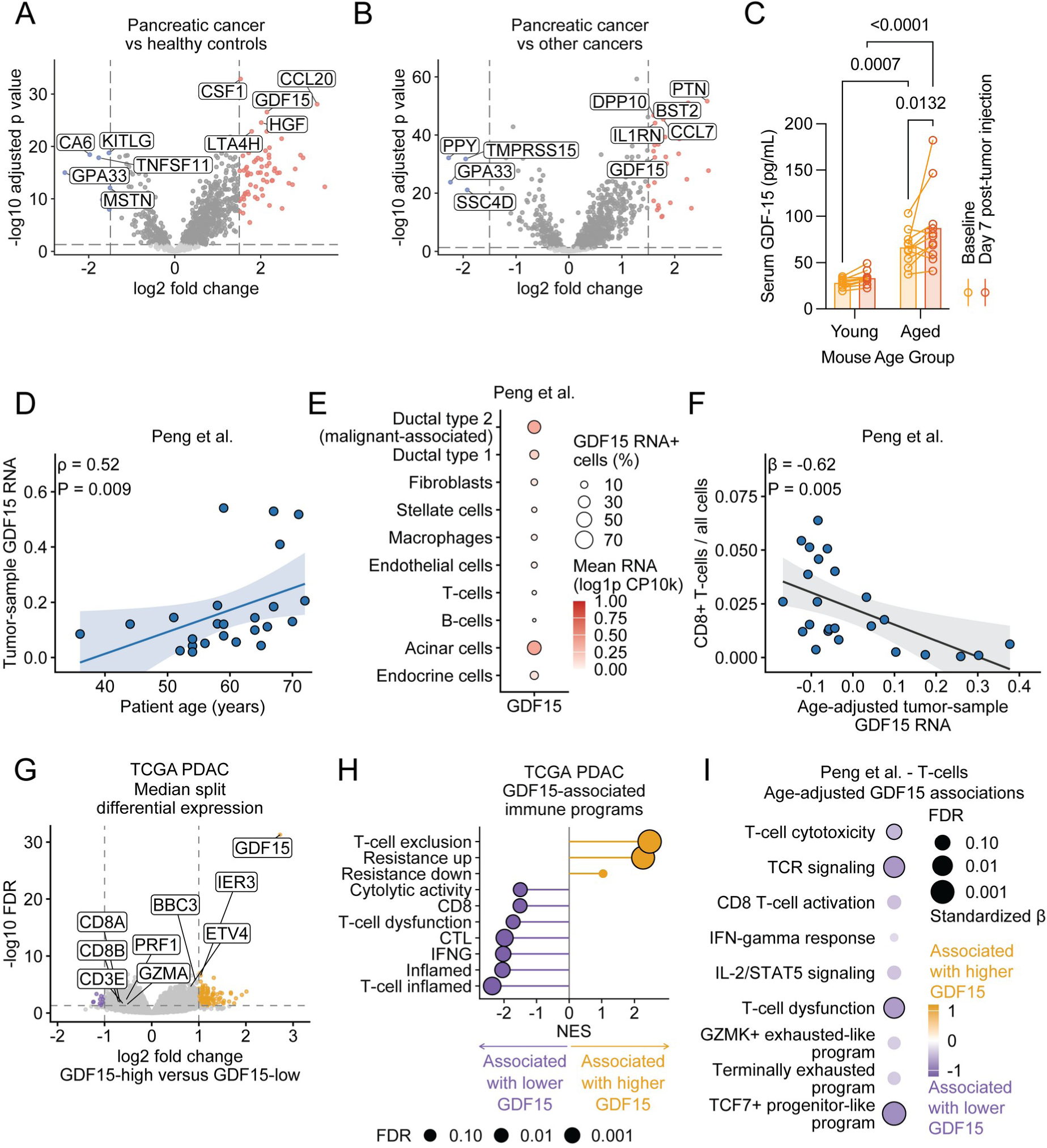
Aging and GDF-15 expression are associated with reduced T-cell abundance and altered T-cell programs in pancreatic cancer (A-B) Differential blood protein abundance in **(A)** pancreatic cancer versus healthy controls or **(B)** other cancers, using Human Protein Atlas summary statistics. Plots show log₂ fold change versus -log_10_ adjusted P value for 1,162 proteins. Positive fold changes indicate higher abundance in pancreatic cancer. Data represent 74 pancreatic cancer participants, 834 healthy controls, and 1,730 participants with other cancers. **(C)** Serum GDF-15 concentrations before and 7 days after orthotopic injection of KPC parental cells in young (6-week-old; n = 10) and aged (15-19-month-old; n = 11) female C57BL/6 mice. Equal volumes of serum were assayed by ELISA, and concentrations were determined using four-parameter logistic standard-curve interpolation. Each point represents one mouse; lines connect paired samples. Two-way repeated-measures ANOVA with age as the between-mouse factor and time as the within-mouse factor, followed by Fisher’s LSD comparisons. **(D)** Association between patient age and mean tumor-sample *GDF15* expression in the Peng single-cell RNA-sequencing dataset (n = 24 patients). Expression was averaged across all deposited tumor-sample cells per patient after normalization to 10,000 counts per cell and log1p transformation. Each point represents one patient. Two-sided Spearman correlation; line and shading indicate an unadjusted linear fit and its 95% confidence interval. (E) *GDF15* RNA expression across deposited cell-type annotations in the Peng dataset (41,986 tumor-sample cells from 24 patients). Dot area indicates the percentage of cells with at least one detected gene UMI; color indicates mean log1p-transformed expression after normalization to 10,000 counts per cell, including zeros. Cells are pooled across patients within each cell type. “Malignant-associated” describes the deposited ductal type 2 group. **(F)** Association between tumor-sample *GDF15* expression and the fraction of CD8+ T-cells among all deposited tumor-sample cells in the Peng dataset (n = 24 patients), assessed by linear regression adjusted for age. CD8+ T-cells were defined as annotated T-cells with at least one detected CD8A or CD8B UMI. Each point represents one patient; the x-axis shows *GDF15* expression residuals after regression on age. The reported β is the standardized *GDF15* coefficient from the joint model, with a two-sided coefficient t-test P value. The line and shading indicate the fitted association at mean age and its pointwise 95% confidence interval. **(G)** Differential gene expression between *GDF15*-high and *GDF15*-low tumors (n = 75 per group). Positive log_2_ fold changes indicate higher expression in *GDF15*-high tumors. Differential expression was assessed using limma-voom with two-sided empirical-Bayes moderated t tests and Benjamini-Hochberg correction across 21,017 tested features. Orange and purple indicate higher and lower expression, respectively, meeting FDR < 0.05 and |log₂ fold change| ≥ 1; grey indicates features not meeting both criteria. Dashed lines mark these thresholds; selected genes are labeled. **(H)** Enrichment of ten published immune-related transcriptional programs among genes associated with bulk-tumor *GDF15* expression in TCGA PDAC (n = 148 patients). Genes were ranked by limma-voom moderated t statistics from models adjusted for age, sex, and pathologic stage. Points indicate normalized enrichment scores (NES); yellow and purple indicate positive and inverse associations with GDF15, respectively. Point size increases with -log_10_(FDR), with size-legend values shown as FDR. Black outlines indicate FDR < 0.10. FDR was calculated using Benjamini-Hochberg correction across ten programs. Gene-set definitions, membership, and references are provided in Supplementary Table S2. **(I)** Age-adjusted associations between tumor-sample *GDF15* expression and nine selected T-cell functional and state-associated transcriptional programs in the Peng dataset (n = 22 patients with at least ten annotated T-cells). Program scores were calculated from patient-level T-cell pseudobulk expression. Color indicates the standardized *GDF15* regression coefficient; point size indicates -log₁₀(FDR), capped at 3, and black outlines indicate FDR < 0.10. Two-sided coefficient t-test P values were adjusted using the Benjamini-Hochberg procedure across the nine displayed programs. Gene-set definitions and membership are provided in Supplementary Table S2.

We first examined whether the aged hosts used in our experimental models exhibited elevated circulating GDF-15. Serum concentrations were higher in aged than young mice before orthotopic KPC injection and remained elevated at day 7. GDF-15 increased further after injection in aged mice, whereas no significant change was detected in young mice (**Figure 2C**). Thus, elevated circulating GDF-15 preceded tumor injection and persisted during early tumor growth, supporting the relevance of these models for investigating its contribution to age-associated differences in antitumor immunity.

We next sought to examine *GDF15* expression and its connections to tumor immune features in human PDAC. Before examining single-cell transcriptomic datasets for associations among aging, *GDF15*, and T-cell transcriptional programs, we assessed concordance between tumor *GDF15* RNA and GDF-15 protein abundance. Across 82 PDAC specimens from the Clinical Proteomic Tumor Analysis Consortium (CPTAC) (29) with matched measurements, *GDF15* RNA and GDF-15 protein abundance were positively correlated (**Supplementary Figure S3G**). We used the Peng single-cell dataset to determine whether patient age was associated with tumor-sample *GDF15* expression and identify the cell populations expressing it. This dataset linked cell-level expression to patient identities, age, and cell-type annotations, enabling patient-level analyses and subsequent examination of transcriptional programs within the T-cell compartment. Among 24 treatment-naïve patients with stages IB-III PDAC (**Supplementary Figure S3H**), mean *GDF15* expression across all recovered cells within each tumor specimen was positively associated with age (Spearman ρ = 0.52, P = 0.009; **Figure 2D**). Older age was also associated with a greater proportion of cells with detectable *GDF15* transcripts (ρ = 0.60, P = 0.002; **Supplementary Figure S3I**). *GDF15* expression was highest in acinar and malignancy-associated ductal cells, with additional expression in fibroblasts and stellate cells (**Figure 2E**). Together, these findings link older patient age to greater *GDF15* expression in the PDAC microenvironment and identify multiple cell populations contributing to local pancreatic expression.

We then asked whether higher tumor-sample GDF15 expression was associated with the reduced T-cell representation observed with aging. After adjustment for patient age, higher *GDF15* expression was associated with lower CD8+ and total T-cell fractions among recovered cells (standardized β = −0.62, P = 0.005, **Figure 2F**; β = −0.50, P = 0.030, **Supplementary Figure S3J**, respectively). In contrast, the CD8+ fraction within T-cells was not significantly associated with GDF15 expression (**Supplementary Figure S3K**). This pattern associates *GDF15* with reduced overall T-cell representation rather than a selective reduction in the CD8+ fraction within the T-cell compartment.

To determine whether these associations extended to broader immune programs, we analyzed bulk-tumor RNA sequencing from a curated PDAC cohort from The Cancer Genome Atlas (TCGA) (30), comprising 150 patients, including 148 with complete covariates (**Supplementary Figure S4A**). Compared with GDF15-low tumors, GDF15-high tumors showed lower expression of T-cell-associated genes, including *CD3E*, *CD8A*, and *CD8B*, and cytotoxic effector genes, including *PRF1* and *GZMA* (**Figure 2G; Supplementary Figure S4B**). This pattern suggested lower abundance of T-cell-associated transcripts in tumors with higher GDF15 expression. Using continuous *GDF15* expression and adjusting for age, sex, and stage, we then evaluated enrichment of published immune-related gene sets and marker programs. Genes positively associated with *GDF15* were enriched for T-cell exclusion and resistance-up programs, whereas cytolytic, CD8, CTL, IFN-γ, inflammatory, and T-cell dysfunction-associated programs showed negative enrichment (**Figure 2H**). Comparisons across model specifications supported these relationships (**Supplementary Figure S4C**). We also examined whether these immune associations were accompanied by differences in overall survival in the TCGA PDAC cohort, which was not assembled to evaluate responses to immunotherapy. Tumor *GDF15* expression was not significantly associated with overall survival in either median-split comparisons or continuous-expression models (**Supplementary Figure S4D-E**).

Because lower expression of T-cell-associated genes in bulk tumors could reflect fewer T-cells, we next asked whether higher tumor-sample GDF15 expression was also associated with differences in transcriptional programs within the recovered T-cell compartment. Using the Peng dataset, we evaluated functional and state-associated programs in patient-level T-cell pseudobulk profiles from 22 patients with at least ten annotated T-cells (**Supplementary Table S2**). After adjustment for age, higher tumor-sample GDF15 expression was associated with lower TCR signaling and T-cell dysfunction-associated scores (both FDR < 0.01), with inverse associations also observed for cytotoxicity and the TCF7+ progenitor-like program (**Figure 2I**). These findings extend the *GDF15*-associated differences beyond overall T-cell representation to transcriptional programs within the T-cell compartment, potentially reflecting differences in T-cell state or subset composition.

To explore potential routes of GDF-15-mediated immune regulation, we examined expression of receptors previously implicated in its biological effects. CD48, reported to mediate GDF-15-induced regulatory T-cell differentiation in hepatocellular carcinoma (31), was expressed in T-cells, B cells, and macrophages in the Peng dataset (**Supplementary Figure S5A**). GFRAL, which mediates GDF-15’s central effects on appetite and body weight (32), was unavailable in the deposited Peng expression matrix and detected at low levels in only 26 of 150 TCGA tumors (**Supplementary Figure S5B**). These exploratory analyses did not establish which receptors or downstream pathways mediate GDF-15’s immune effects in PDAC. Nevertheless, these results identified GDF-15 as an age-associated candidate linked to reduced T-cell representation and altered T-cell programs. We therefore tested whether manipulating GDF-15 could alter antitumor immunity in aged hosts, targeting the ligand without presuming that a single receptor or signaling pathway accounted for its effects.

### GDF-15 neutralization selectively improves T-cell-dependent tumor control in aged hosts

We next tested whether manipulating GDF-15 could reproduce or reverse the T-cell-modulating features of the aged tumor microenvironment. In young mice bearing orthotopic KPC tumors, recombinant GDF-15 treatment numerically increased tumor weight (P = 0.0508) and significantly reduced intratumoral CD8+ T-cell density (P = 0.0290), recapitulating the infiltration deficit observed in aged hosts (**Figure 3A-C**). Conversely, aged mice with constitutive systemic *Gdf15* knockout developed smaller KPC tumors than aged wild-type controls (P = 0.0351) and had higher intratumoral CD8+ T-cell density (P = 0.0054; **Figure 3D-F**). These complementary perturbations support a contribution of GDF-15 to increased tumor burden linked to reduced CD8+ T-cell infiltration, prompting us to test whether therapeutic neutralization could improve immune control in aged hosts.

**Figure 3.**
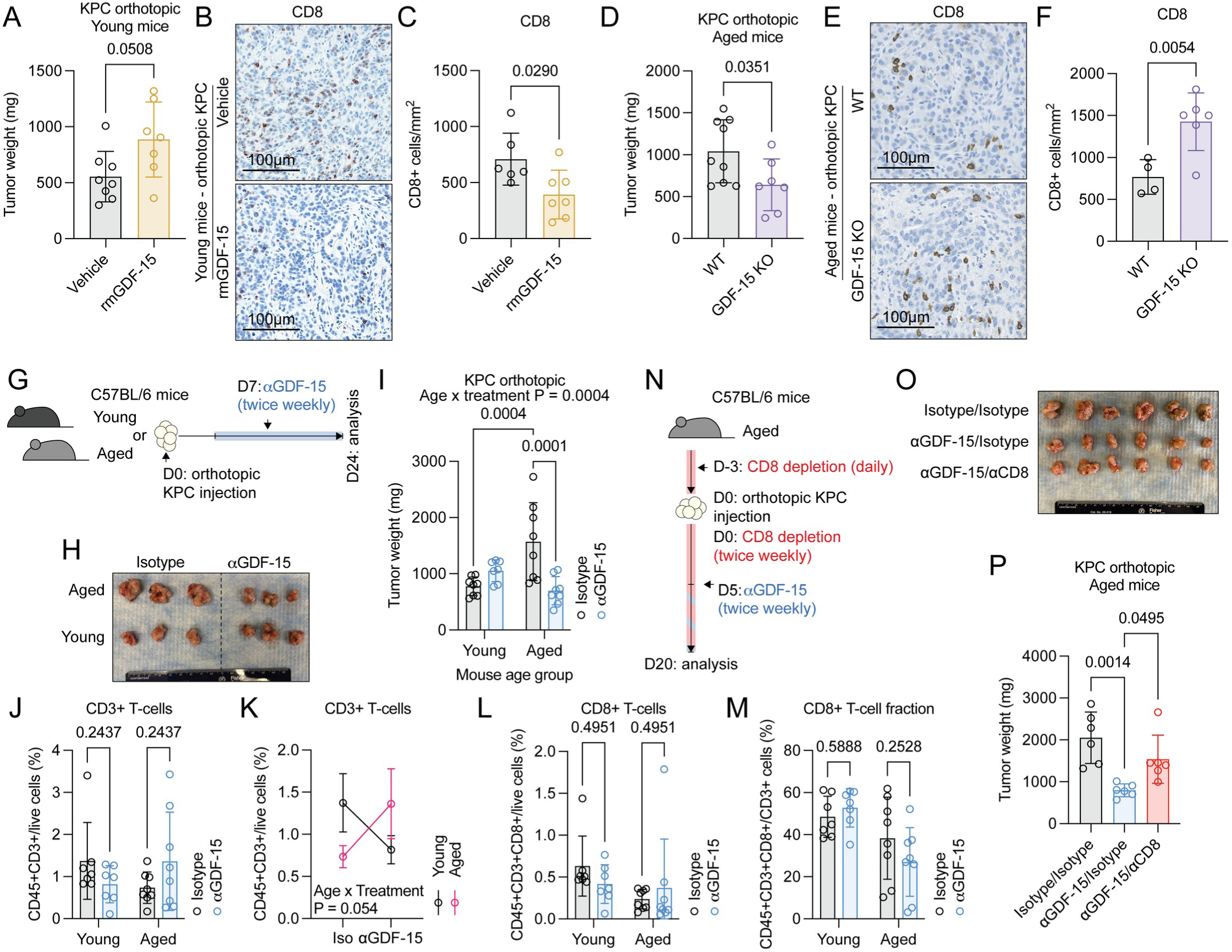
GDF-15 blockade suppresses pancreatic tumor growth in aged mice and is T-cell-dependent. (A-C) Recombinant murine GDF-15 (rmGDF-15) treatment of 8-week-old female C57BL/6 mice bearing orthotopic KPC tumors. Vehicle or rmGDF-15 (0.1 mg/kg, intraperitoneally) was administered twice weekly beginning on day 3, and tumors were collected on day 22. **(A)** Tumor weights (n = 8 vehicle and 7 rmGDF-15). **(B)** Representative CD8 immunohistochemistry and **(C)** CD8+ cell density in viable tumor areas (n = 6 vehicle and 7 rmGDF-15). **(D-F) (D)** Tumor weights 21 days after orthotopic KPC injection in aged female C57BL/6 wild-type (WT) and GDF-15-knockout mice (n = 9 WT and 7 knockout). **(E)** Representative CD8 immunohistochemistry and **(F)** CD8+ cell density in tumors from aged WT and GDF-15-knockout mice (>52 weeks old at injection), collected on day 21 (n = 4 WT and 6 knockout). **(G-M)** GDF-15 neutralization in female C57BL/6 mice bearing orthotopic KPC tumors. **(G)** Experimental design. Young (8 weeks) and aged (15 months) mice received anti-GDF-15 or mouse IgG1 isotype control (10 mg/kg, intraperitoneally, twice weekly) beginning on day 7; tumors were collected on day 24. **(H)** Photograph of tumors and **(I)** tumor weights (n = 8 young isotype, 7 young anti-GDF-15, 8 aged isotype, and 8 aged anti-GDF-15). **(J)** Flow-cytometric analysis of tumors showing CD45+CD3+ T-cells as a percentage of live cells and **(K)** Interaction plot of the data in J. **(L)** CD45+CD3+CD8+ T-cells as a percentage of live cells. **(M)** CD8+ cells as a percentage of CD45+CD3+ T-cells. For J-M, sample sizes were n = 7, 7, 8, and 8 for the respective groups. One young isotype sample was excluded from flow analysis because of technical limitations resulting in insufficient acquired events but remained in the tumor-weight analysis. **(N-P)** CD8 depletion during GDF-15 neutralization in a separate experiment using aged (19-21 months) female C57BL/6 mice bearing orthotopic KPC tumors. **(N)** Experimental design. Anti-CD8 or rat IgG control (250 µg per dose, intraperitoneally) was administered daily beginning on day -3 and twice weekly from day 0. Anti-GDF-15 or mouse IgG control (10 mg/kg, intraperitoneally) was administered twice weekly beginning on day 5. Tumors were collected on day 20. **(O)** Photograph of tumors and **(P)** tumor weights for isotype/isotype, anti-GDF-15/isotype, and anti-GDF-15/anti-CD8 groups (n = 6 per group). Each individual data point represents one mouse. For C and F, one section per mouse was analyzed within viable tumor areas; regional measurements in F were averaged per mouse. Scale bars in B and E, 100 µm. Data are mean ± SD, except K, which shows mean ± SEM. Statistical analyses: two-sided unpaired Welch’s t tests (A, C, D, F); ordinary two-way ANOVA with age, treatment, and their interaction, followed by Fisher’s LSD comparisons (I); ordinary two-way ANOVA with age, treatment, and their interaction (J-M); and ordinary one-way ANOVA followed by Tukey’s multiple-comparisons test across all three groups (P). (I) reports the age x treatment interaction and indicated pairwise comparisons; (K) reports the age x treatment interaction. Within-age treatment comparisons in J, L, and M used Holm-Šídák’s multiple-comparisons test. Pairwise P values in J, L, and M are Holm-Šídák-adjusted; those in P are Tukey-adjusted.

To determine whether GDF-15 could be targeted in the PDAC TME, we treated young and aged mice bearing orthotopic KPC tumors with an anti-GDF-15 neutralizing antibody or isotype control beginning 7 days after cancer-cell injection (**Figure 3G**). Neutralization reduced tumor weight in aged mice but did not significantly reduce tumor weight in young mice, with a significant age-by-treatment interaction (P = 0.0004; **Figure 3H-I**). Because our initial experiments used female hosts, we asked whether the therapeutic benefit extended to aged males, given evidence of sex-dependent effects in other aged tumor microenvironments (33). GDF-15 neutralization also reduced tumor weight in aged male mice bearing tumors derived from the male KPCY 6422c1 (C1) cell line (**Supplementary Figure S6A**), demonstrating activity in an additional model and host sex.

Having observed therapeutic activity across aged-host models, we next asked whether the response depended on host-derived GDF-15. We injected KPCY C5 cells into aged wild-type and *Gdf15*-knockout mice, retaining the same cancer-cell background while varying the host’s capacity to produce GDF-15. Neutralization reduced tumor weight in wild-type hosts but provided no significant additional benefit in knockout hosts (genotype-by-treatment interaction P = 0.0041; **Supplementary Figure S6B**). These findings suggest that the benefit of GDF-15 neutralization depends on host-derived GDF-15, rather than cancer-cell-derived GDF-15 alone.

Having established selective therapeutic activity of GDF-15 neutralization in aged hosts, we next examined whether improved tumor control was accompanied by increased T-cell infiltration, a reported effect of GDF-15 blockade (8,9). Total leukocyte infiltration did not differ significantly with anti-GDF-15 (**Supplementary Figure S6C**). The CD3+ T-cell fraction increased numerically in treated aged mice, but the age-by-treatment interaction did not reach statistical significance (P = 0.054; **Figure 3J-K**). Neither CD8+ T-cell frequency nor density increased significantly following neutralization, and the CD8+ fraction within T-cells remained lower in aged hosts overall (**Figure 3L-M**; **Supplementary Figure S6D-E**). Thus, GDF-15 neutralization improved tumor control without a consistent increase in intratumoral T-cell abundance in aged tumors.

Since GDF-15 neutralization reduced tumor burden without consistently increasing T-cell abundance, we asked whether its antitumor activity depended on T-cells or could be explained by T-cell-independent effects, including effects on cancer cells. Depletion of CD8+ T-cells alone significantly attenuated tumor suppression by anti-GDF-15 in aged mice (P = 0.0495; **Figure 3N-P**), identifying CD8+ T-cells as an important mediator of the therapeutic response. To determine whether any benefit remained following broader T-cell depletion, we depleted both CD4+ and CD8+ populations. Neutralization reduced tumor weight in T-cell-replete hosts but provided no significant benefit following combined depletion. A significant treatment-by-depletion interaction confirmed that the treatment effect differed according to T-cell depletion status (P = 0.0008; **Supplementary Figure S6F**). Peripheral-blood analysis at tumor collection confirmed marked reductions in both CD4+ and CD8+ T-cell frequencies in the depleted groups, irrespective of GDF-15 neutralization, whereas anti-GDF-15 alone did not significantly alter either population (**Supplementary Figure S6G**). Together, these experiments demonstrate that the antitumor benefit of GDF-15 neutralization in aged hosts depends on CD8+ T-cells, even though treatment does not consistently increase their intratumoral abundance.

### GDF-15 neutralization remodels T-cell spatial organization and activation-associated programs in aged TMEs

The contribution of CD8+ T-cells to the therapeutic effects of GDF-15 neutralization, despite limited changes in CD8+ T-cell abundance, led us to examine their organization and functional state within aged tumors. We used complementary experiments incorporating IMC, RNA sequencing of CD8+ T-cell isolates, and CyTOF to assess spatial relationships, transcriptional programs, and cellular phenotypes, respectively (**Figure 4A**). IMC populations were identified using the marker-defined clusters described above (**Supplementary Figure S2A**). GDF-15 neutralization consistently reduced tumor weight in the independent cohorts used for downstream analyses (**Supplementary Figure S7A-B**) without significantly increasing overall intratumoral CD8+ T-cell representation (**Figure 4B-C**). We therefore first examined whether treatment changed where these cells were positioned relative to cancer cells and other immune populations.

**Figure 4.**
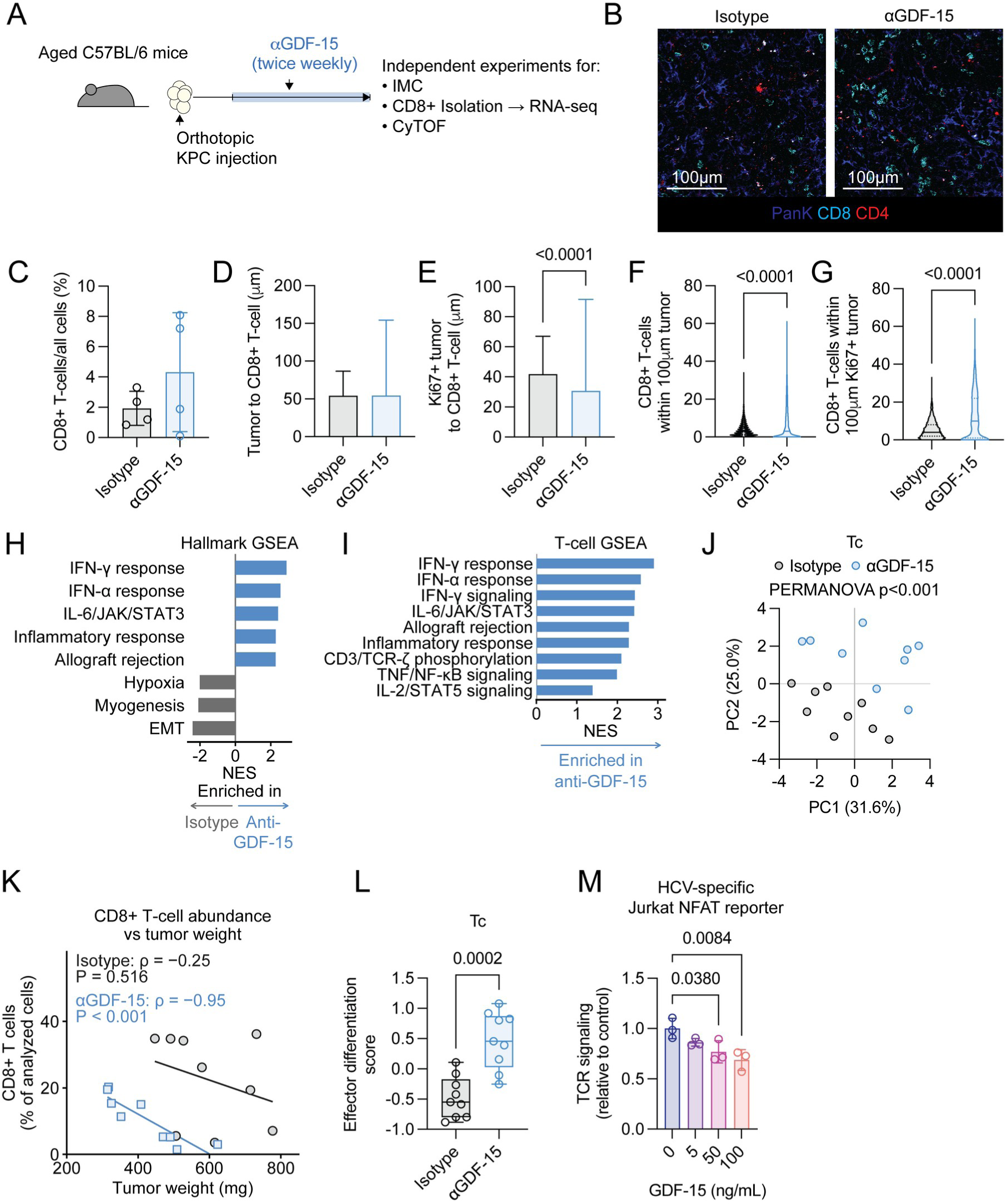
CD8+ T-cell spatial changes and immune responses to GDF-15 blockade in pancreatic cancer. **(A)** Overview of independent experiments assessing GDF-15 neutralization in aged mice bearing orthotopic KPC tumors using IMC, RNA sequencing of isolated CD8+ T-cells, and mass cytometry (CyTOF). **(B)** Representative IMC images of tumors from aged female C57BL/6 mice treated with isotype control or anti-GDF-15. PanK, blue; CD8, cyan; CD4, red. Scale bars, 100 µm. **(C)** CD8+ T-cells as a percentage of all classified cells. Each point represents one mouse, with one IMC region analyzed per mouse; n = 4 mice per treatment group. Bars show mean ± SD. Two-sided unpaired Welch’s t test. **(D)** Distances from individual tumor cells to the nearest CD8+ T-cell. **(E)** Corresponding distances from Ki67+ tumor cells. Bars show medians with interquartile ranges. Two-sided Fisher exact tests compared cell counts at or below versus above the pooled median distance. **(F)** Distributions of CD8+ neighbor counts within 100 µm of individual tumor cells. **(G)** Corresponding distributions around Ki67+ tumor cells. Distributions show medians and interquartile ranges, and two-sided unpaired Welch’s t tests compare mean neighbor counts. For D-G, cells were pooled from four mice per treatment group. The reported P values describe differences in the pooled cell distributions. (D), (F) Analyses included 26,049 isotype and 25,053 anti-GDF-15 tumor cells. (E), (G) Analyses included 4,982 isotype and 5,511 anti-GDF-15 Ki67+ tumor cells. **(H-I)** Gene set enrichment analyses of RNA-seq from tumor-derived CD8+ T-cells isolated by negative immunomagnetic selection from isotype-treated or anti-GDF-15-treated mice without CD4/CD8 depletion. Female C57BL/6 mice were 13-15 months old at orthotopic injection of 100,000 KPC cells. Anti-GDF-15 or isotype control was administered intraperitoneally beginning on day 6 and twice weekly thereafter; tumors were collected on day 21. n = 5 individual mice per group. Genes were ranked by DESeq2 Wald statistics for anti-GDF-15 versus isotype. **(H)** Eight Hallmark pathways with the smallest Benjamini-Hochberg false discovery rates (FDRs) across all 50 Hallmark pathways tested. **(I)** Nine pathways meeting FDR < 0.05 among a selected family of 13 T-cell/immune programs, with correction across all 13 programs. Definitions and membership of these 13 programs are provided in Supplementary Table S2. Bars show normalized enrichment scores (NES); positive values indicate enrichment with anti-GDF-15. **(J)** Principal component analysis of standardized mouse-level median intensities for 14 markers in the Tc population. PC1 and PC2 explain 31.6% and 25.0% of variance, respectively. PERMANOVA used Euclidean distances in the full standardized marker space, with exact enumeration of all 48,620 treatment-label assignments. **(K)** Associations between tumor weight and combined CD8+ T-cell abundance (Tc + Tc_PD1hi, percentage of analyzed cells after excluding multiplet-labeled events) as identified by CyTOF analysis, analyzed separately within each treatment arm. The denominator retained nonimmune (NI) and unassigned (UA) categories. Points represent individual mice (n = 9 per treatment arm). Two-sided Spearman P values were calculated using the asymptotic t approximation; lines show descriptive linear fits. **(L)** Tc effector differentiation scores, calculated as [z(EOMES) + z(KLRG1) + z(CD44) - z(CD62L)]/4. Each marker was standardized across all 18 mice before calculating the score. Boxes show medians and interquartile ranges; whiskers extend from minimum to maximum. Two-sided unpaired Welch’s t test. **(J-L)** n = 9 mice per treatment group; one mouse per arm lacked sufficient cells for CyTOF analysis. **(M)** HCV-specific Jurkat NFAT reporter activation following 48-hour pretreatment with GDF-15 at the indicated concentrations or vehicle control and subsequent 24-hour coculture with LCLs previously pulsed with HCV peptide (1 µg/mL). Activation was measured as the GFP+ fraction of viable singlet mCherry+ Jurkat cells and normalized to the mean of the 0 ng/mL GDF-15 + vehicle control wells. n = 3 technical replicates per dose. Data presented as mean ± SD. Ordinary one-way ANOVA with Dunnett’s multiple-comparisons test against the control condition.

The median distance from cancer cells to their nearest CD8+ T-cell did not differ significantly between treatment groups (**Figure 4D**). However, proliferating Ki67+ cancer cells were closer to CD8+ T-cells following GDF-15 neutralization (**Figure 4E**). Local neighborhood analysis also showed more CD8+ T-cells within 100 µm of both cancer cells overall and Ki67+ cancer cells (**Figure 4F-G**). CD8+ T-cells were additionally farther from the Arg1- or CD206-expressing TAM_III/TAM_IV macrophages (**Supplementary Figure S7C**). Thus, GDF-15 blockade was associated with greater local CD8+ T-cell presence around proliferating cancer cells and reduced proximity to selected macrophage populations, without a significant increase in overall CD8+ T-cell representation.

We next asked whether treatment also altered signaling programs relevant to antitumor immunity. We performed RNA sequencing of CD8+ T-cell-enriched isolates from an independent cohort of aged mice bearing KPC tumors treated with anti-GDF-15 or isotype control. Differential-expression analysis identified only modest treatment-associated transcriptional differences at the single gene level, while principal component analysis showed partial separation of samples by treatment with variability within each group (**Supplementary Figure S7D-E**). To determine whether these differences reflected coordinated changes in immune signaling, we performed gene-set enrichment analysis. GDF-15 neutralization enriched interferon-γ, interferon-α, IL-6/JAK/STAT3, and inflammatory-response programs (**Figure 4H**), together with CD3/T-cell receptor, IL-2/STAT5, and TNF/NF-κB signaling programs (**Figure 4I**). These findings associate GDF-15 blockade with increased expression of T-cell receptor signaling and cytokine-response programs in CD8+ T-cells, suggesting changes in responsiveness to immune stimulation alongside the spatial changes observed by IMC.

To further characterize the T-cell phenotypes accompanying treatment, we performed an additional experiment in which tumors were dissociated and analyzed by cytometry by time of flight (CyTOF) after GDF-15 neutralization or control treatment. Marker-expression profiles identified two CD8+ T-cell populations, annotated as Tc and PD-1-high Tc (**Supplementary Figure S7F**). Principal component analysis of Tc marker-expression profiles showed separation by treatment, supported by a significant multivariate difference between groups (PERMANOVA P < 0.001; **Figure 4J**). We combined these populations and expressed their abundance as a percentage of analyzed cells after excluding multiplet-labeled events to examine its relationship with tumor weight (**Figure 4K**). Higher CD8+ T-cell infiltration was strongly associated with lower tumor weight in treated mice (Spearman ρ = −0.95, P < 0.001), whereas the association in controls was weaker and not statistically significant (ρ = −0.25, P = 0.516). Taken together with the diminished effect of T-cell depletion in untreated aged hosts and the attenuation of therapeutic benefit with depletion during GDF-15 blockade, this relationship supports GDF-15 neutralization as a means of restoring effective T-cell-mediated tumor control in aged mice.

To characterize the phenotypic changes underlying the multivariate differences, we examined markers of T-cell differentiation. An exploratory effector differentiation score combining EOMES, KLRG1, and CD44 expression with inversely weighted CD62L expression was higher following GDF-15 neutralization in both Tc cells (P = 0.0002; **Figure 4L**) and PD-1-high Tc cells (P = 0.0080; **Supplementary Figure S7G-H**). These findings are consistent with a shift toward an antigen-experienced, effector-differentiated phenotype, rather than a direct measurement of cytotoxic function.

The enrichment of T-cell receptor signaling programs following GDF-15 blockade led us to test whether GDF-15 exposure could suppress antigen-triggered signaling in a setting independent of recruitment into tumors. We exposed hepatitis C virus (HCV)-specific CD8+ Jurkat NFAT reporter T-cells to GDF-15 for 48 hours before stimulation with lymphoblastoid antigen-presenting cells and cognate HCV peptide. GDF-15 significantly reduced antigen-induced NFAT reporter activation (**Figure 4M**), providing complementary evidence that it can constrain responses to antigen encountered by CD8+ T-cells. Together, the spatial, transcriptional, phenotypic, and reporter analyses support effects of GDF-15 on T-cell organization and responsiveness that are not fully captured by measurements of intratumoral T-cell abundance.

### GDF-15 is associated with survival and immune phenotypes in patients receiving vaccine-based immunotherapy for PDAC

Our findings that GDF-15 blockade improved T-cell-dependent tumor control and that GDF-15 exposure suppressed antigen-triggered signaling led us to examine its relevance in patients receiving immunotherapy designed to stimulate antigen-specific antitumor T-cell responses. Serum and peripheral-blood samples were analyzed from patients with resectable PDAC enrolled in arms A-C of a trial evaluating GVAX-based immunotherapy (NCT02451982) (22) (**Figure 5A**). Patients received the granulocyte-macrophage colony-stimulating factor (GM-CSF)-secreting pancreatic cancer cell vaccine GVAX and low-dose cyclophosphamide, with nivolumab added in arm B and nivolumab plus the CD137 agonist urelumab in arm C. Samples collected before treatment (D0) and approximately 2 weeks later (D14), before surgical resection, allowed us to assess circulating GDF-15 and its relationship with peripheral immune changes during neoadjuvant therapy.

**Figure 5.**
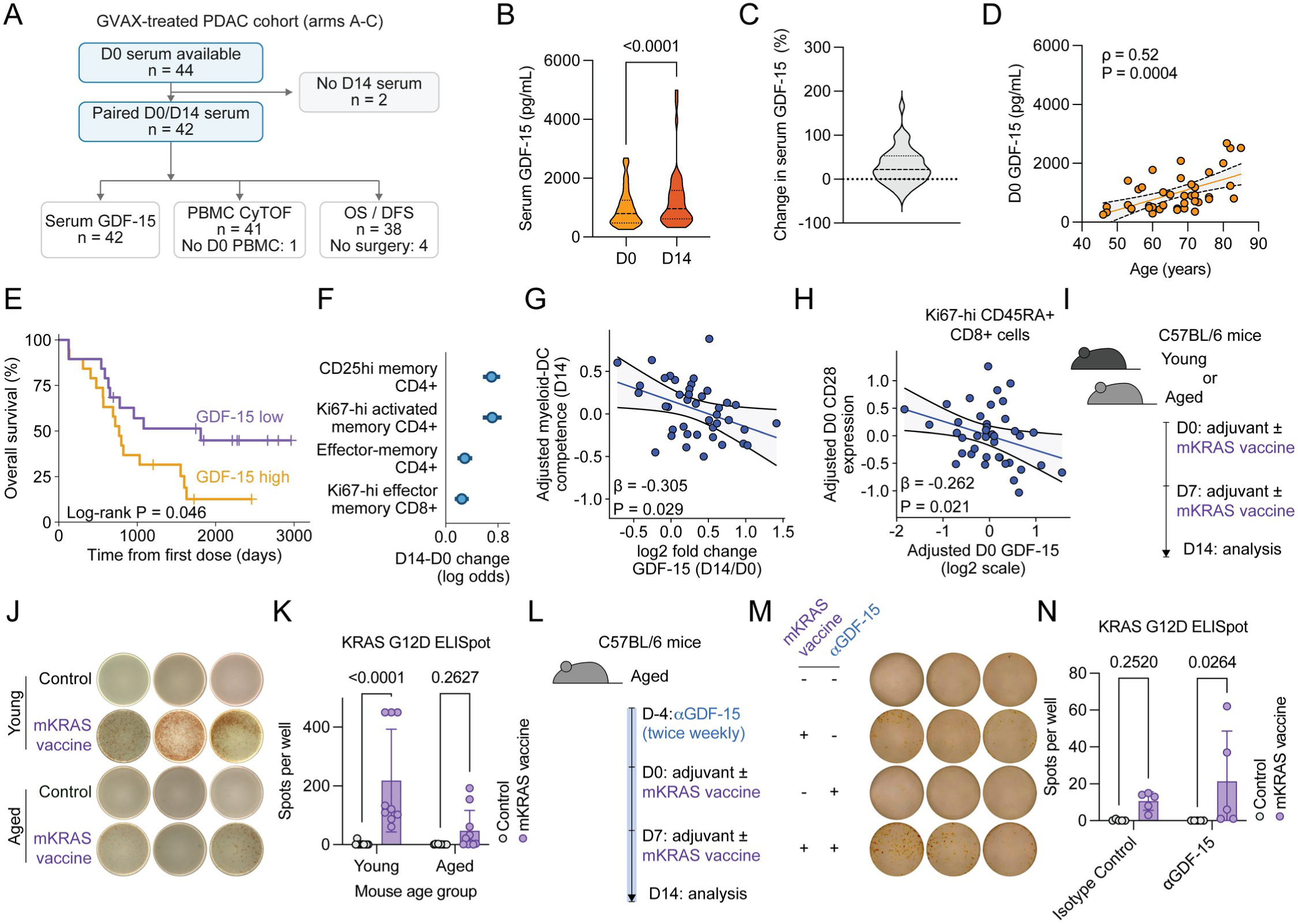
GDF-15 is associated with altered immune responses in patients receiving GVAX and is targetable in aged mice receiving an mKRAS vaccine. **(A)** Overview of the correlative study cohort from arms A-C of the clinical trial (NCT02451982), which evaluated neoadjuvant and adjuvant GVAX-based immunotherapy in patients with surgically resectable pancreatic ductal adenocarcinoma. **(B)** Paired serum GDF-15 concentrations before treatment (D0) and at D14 (n = 42 patients). **(C)** Within-patient percentage change in serum GDF-15 from D0 to D14 (n = 42 patients). **(D)** Association between age and D0 serum GDF-15 (n = 42 patients). **(E)** Kaplan-Meier overall survival from first dose of study drug, stratified by median D0 serum GDF-15 (GDF-15 low, n = 19; GDF-15 high, n = 19). **(F)** Mean paired changes from D0 to D14 in the log odds of abundance of the indicated peripheral blood T-cell populations among 41 patients from arms A-C. Points represent mean within-patient changes; horizontal lines indicate t-distribution-based 95% confidence intervals. Changes were assessed using two-sided paired t tests. **(G)** Association between serum GDF-15 fold change, log2(D14/D0), and D14 myeloid-DC competence, adjusted for baseline competence, baseline GDF-15, age, trial arm and acquisition batch. **(H)** Association between D0 serum GDF-15 and CD28 expression in Ki67-hi CD45RA+ CD8+ cells, adjusted for age, trial arm and acquisition batch. (G, H) Each point represents one patient (n = 41); fitted lines and shaded bands indicate adjusted relationships and pointwise 95% confidence intervals. Nominal, two-sided P values are from covariate-adjusted linear models with HC3 robust covariance. **(I-K) (I)** Vaccination schedule for young (8-week-old) and aged (19-21-month-old) female C57BL/6 mice. Mice received CpG adjuvant alone or mKRAS vaccine with adjuvant on D0 and D7, with spleen collection on D14. **(J)** Representative KRAS G12D-stimulated ELISpot wells. **(K)** ELISpot quantification. Each point represents one mouse: young control, n = 10; young vaccinated, n = 9; aged control and vaccinated, n = 10 each. Three young vaccinated wells with spots too numerous to count were assigned an upper reporting value of 450 spots. **(L-N) (L)** Treatment schedule for aged female C57BL/6 mice (18 months old) receiving adjuvant alone or mKRAS vaccine with adjuvant, with anti-GDF-15 or isotype control. Anti-GDF-15 or mouse IgG1 isotype control was administered intraperitoneally at 10 mg/kg beginning 4 days prior to vaccination and continued twice weekly. Vaccination occurred on D0 and D7, with spleen collection on D14. **(M)** Representative KRAS G12D-stimulated ELISpot wells. **(N)** ELISpot quantification (n = 5 mice per group). (K, N) Points represent individual mice, and bars show mean ± SD. Statistical comparisons used ordinary two-way ANOVA followed by Fisher’s LSD tests comparing control and vaccinated mice within each age group (K) or antibody-treatment arm (N). (B) Two-sided paired Wilcoxon signed-rank test. (D) Spearman correlation. (E) Log-rank test. (B, C) Violin plots show the distributions, with the larger dashed line indicating the median and smaller dotted lines indicating the quartiles.

We first characterized circulating GDF-15 before treatment and during the two-week neoadjuvant treatment interval. Among 42 patients with paired serum samples, GDF-15 increased from baseline to D14 (P < 0.0001; **Figure 5B**), with increases in 32 patients (76%; **Figure 5C**; **Supplementary Figure S8A**). Older age was associated with higher GDF-15 at both baseline (Spearman ρ = 0.52, P = 0.0004; **Figure 5D**) and D14 (ρ = 0.58, P < 0.0001; **Supplementary Figure S8B**). These findings establish the circulating GDF-15 profile in this treatment setting, without determining whether the increase during treatment affected therapeutic benefit.

We next asked whether pretreatment GDF-15 was associated with subsequent clinical outcome. Among 38 patients with survival data measured from first dose of study drug, median follow-up estimated by reverse Kaplan-Meier was 2,275 days (**Supplementary Figure S8C**). Patients with baseline GDF-15 at or below the cohort median had longer overall survival than those with higher levels (log-rank P = 0.046; **Figure 5E**). The unadjusted hazard ratio for higher versus lower GDF-15 was 2.22 (95% CI, 0.99-4.99, P = 0.052). We also adjusted these hazard ratio estimates for age (HR, 2.13), trial arm (HR, 1.88), or both (HR, 1.73), all of which showed trends toward longer survival in patients with lower GDF-15 (**Supplementary Figure S8D**).

Given the favorable response and survival signals reported for the urelumab-containing arm C (22), and the limited number of deaths in this arm within our cohort (3 of 8 patients), we examined whether the pooled association depended on its inclusion. Excluding arm C while retaining the full survival cohort’s median cutoff yielded a directionally consistent association, with higher baseline GDF-15 associated with an estimated 1.75-fold greater mortality hazard in arms A-B (95% CI, 0.73-4.19; **Supplementary Figure S8E**). Although this smaller analysis did not reach statistical significance, the elevated hazard estimate supports further investigation of baseline GDF-15 as a marker of outcome across vaccine-based regimens.

We also asked whether the increase in GDF-15 during the neoadjuvant interval was associated with poorer survival. After adjustment for baseline GDF-15, there was no clear association between the fold change from D0 to D14 and overall survival measured from first dose of study drug (HR per doubling of D14/D0, 0.97; 95% CI, 0.39-2.40; P = 0.941; **Supplementary Figure S8F**). Although higher pretreatment GDF-15 showed a trend toward poorer survival, the rise observed during treatment showed no clear survival association and may reflect changes occurring over time in patients with pancreatic cancer rather than a vaccination or treatment-specific effect.

To examine the immune changes accompanying treatment and their relationship with circulating GDF-15, we profiled peripheral-blood cells at baseline and D14 by CyTOF. Marker-expression profiles defined 22 populations, whose phenotypic relationships were visualized by uniform manifold approximation and projection (UMAP) (**Supplementary Figure S9A-B**). Paired analyses showed increases in several proliferating and memory T-cell populations, including a Ki67-high effector memory CD8+ population and activated or memory CD4+ subsets, consistent with T-cell activation during GVAX-based immunotherapy (**Figure 5F**). Against this background, we examined whether GDF-15 was associated with the abundance or marker-expression profiles of these populations. Although selected T-cell populations showed nominal associations with GDF-15, broader analyses did not identify consistent relationships with overall T-cell abundance or global marker-expression changes (**Supplementary Figure S10A-E**).

We next focused on antigen-presentation and costimulatory phenotypes that could influence responses to vaccination. Using markers available in the CyTOF panel, we calculated an exploratory myeloid/DC score combining standardized HLA-DR and CD86 expression (**Supplementary Figure S11A**). Greater increases in circulating GDF-15 were associated with lower D14 scores after adjustment for baseline score, baseline GDF-15, age, trial arm, and acquisition batch (β = −0.305, P = 0.029; **Figure 5G**). A related score that additionally incorporated inversely weighted PD-L1 and ARG1 expression was also negatively associated with D14 GDF-15 (β = −0.290, P = 0.025; **Supplementary Figure S11B-C**). These exploratory associations linked higher GDF-15 to less favorable antigen-presentation and costimulatory marker profiles.

We also examined costimulatory receptor expression within the T-cell compartment. Higher baseline GDF-15 was associated with lower baseline CD28 expression in Ki67-high CD45RA+ CD8+ T-cells after adjustment for age, trial arm, and acquisition batch (β = −0.262, P = 0.021; **Figure 5H**). This association linked higher circulating GDF-15 to reduced expression of a costimulatory receptor within an actively proliferating CD8+ subset before treatment. Together, these findings linked GDF-15 to selected antigen-presentation and T-cell costimulatory phenotypes rather than to a consistent change in overall peripheral T-cell abundance.

The clinical associations between GDF-15 and immune phenotypes during GVAX-based therapy led us to examine antigen-specific vaccine responses in a controlled experimental setting. We used a mutant KRAS (mKRAS) vaccine in tumor-free mice to assess these responses without the potentially confounding effects of differences in tumor burden. Young and aged mice received mKRAS vaccine with adjuvant or adjuvant alone on days 0 and 7, followed by splenocyte isolation on day 14 (**Figure 5I**). Vaccination significantly increased KRAS G12D-stimulated ELISpot responses in young mice, whereas the increase in aged mice did not reach statistical significance (**Figure 5J-K**). Unstimulated responses did not differ significantly between vaccinated and adjuvant-only mice within either age group (**Supplementary Figure S12A**).

We next tested whether aged mice mounted antigen-specific vaccine responses during GDF-15 blockade. Tumor-free aged mice received anti-GDF-15 or isotype control beginning before vaccination (**Figure 5L**). Vaccination increased KRAS G12D-stimulated ELISpot responses in mice receiving anti-GDF-15 (P = 0.0264), whereas the corresponding increase in isotype-treated mice did not reach statistical significance (P = 0.2520; **Figure 5M-N**). Among vaccinated aged mice, GDF-15 neutralization did not significantly alter CD8+ T-cell frequencies in peripheral blood or spleen (**Supplementary Figure S12B-C**). These findings demonstrate that aged hosts can mount antigen-specific vaccine responses during GDF-15 blockade without a detectable increase in overall CD8+ T-cell frequency. We next asked whether incorporating GDF-15 neutralization into a regimen combining therapeutic cancer vaccination with checkpoint blockade could translate this approach into improved tumor control in aged hosts.

### GDF-15 neutralization improves tumor control with mKRAS vaccination and checkpoint blockade in aged hosts

We combined mKRAS vaccination with dual PD-1/CTLA-4 blockade, a strategy evaluated clinically in resected PDAC to support vaccine-induced T-cell responses (14). Young and aged mice received orthotopic KPC injections, followed by vaccination on days 3 and 10 and antibody treatment beginning on day 3 and continuing twice weekly. Tumors and spleens were collected on day 21 to assess tumor burden, intratumoral immune composition and phenotypes, and systemic antigen-specific T-cell responses (**Figure 6A**). Six treatment groups evaluated GDF-15 neutralization and dual checkpoint blockade individually and together, and the addition of vaccination to checkpoint blockade with or without anti-GDF-15. All groups received CpG adjuvant, and the vaccination groups also received mKRAS peptides (**Figure 6B**).

**Figure 6.**
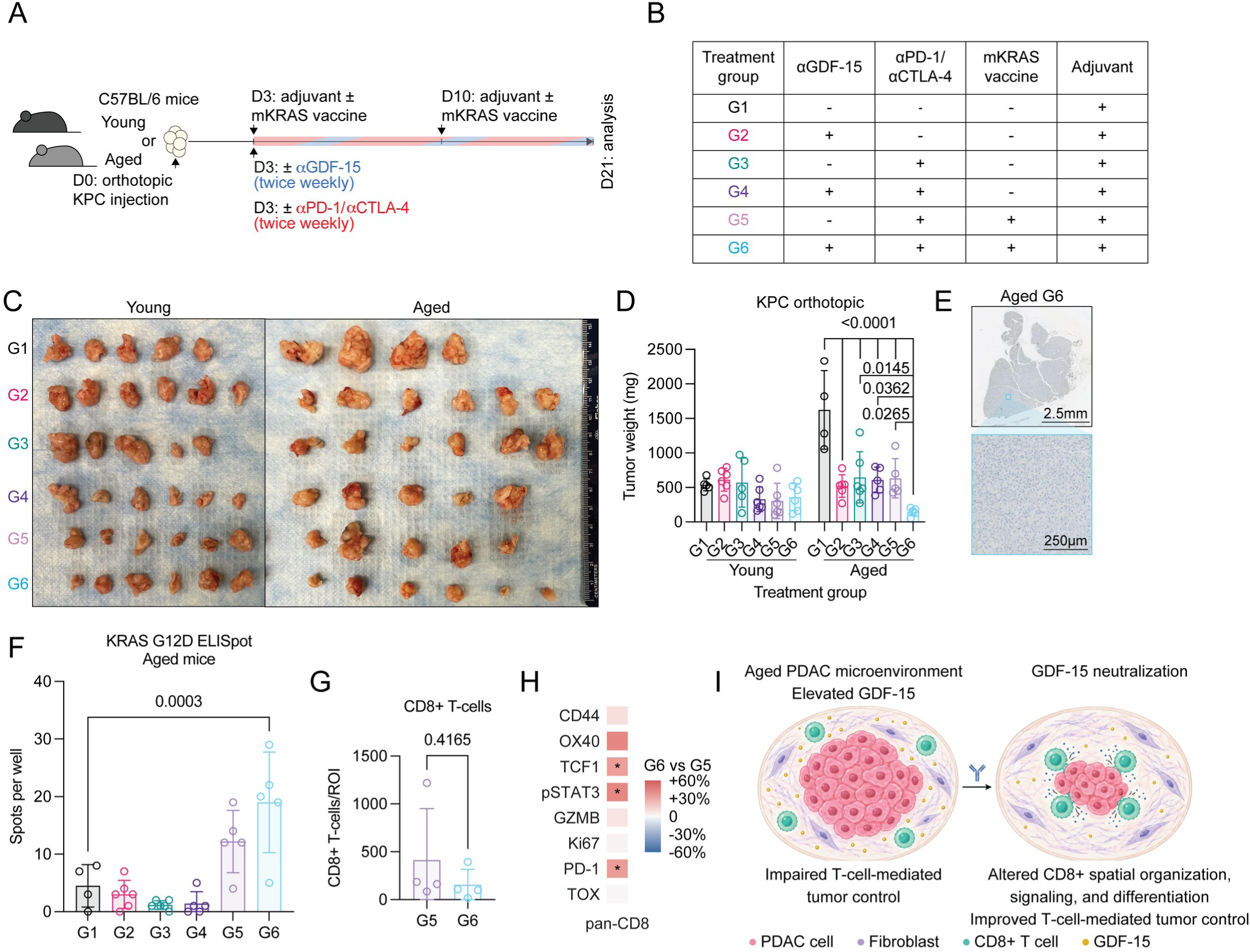
GDF-15 neutralization improves tumor control with combined vaccination and immune checkpoint blockade in aged mice. **(A)** Experimental design. Young (10-week-old) and aged (18-month-old) female C57BL/6 mice received orthotopic injections of 50,000 KPC cells on D0. CpG alone or pooled mutant KRAS (mKRAS) peptide vaccine with CpG was administered on D3 and D10. Anti-GDF-15, anti-PD-1, anti-CTLA-4, or corresponding isotype controls were administered twice weekly beginning on D3. Tumors and spleens were collected on D21. **(B)** Summary of treatment groups. All groups received CpG adjuvant; groups without the indicated antibody received the corresponding isotype control. **(C)** Photographs of tumors collected from young and aged mice, organized by treatment group. **(D)** Tumor weights at experimental endpoint. Group sizes for G1-G6 were 5, 6, 5, 6, 6 and 6 young mice and 4, 6, 6, 5, 5 and 6 aged mice, respectively. Statistical comparisons used ordinary two-way ANOVA with age and treatment as factors, followed by Holm-Šídák correction across all 15 pairwise treatment comparisons within each age group, with separate comparison families for young and aged mice. **(E)** Representative Ki67 immunohistochemistry of pancreatic tissue from an aged G6 treatment group mouse, shown at low magnification with an enlarged view of the indicated region. Scale bars, 2.5 mm and 250 µm, respectively. **(F)** KRAS G12D-specific IFN-γ ELISpot responses in aged mice. Splenocytes were stimulated overnight with KRAS G12D peptide. Group sizes for G1-G6 were 4, 6, 6, 5, 5 and 5 mice, respectively. Comparisons used ordinary one-way ANOVA followed by Dunnett’s correction for comparisons against G1. **(G)** CD8+ T-cell counts per region of interest (ROI), measured by imaging mass cytometry in aged G5 and G6 tumors. Any repeat ROI counts were averaged within each mouse; n = 4 mice per group. Groups were compared using a two-sided unpaired Welch’s t test. **(H)** Relative differences in CD8+ T-cell marker expression between aged G6 and G5 tumors, calculated as 100 x (G6 mean/G5 mean - 1) using mouse-level mean expression values (n = 4 mice per group). CD8+ T-cells comprise the Tc_I, Tc_II and Tc_III populations (described in Supplementary Figure S2A). Asterisks indicate nominal P < 0.05 from two-sided Welch’s t tests. **(I)** Conceptual summary of GDF-15 neutralization and associated changes in tumor-immune organization, T-cell function and tumor control in aged microenvironments. (D, F, G) Each point represents one mouse; bars show mean ± SD.

In aged hosts, GDF-15 neutralization alone and dual checkpoint blockade each reduced tumor weight relative to control, with no significant difference between them (**Figure 6C-D**). Adding either GDF-15 neutralization or vaccination to checkpoint blockade did not significantly reduce tumor weight further. However, combining all three interventions reduced tumor weight relative to both vaccination plus checkpoint blockade (G6 versus G5; P = 0.0265) and GDF-15 neutralization plus checkpoint blockade (G6 versus G4; P = 0.0362; **Figure 6D**). Thus, adding GDF-15 neutralization improved tumor control achieved with vaccination plus dual checkpoint blockade in aged hosts, although its addition to checkpoint blockade alone provided no detectable additional benefit.

Examination of the resected tumors/pancreata from aged mice receiving the full combination revealed no identifiable tumor, consistent with evidence of tumor clearance, in one mouse, which was not observed in any other treatment group (**Figure 6E**). This result prompted us to examine whether the therapeutic benefit was already evident at an earlier endpoint. In an independent experiment, we initiated treatment on day 7 after KPC injection, allowing additional time for tumor establishment before treatment, and collected tumors on day 15 (**Supplementary Figure S13A**). Adding GDF-15 neutralization to vaccination plus checkpoint blockade again reduced tumor weight (P = 0.0020; **Supplementary Figure S13B-C**), demonstrating that the benefit remained evident with later treatment initiation and a shorter treatment interval in more established tumors.

Because the small residual tumors following combination therapy yielded insufficient T-cells for functional analysis, we assessed antigen-specific responses in the spleen. In aged mice, the full combination elicited greater KRAS G12D-specific IFN-γ ELISpot responses than adjuvant control (P = 0.0003; **Figure 6F**). In young mice, both vaccination-containing regimens elicited significant responses relative to control (**Supplementary Figure S14A**). Thus, the improved tumor control achieved with the full combination in aged hosts was accompanied by systemic vaccine-antigen-specific immunity.

We next examined whether the additional tumor control provided by GDF-15 neutralization was accompanied by changes in intratumoral CD8+ T-cell abundance or phenotype. Adding anti-GDF-15 to vaccination and dual checkpoint blockade did not significantly increase CD8+ T-cell counts (**Figure 6G**; **Supplementary Figure S14B-D)** but was associated with higher TCF1, pSTAT3, and PD-1 expression (**Figure 6H**). Principal component analysis suggested a shift in CD8+ T-cell marker profiles between these regimens, although the overall multivariate comparison did not reach statistical significance (P = 0.057; **Supplementary Figure S14E**). Comparing GDF-15 neutralization alone with dual checkpoint blockade alone also suggested differences in the combined marker profiles by PCA, despite no significant differences in individual markers (**Supplementary Figure S14F-G**). These findings suggest that GDF-15 blockade may influence CD8+ T-cell phenotypes differently from checkpoint inhibition, with its additional therapeutic benefit within the vaccine-containing regimen accompanied by changes in T-cell phenotype without a detectable increase in CD8+ T-cell abundance.

We also examined whether these phenotypic changes extended to tumor-associated macrophages. Macrophage abundance was assessed across treatment groups (**Supplementary Figure S14H-I**). Individual macrophage markers did not differ significantly between GDF-15 neutralization alone and dual checkpoint blockade alone (**Supplementary Figure S14J**). However, adding anti-GDF-15 to vaccination plus checkpoint blockade was associated with higher CD40 and pSTAT3 expression in TAM_I/TAM_II macrophages at nominal significance (**Supplementary Figure S14K**). Thus, the additional tumor control was accompanied by selected costimulatory and signaling changes in both T-cell and macrophage compartments. Together with the human myeloid/DC findings, these observations raise the possibility that improved antigen presentation and costimulatory support contribute to more effective antitumor T-cell responses during GDF-15 blockade. Collectively, these experiments demonstrate that targeting GDF-15 improves tumor control achieved with mKRAS vaccination and dual checkpoint blockade in aged hosts, supporting a strategy that combines antigen-specific immune stimulation with relief of age-associated immune constraints (**Figure 6I**).

## Discussion

Understanding how aging limits antitumor immunity requires considering both changes within immune cells and changes in the tissue environment in which they function. Our results identify GDF-15 as a targetable, age-associated host signal that limits T-cell-mediated control of PDAC. This finding builds on our previous identification of GDF-15 within the tumor-promoting secretome of aged pancreatic fibroblasts (4) and work by Gupta et al. linking stromal aging to immune exclusion and metastasis, with young fibroblasts partially reversing these features in aged hosts (5). Complementary studies by Chen et al. demonstrated that impaired dendritic-cell-mediated priming and signals within the aged tumor microenvironment can constrain otherwise competent T-cells, and that myeloid-directed therapy can restore antitumor immunity using model antigens (34). Earlier work also established that aged hosts can mount protective antitumor responses when provided with appropriate costimulation (35). Our results identify a specific molecular contributor, GDF-15, to this therapeutically reversible constraint in PDAC. The dependence of treatment benefit on host-derived GDF-15, together with its attenuation following CD8+ T-cell depletion, connects an age-associated host signal to impaired T-cell-mediated tumor control.

The effects of aging nevertheless depend on the tumor and treatment context. An age-associated γδ17 T-cell-neutrophil axis suppressed CD8+ T-cell activity and promoted melanoma lung metastasis in male mice (36), whereas older age was associated with greater responsiveness to PD-1 blockade in patients and mouse models of melanoma (37). An age-informed approach therefore requires identifying the particular constraints operating in a given tumor rather than assuming a uniform decline in immune competence. Our experiments establish GDF-15 as one such actionable constraint in aged PDAC, while leaving the relative contributions of immune-cell-intrinsic aging and environmental signals unresolved.

Prior studies have established several mechanisms through which GDF-15 regulates antitumor immunity, including suppression of macrophage surveillance in pancreatic cancer models and inhibition of T-cell recruitment through integrin-mediated adhesion (7,8). Increased intratumoral T-cell abundance also accompanied clinical activity of GDF-15 neutralization with nivolumab in patients with checkpoint-refractory cancers (9). Our findings extend this work by showing that GDF-15 blockade can improve T-cell-dependent tumor control in aged PDAC without a consistent increase in intratumoral T-cell abundance. This benefit was accompanied by closer spatial relationships between CD8+ T-cells and proliferating cancer cells, enrichment of antigen-receptor and cytokine-response programs, and changes in T-cell differentiation markers. Suppression of antigen-triggered signaling by GDF-15 *in vitro* provides complementary evidence of an effect on T-cell responsiveness beyond recruitment into tumors. A remaining limitation is that our experiments do not resolve the relative contributions of altered trafficking, spatial organization, and signaling to improved tumor control. The T-cell depletion experiments nevertheless establish a T-cell-dependent component of therapeutic benefit, supporting assessment of T-cell organization and state alongside abundance to capture the immune consequences of GDF-15 neutralization more fully.

The receptors and cellular pathways responsible for these effects in PDAC remain unresolved. GDF-15 has been reported to promote regulatory T-cell differentiation and suppressive function through CD48 in hepatocellular carcinoma, providing precedent for effects on T-cell signaling and state (31). More recently, GDF-15 was shown to regulate autoimmune T-cell responses indirectly through brainstem GFRAL and sympathetic signaling in models of neuroinflammation (38). Although neither mechanism is established in PDAC, the latter finding indicates that low GFRAL expression in tumor tissue cannot exclude a systemic GFRAL-dependent contribution. Our exploratory analyses therefore do not distinguish direct effects on T-cells from indirect effects through antigen-presenting cells, other immune populations, or systemic pathways. Resolving these possibilities will clarify how GDF-15 shapes antitumor immunity and inform therapeutic combinations. Neutralization of the GDF-15 ligand nonetheless provides a means of targeting its contribution to impaired tumor control while the responsible pathways are defined.

We found that in patients receiving GVAX-based therapy, circulating GDF-15 was associated with age and selected antigen-presentation and T-cell costimulatory phenotypes, raising the possibility that this age-associated signal influences responses to vaccine-based immunotherapy. Prior studies showed that GDF-15 can impair dendritic-cell maturation and T-cell stimulatory capacity, including reduced HLA-DR and CD86 expression (39), and inhibit dendritic-cell maturation and migration in studies of ovarian cancer (40). These findings provide biological context for the inverse associations between circulating GDF-15 and myeloid/DC marker scores in our cohort. Effects on antigen-presenting cells may operate alongside direct effects on T-cells and other host-mediated pathways, suggesting that the benefit of GDF-15 neutralization may reflect coordinated changes across interacting immune populations.

These observations support investigating GDF-15 blockade alongside strategies that stimulate antigen-specific immunity. Dendritic-cell insufficiency limits immune surveillance in PDAC and inducing T-cell immunity can overcome resistance to checkpoint blockade (41,42). Clinical studies have further demonstrated the feasibility and immunogenicity of mKRAS vaccination with dual checkpoint blockade and the capacity of personalized neoantigen vaccination to generate durable CD8+ T-cell responses in PDAC (14,43). In our aged models, adding GDF-15 neutralization to mKRAS vaccination and dual checkpoint blockade improved tumor control, with benefit reproduced after later treatment initiation. Adding neutralization to checkpoint blockade without vaccination provided no detectable additional benefit. This pattern supports combinations that pair antigen-specific stimulation with relief of age-associated immune constraints, without establishing synergy or a requirement for vaccination. With GDF-15 blockade already being evaluated clinically for cachexia in PDAC, our findings provide a rationale for extending this therapeutic approach to enhance vaccine-based antitumor immunity (NCT06989437) (44). Further studies of GDF-15 neutralization in combination with immunotherapies in PDAC should distinguish effects on initial priming, maintenance of vaccine-induced responses, generation of memory T-cells, and activity within tumors, while prospectively evaluating GDF-15 alongside age and immune features to guide patient selection.

Collectively, our findings position host aging and age-related changes in the TME as a source of actionable signals that can inform therapy development and testing for patients with cancer. GDF-15 provides a concrete example of how identifying and targeting an age-associated host constraint can strengthen T-cell-mediated tumor control and vaccine-based combination therapy. Incorporating host aging into preclinical immunotherapy development can therefore reveal therapeutic opportunities relevant to the older population most affected by PDAC.

## Acknowledgments

D.J.Z. is supported by a MacMillan Scholars Pathway to Independence Award from Johns Hopkins, The Johns Hopkins Clinician Scientist/Passano Foundation Clinician Scientist Award, The Concern Foundation (153639), NIH/NCI R01CA197296, Department of War CDMRP PCARP (HT94252510664), FY2027 Maryland Cigarette Restitution Fund (90120942), the MD Anderson Cancer Center

SPORE in Gastrointestinal Cancer Grant P50 CA221707, and the Maryland Cancer Moonshot Scholar Award (143997).

We thank all members of the gastrointestinal oncology program at Johns Hopkins for their helpful suggestions. We thank Dr. Rose Parkinson for her careful review of clinical data from analyses related to patients enrolled in NCT02451982. We are grateful to the patients whose participation in clinical studies enabled this research.

During preparation of this manuscript, the authors used generative artificial intelligence (AI) tools to assist with obtaining background information/research, improving the quality of the writing for the manuscript, generating the summary schematic image, and data analysis and visualization through adaptation of code. The authors reviewed and revised the AI-assisted content, verified its accuracy against source materials, and take full responsibility for the final manuscript.

## Conflict of interest disclosure statement

S.Y. Maru reports personal fees from Omni Health Media and personal fees from Sermo outside the submitted work.

J. Medina-Echeverz is an employee of CatalYm GmbH.

J.W. Zimmerman reports grants and other support from Roche/Genentech, personal fees from Sermo, and personal fees from ZoomRx outside the submitted work.

M. Yarchoan reports institutional research funding to Johns Hopkins from Bristol Myers Squibb, Genentech/Roche, Incyte, Merck; consulting/honoraria from AstraZeneca, Boehringer Ingelheim (uncompensated), Boston Scientific (uncompensated), Bristol Myers Squibb, Genentech/Roche, and Incyte; and uncompensated service on Data Monitoring Committees/Data Safety Monitoring Boards for AstraZeneca and Incyte. M.Y. is a co-inventor on filed and licensed patents related to therapeutic cancer vaccines that are assigned to Johns Hopkins, and is a cofounder of and holds equity in Adventris Pharmaceuticals.

M. Haake reports employment with and stock ownership in CatalYm GmbH.

J. Wischhusen reports being an inventor on patents related to GDF-15 as a biomarker and therapeutic target in cancer, and a founder, shareholder and advisor of the biotech company CatalYm GmbH.

E.M. Jaffee reports personal fees from Abmeta Therapeutics, Adventris Pharmaceuticals, HDT Bio, Surge Therapeutics, NeoTX, Neuvogen, Candel Therapeutics, Moderna, and AstraZeneca, grants from the Lustgarten Foundation, Genentech, and Break Through Cancer Foundation, and other support from Mestag Therapeutics and Agenus outside the submitted work. She also reports industry grant support from Agenus. She serves as Chief Medical Advisor to the Lustgarten Foundation, co-founded Abmeta Therapeutics and Adventris Pharmaceuticals, and serves on scientific advisory boards for Mestag Therapeutics, Surge Therapeutics, Break Through Cancer Foundation, HDT Bio, Neuvogen, Candel Therapeutics, Sanofi, NeoTX, Moderna, and AstraZeneca. E.M. Jaffee holds equity in Adventris Pharmaceuticals and serves as a consultant to the company. Adventris Pharmaceuticals has licensed technology described in this study from Johns Hopkins University. E.M. Jaffee and the University are entitled to royalty distributions related to the licensed technology. Johns Hopkins University reviewed and approved this arrangement in accordance with its conflict of interest policies.

N. Zaidi reports consulting and personal fees from Genentech, consulting and other support from Adventris Pharmaceuticals, and an mKRAS peptide vaccine patent licensed to Adventris Pharmaceuticals.

D.J. Zabransky reports grants and other support from Roche/Genentech, personal fees from Omni Health Media, personal fees from Sermo, personal fees from Atheneum, personal fees from Escientiq, personal fees from Deerfield Institute, personal fees from ZoomRx, personal fees from NeuCore Bio, personal fees from HAB Central, personal fees from M3 Global Research, personal fees from GLG, personal fees from Tegus Inc., and personal fees from Doximity outside the submitted work.

D.J. Zabransky had full access to all the data in the study and takes responsibility for the integrity of the data, the accuracy of the data analysis and reporting, and the responsible oversight and use of generative AI.

## Data and code availability statement

Source data and custom analysis code are planned for deposit in Zenodo. Mouse CD8+ T-cell RNA-sequencing data generated for this study are planned for deposit in the NCBI Gene Expression Omnibus (GEO).

Publicly available datasets analyzed in this study were obtained from the NCI Genomic Data Commons (TCGA-PAAD; https://portal.gdc.cancer.gov/projects/TCGA-PAAD); Zenodo, including the CPTAC pancreatic cancer dataset (https://doi.org/10.5281/zenodo.8394329) and Peng/BESCA single-cell RNA-sequencing dataset (https://doi.org/10.5281/zenodo.3969339); GEO (GSE155698; https://www.ncbi.nlm.nih.gov/geo/query/acc.cgi?acc=GSE155698); and the Human Protein Atlas (https://www.proteinatlas.org/ENSG00000130513-GDF15 and https://www.proteinatlas.org/humanproteome/blood/Pancreatic%2Bcancer). Common-reannotation cell counts and associated clinical metadata for the Peng and Steele cohorts were obtained from the PancrImmune repository (https://github.com/rbr1/PancrImmune_PDAC_paper/tree/91379209e5b858e4d0f8b202406d03b2e677006a) and the supplementary data accompanying Sivakumar et al. (25).

Additional individual-level clinical data from the trial NCT02451982 analyzed in this study are not publicly available because of institutional patient privacy requirements but are available upon reasonable request from the corresponding author of the original study, subject to applicable institutional approvals (22).

