## Supplementary Methods, Figures S1-S14 and Tables S1-S2 for "Targeting Aging-Associated GDF-15 Enhances Antitumor Immunity in Pancreatic Cancer"

#### Vaccine and ELISpot peptides

Peptides were synthesized by Peptide 2.0. Six mutant KRAS peptides constituted the mouse mutant (m)KRAS vaccine. OVA was used only as an ELISpot stimulation control. Sequences are listed from the N terminus to the C terminus.

KRAS G12A: YKLVVVGAAGVGKSALTIQLI
KRAS G12C: YKLVVVGACGVGKSALTIQLI
KRAS G12D: YKLVVVGADGVGKSALTIQLI
KRAS G12R: YKLVVVGARGVGKSALTIQLI
KRAS G12V: YKLVVVGAVGVGKSALTIQLI
KRAS G13D: YKLVVVGAGDVGKSALTIQLI
OVA: GLEQLESIINFEKLTEWTSS

#### ELISpot assay

Filter plates (MilliporeSigma, MSHAS4B10) were coated with 100 µL/well anti-mouse IFN-γ capture antibody (clone AN18; Mabtech, 3321-3-1000), diluted 1:100 in PBS, overnight at 4°C. Plates were washed three times with PBS and blocked with the supplemented RPMI medium for at least 2 hours at 37°C. Following the splenocyte stimulation period, plates were washed six times with PBS containing 0.05% Tween-20 (MilliporeSigma, P1379-500ML; PBST) and incubated with 100 µL/well biotinylated anti-mouse IFN-γ detection antibody (clone R4-6A2; Mabtech, 3321-6-1000), diluted 1:1,000 in PBS, for 2 hours at room temperature.

Vectastain ABC-HRP reagents A and B (Vector Laboratories, PK-4000) were each diluted 1:100 in PBS and incubated together for 30 minutes before use. Plates were washed six times with PBST, incubated with 100 µL/well prepared ABC-HRP reagent for 1 hour at room temperature, and washed three times each with PBST and PBS. AEC substrate (Vector Laboratories, SK-4200) was prepared according to the supplied protocol and added at 100 µL/well for 15 minutes. Plates were washed six times with deionized water and dried overnight at room temperature with the plastic bottoms removed. Spots were quantified by the Johns Hopkins immune-monitoring core. Wells designated too numerous to count (TNTC) were assigned a value of 450 spots.

#### Tissue dissociation and peripheral blood processing

For the collagenase/dispase-based method, tissue was minced with sterile scalpels and transferred to digestion medium consisting of Advanced DMEM/F12 (Thermo Fisher Scientific, 12634010) supplemented with Primocin (InvivoGen, ant-pm-1; 1x final concentration), HEPES (10 mM; Life Technologies, 15630080) and GlutaMAX (1x; 35050061), collagenase II (5 mg/mL; Thermo Fisher Scientific, 17101015), dispase (1.25 mg/mL; Thermo Fisher Scientific, 17105041), and fetal bovine serum (2.5%). Samples were incubated with agitation at 37°C, with digestion assessed after 2 hours. Digestion was stopped by cooling on ice for 10 minutes. Cells were pelleted, washed in basal medium and passed sequentially through 100-µm and 70-µm cell strainers.

Tumor-enriched and non-tumor-enriched fractions were separated by sequential centrifugation. The non-tumor-enriched fraction was retained for CyTOF analysis.

Approximately 100 µL of peripheral blood was collected by tail bleeding into tubes containing EDTA (Thermo Fisher Scientific, 15575020). Red blood cells were lysed by adding 10 volumes of ammonium-chloride-potassium (ACK) Lysing Buffer (Quality Biological, 118-156-101) and incubating on ice for 10 minutes. Lysis was quenched with PBS containing 5% fetal bovine serum, and cells were pelleted by centrifugation. Cells were resuspended in 500 µL ACK lysis buffer and incubated on ice for a further 10 minutes. Lysis was again quenched with PBS containing 5% fetal bovine serum. Following centrifugation, cells were resuspended in 100 µL PBS containing 5% fetal bovine serum for staining.

#### Clinical trial serum and PBMC sample processing

Blood collection and processing followed the GVAX-based immunotherapy trial protocol (NCT02451982). Serum was collected in serum separator tubes (BD Vacutainer, 367986), allowed to clot for 20 minutes, and centrifuged at 2,500 rpm for 20 minutes at room temperature. Serum was aliquoted and stored at −80°C.

Peripheral blood mononuclear cells (PBMCs) were isolated from heparinized blood by Ficoll density-gradient centrifugation using Leucosep tubes or using cell preparation tubes (BD Vacutainer CPT, 362753). Cells were washed with PBS, counted, and resuspended in cryopreservation medium at $1 \text{ x } 10^7$ cells/mL. Cells were aliquoted into cryovials and placed in a controlled-rate freezing container at −80°C for at least 16 hours before subsequent transfer to vapor-phase liquid nitrogen for long-term storage.

Disease-free survival in the GVAX-based immunotherapy cohort was measured from first dose of study drug to documented recurrence or, in patients without documented progression, death within three months of the last imaging assessment. Patients without a disease-free survival event were censored at their last imaging assessment.

#### Human serum GDF-15 ELISA

Assay runs were calibrated separately using unweighted four-parameter logistic curves fitted to mean standard readings, including the zero standard, with all four parameters estimated freely. Interpolated concentrations were multiplied by four for sample dilution. Paired analyses included patients with measurements at both time points.

Within-patient percentage change was 100x(D14-D0)/D0, and $\log_2$ fold change in GDF-15 was log2(D14/D0). Serum-derived changes and downstream association models used the concentrations derived from four-parameter logistic curves. The paired comparison included 42 patients, and age correlations included 42 patients.

#### RNA sequencing processing and analysis

Reads were aligned to the mouse mm39 reference genome using HISAT2 version 2.2.1 (1) (RRID:SCR_015530) and quantified using featureCounts version 2.0.6 (2) (RRID:SCR_012919), as documented by the sequencing provider, Novogene.

Gene counts were rounded to integers and analyzed using DESeq2 (3) (RRID:SCR_015687). DESeq2 used median-ratio normalization, parametric dispersion estimation and independent filtering with alpha=0.05; gene-level significance was assessed using BH-adjusted two-sided Wald tests. For enrichment, genes were ranked by finite Wald statistics without selection on gene-level adjusted P values.

Enrichment used fgseaMultilevel from the fgsea package (4) (RRID:SCR_020938) with minSize=10, maxSize=500 and eps=0. Gene sets were obtained from MSigDB 2026.1.Hs through msigdbr version 26.1.0 (RRID:SCR_022870; Dolgalev, package citation: https://igordot.github.io/msigdbr/) with species set to Mus musculus, representing human collections mapped to mouse symbols. BH correction was applied separately across all 50 Hallmark sets and across 13 selected T-cell/immune programs. The main panels displayed the eight Hallmark sets with the smallest collection-wide FDR and the nine selected-family programs meeting $FDR < 0.05$. Positive normalized enrichment scores indicate enrichment with anti-GDF-15. The 13 selected T-cell/immune program memberships are provided in Supplementary Table S2; complete gene-set definitions and results are retained in the source data.

Descriptive RNA-seq PCA used DESeq2 variance-stabilizing transformation with blind=TRUE and the 500 genes with highest across-sample variance, centered without unit-variance scaling. All ten samples were retained. Analyses used R 4.5.1, DESeq2 1.48.2 and fgsea 1.34.2.

#### IMC staining, acquisition, and image processing

Sections were deparaffinized in xylene for 20 minutes and rehydrated through 100%, 95%, 80%, and 70% ethanol for 5 minutes each. Antigen retrieval was performed in Cell Conditioning Solution CC1 (Roche, 5279801001) at 105°C for 1 hour, followed by cooling at room temperature for 10 minutes. Sections were washed in Maxpar PBS (Standard BioTools, 201058), blocked with 3% BSA in Maxpar PBS for 45 minutes at room temperature, and incubated with the antibody cocktail overnight at 4°C. Antibody clones, metal labels, suppliers, and dilutions are provided in **Supplementary Table S1**. Sections were washed in 0.02% Triton X-100 in Maxpar PBS for 16 minutes and then in Maxpar PBS for 16 minutes. Nuclei were stained with Cell-ID Intercalator-Ir (Standard BioTools, 201192B; 1:400) for 30 minutes at room temperature. Following counterstaining, sections were washed in Maxpar water for 5 minutes and air-dried before acquisition using a Hyperion Imaging System (Standard BioTools) at a pixel size of 1 x 1 µm.

Cell segmentation was performed using Mesmer within DeepCell (5), implemented through the steinbock pipeline (6). Segmentation masks were imported into histoCAT to export single-cell data (7). Processing and clustering analyses were performed in R version 4.4.3, with FlowSOM used for unsupervised clustering (8).

#### Imaging mass cytometry analyses

##### Age comparisons

CD8+ T-cells comprised Tc_I, Tc_II, and Tc_III. Young-versus-aged quantitative analyses included three independent experiments with the cell line models indicated in the figure legends and results. Representative young/aged images were obtained from a separate cohort. The annotated CD4+ compartment comprised Th and Treg clusters. For each mouse, the Treg fraction was calculated as Treg counts divided by the sum of Th and Treg counts. CD8+, CD4+, and DC fractions among all annotated cells were calculated from combined counts across the mouse’s regions of interest (ROIs). TAM fractions among all annotated cells and within the TAM compartment were calculated per ROI and averaged within mouse.

For each ROI, the median distance from each source-cell population to its nearest CD8+ T-cell was calculated, along with the mean number of CD8+ T-cells within 100 µm for tumor and Ki67+ tumor cells. ROI summaries were averaged within each mouse. Distances were undefined when source or target cells were absent. Neighborhood counts were undefined when source cells were absent, and valid zero counts were retained. For each endpoint, a linear model was fitted to the mouse-level proportions, distances, or mean neighbor counts before normalization, with age group and experiment as fixed effects. Reported P values are nominal and two-sided and test the age coefficient. For relative plots, mouse-level values were divided by the corresponding experiment’s young-group mean. Figure 1F shows age-group means within each experiment.

##### GDF-15 neutralization comparisons

Single-agent GDF-15 neutralization analyses included four mice per arm and one region per mouse. CD8 abundance was compared using a mouse-level Welch t test without young-reference normalization. Spatial distributions were also displayed after pooling tumor or Ki67-positive tumor source cells within each treatment arm. Nearest-target distributions were compared using two-sided Fisher exact tests of treatment by distance at/below versus above the median. Neighborhood counts were compared using two-sided Welch t tests of means, with distributions summarized by medians and interquartile ranges.

##### Vaccination and checkpoint blockade combination comparisons

For the IMC data representing experiments of vaccination/checkpoint-blockade and GDF-15 neutralization, IMC analyses included four mice per treatment group. When multiple regions of interest (ROIs) were analyzed from the same mouse, measurements were averaged within that mouse. Abundance percentages were calculated from combined cell counts across that mouse’s ROIs. CD8+ T-cell analyses combined Tc_I, Tc_II, and Tc_III; macrophage analyses combined TAM_I/TAM_II or TAM_III/TAM_IV, as indicated. Cell marker comparisons used one mean expression value per mouse and two-sided Welch’s t tests, with nominal P values.

Principal component analyses used mouse-level mean marker expression standardized across the mice included in each comparison. CD8+ T-cell analyses used CD44, OX40, TCF1, pSTAT3, GZMB, Ki67, PD-1, and TOX. The GDF-15 addition comparison within vaccination plus checkpoint blockade used an exact group-centroid-distance test in the full standardized eight-marker space, enumerating all 70 assignments of four mice per group.

#### Mass cytometry processing and analysis

##### Antibody preparation

Antibody clones, metal isotopes, suppliers, catalog numbers, RRIDs, and staining dilutions are provided in Supplementary Table S1. When metal-conjugated antibodies were not commercially available, purified carrier-free antibodies were conjugated using Maxpar antibody labeling kits according to the manufacturer’s protocol. Antibodies were buffer-exchanged using 50-kDa ultrafiltration columns, partially reduced, and conjugated to isotope-loaded polymers. Antibody recovery was measured by NanoDrop spectrophotometry, and conjugated antibodies were resuspended in stabilization buffer containing sodium azide until use.

##### Mouse tumor sample preparation

Tumors from aged KPC tumor-bearing mice treated with anti-GDF-15 or control antibody were dissociated using the collagenase II/dispase and tumor/non-tumor fractionation workflow described above. The non-tumor-enriched fraction was retained, and $2 \times 10^6$ cells per sample were provided for CyTOF staining.

##### Human PBMC preparation

Cryopreserved PBMC samples from the GVAX-based immunotherapy trial were retrieved from liquid nitrogen storage and thawed into prewarmed RPMI 1640 containing 10% fetal bovine serum and 1% penicillin–streptomycin. Warm medium was added slowly to each cryovial before transfer to a 15-mL conical tube. Cells were gradually diluted in complete RPMI supplemented with Benzonase to reduce extracellular DNA and cell clumping. Cells were centrifuged, washed to remove residual freezing medium and Benzonase, resuspended in complete RPMI, and counted by trypan blue exclusion.

##### CyTOF staining

Cells were labeled with Cell-ID Cisplatin (Standard BioTools) at the manufacturer-recommended concentration for 2.5 minutes at room temperature (9). Labeling was quenched with serum-containing medium, and cells were washed twice in Maxpar Cell Staining Buffer. Where barcoding was used, mouse samples were labeled with metal-conjugated anti-mouse CD45 antibodies and human PBMC samples with metal-conjugated anti-human CD45 antibodies (Standard BioTools), then washed and pooled into staining batches. CD45-based live-cell barcoding of human PBMCs has been described previously (10).

Fc receptors were blocked for 10 minutes at room temperature. Human PBMCs were blocked using Human BD Fc Block (BD Biosciences, 564220). Surface antibodies were applied for 30 minutes at room temperature in Maxpar Cell Staining Buffer. Cells were then fixed and permeabilized using the eBioscience Fixation/Permeabilization kit, washed in permeabilization buffer, and incubated with the intracellular antibody cocktail for 30 minutes at room temperature. In the mouse panel, CTLA-4 antibody was applied at both the surface and intracellular staining steps, using the respective dilutions listed in Supplementary Table S1.

Following staining, cells were fixed in freshly prepared 1.6% paraformaldehyde in Maxpar PBS and labeled with Cell-ID Intercalator-Ir diluted 1:500 in fixation/permeabilization buffer for 30 minutes at room temperature. Cells were washed and stored at 4°C for no longer than one week before acquisition.

#### Acquisition and preprocessing

Immediately before acquisition, cells were washed and resuspended in Maxpar Cell Acquisition Solution containing EQ Four Element Calibration Beads. Samples were acquired on a Helios mass cytometer (Standard BioTools).

Raw FCS files were normalized to EQ bead standards, randomized, and processed to remove bead events using CyTOF software version 7.1 (Standard BioTools). Bead-based normalization has been described previously (11). Singlets were identified in FlowJo version 10 using event length and DNA intercalator intensity, and dead cells were excluded based on high cisplatin signal. For CD45-barcoded samples, debarcoding used positive and negative gates for each barcode combination. Individual live-singlet sample files were exported for downstream analysis. Upstream CyTOF computational processing was performed in R version 4.2.3. Subsequent statistical analyses used R version 4.5.1, as detailed below.

#### Mouse tumor mass cytometry

Mouse tumors were processed by the collagenase II/dispase and tumor/non-tumor fractionation workflow in Supplementary Methods. The non-tumor-enriched fraction was analyzed.

Combined CD8+ T-cell abundance was calculated as 100 x (Tc + Tc_PD1hi counts)/(total exported cluster counts − Multiplet counts) and expressed as a percentage of analyzed cells. Multiplet-labeled events were excluded from the denominator; nonimmune (NI) and unassigned (UA) categories were retained. Within-treatment-arm associations with tumor weight used two-sided Spearman correlations with asymptotic t inference ($n = 9$ mice per arm).

Multivariate phenotype analysis used mouse-level median marker intensities in the Tc population. Markers were standardized across mice, and invariant markers were excluded, leaving 14 markers for PCA. Treatment separation was evaluated using an exact PERMANOVA on Euclidean distances in the full standardized marker space, enumerating all 48,620 allocations of nine mice to each arm.

Effector differentiation scores were calculated as [z(EOMES)+z(KLRG1)+z(CD44)-z(CD62L)]/4. Each marker median was standardized across all 18 mice using population standard deviation, separately within Tc and Tc_PD1hi. Groups were compared using two-sided unpaired Welch t tests with nominal P values.

#### Human PBMC mass cytometry

The original clustering dataset contained 117 FCS files from 59 patients and 12,798,878 retained events. Antibody intensities were arcsinh-transformed with a cofactor of 5. FlowSOM (8) (RRID:SCR_016899) used all 36 transformed markers without scaling to generate 100 self-organizing map nodes. ConsensusClusterPlus (12) (RRID:SCR_016954) hierarchical metaclustering used Euclidean distance, average linkage, 100 repetitions, pItem=0.9 and pFeature=1. The 40 metaclusters were assigned to 22 cell phenotypes based on marker expression. All 36 markers contributed to clustering, including markers subsequently analyzed as endpoints.

The descriptive analyses included 115 samples from 58 patients with PDAC across all trial arms, comprising 12,544,912 retained events. Heatmaps displayed cell-weighted mean arcsinh-transformed marker expression for each of the 22 cell phenotypes across the retained samples, with each marker scaled from 0 to 1 across phenotypes. The original UMAP embedding was generated using uwot version 0.2.4 (13), with scaled marker expression, Euclidean distance, 15 neighbors and min_dist=0.20. The updated visualization retained the original coordinates and population assignments for 500 cells per retained sample (57,500 cells total). Downstream paired analyses were restricted to GVAX-containing trial arms A-C, comprising 41 participants.

Population counts and mean transformed marker expression were summarized within each sample. Merged-population expression used cell-count-weighted means. Population abundance was transformed to log odds as $\ln[(n + 0.5)/(N - n + 0.5)]$, where $n$ is the population cell count and $N$ is the total analyzed cell count for that sample. The 0.5-cell correction ensured finite values for zero counts. Within-patient changes were calculated as D14 minus D0. Paired D14-D0 changes were assessed by paired t tests. Sensitivity analyses used Wilcoxon signed-rank tests.

Within each DC-like compartment, mean HLA-DR, CD86, PD-L1 and ARG1 expression was standardized using the mean and sample standard deviation across 108 samples from 54 patients with paired samples before restriction to arms A-C. Competence was [z(HLA-DR)+z(CD86)]/2 and net competence was [z(HLA-DR)+z(CD86)-z(PD-L1)-z(ARG1)]/4.

GDF-15 association models used log2 serum concentrations and linear regression with HC3 heteroskedasticity-robust covariance, two-sided t tests and residual degrees of freedom. Baseline models adjusted for age, trial arm and acquisition batch. D14 endpoint models additionally included the matching baseline immune endpoint; models using log2(D14/D0 GDF-15) also included baseline log2 GDF-15. The displayed DC competence association used this baseline-conditioned D14 model. The displayed baseline CD28 association used mean transformed expression in Ki67-hi CD45RA-positive CD8 cells, with age, arm and batch adjustment, and was selected following exploratory marker screening. These association analyses used R 4.5.1 with sandwich 3.1-1 (14,15) and lmtest 0.9-40 (16).

Global associations of baseline serum GDF-15 or its $\log_2$ fold change with standardized D14–D0 changes in T-cell abundance, functional-marker profiles, or both were assessed using Freedman–Lane permutation tests with 9,999 permutations. Models adjusted for age, trial arm, and acquisition batch; fold-change models additionally adjusted for baseline $\log_2$ GDF-15. Effect sizes were summarized as partial $R^2$, and permutation P values were reported as nominal.

#### Public dataset processing and analysis

##### Recovered T-cell composition in patient-derived pancreatic cancer tumor samples

Patient-level analyses of recovered immune-cell composition included 24 Peng (17) and 11 Steele (18) pancreatic ductal adenocarcinoma (PDAC) samples, using published common-reannotation cell counts and clinical metadata from Sivakumar et al. (19). Total classified-cell counts were calculated by summing the broad annotation categories without adding their nested subcategories. Total T-cell counts excluded natural killer cells. CD8 T-cell counts comprised seven source-defined states: CM Activated, EM, EM Activated, EMRA, Exhausted, Naive and Senescent. T-cell/all-cell, CD8/all-cell and CD8/T-cell fractions were calculated using matching patient-level numerators and denominators. Each patient contributed one independent observation.

Cohort-adjusted partial Spearman correlations were evaluated using two-sided approximate t tests. Benjamini-Hochberg (BH) correction was applied across the three pooled cell-fraction tests. Within-cohort Spearman analyses used two-sided t tests with n-2 degrees of freedom. Plotted pooled linear trends were descriptive and distinct from the cohort-adjusted rank tests.

##### Peng et al. single-cell expression and T-cell programs

Expression analyses used the deposited Peng/BESCA integer-count matrix and supplied cell annotations, comprising 41,986 tumor-sample cells from 24 donors. All deposited tumor-sample cells were retained for donor-level expression and abundance summaries. *GDF15* expression in each cell was calculated as log1p(10,000 x *GDF15* UMI/total cell UMI) and averaged across all deposited tumor-sample cells from each donor and represents whole-sample expression. *GDF15* positivity was defined as at least one detected GDF15 UMI. RNA-defined CD8 T cells were cells bearing the supplied T-cell annotation with at least one detected *CD8A* or *CD8B* UMI. Matching cell populations were used for fraction numerators and denominators.

Unadjusted donor-level associations were evaluated using two-sided Spearman correlations with asymptotic inference. Age-adjusted associations between *GDF15* and CD8 fractions were estimated using linear regression with continuous age and *GDF15* expression.

T-cell program analyses used summed integer UMI counts within each donor’s T-cell compartment. Pseudobulk expression was converted to log2 counts per million using edgeR version 4.6.3 (20) (RRID:SCR_012802), with a prior count of 0.5. Expression was standardized gene-wise across available donors before eligibility filtering, and program scores were calculated as the mean gene z-score. Donors contributing at least 10 annotated T cells were eligible, yielding 22 donors for the pan-T-cell analyses. Program scores, continuous whole-sample GDF15 expression, and age were each standardized to mean zero and sample standard deviation one within the eligible cohort. Age-adjusted ordinary least-squares models estimated the change in program score, in standard-deviation units, per standard-deviation increase in GDF15 expression; P values were obtained from two-sided coefficient t tests. The nine-program analysis was exploratory. BH correction was applied across the nine programs separately within each model and cell compartment. Gene-set memberships and references are provided in Supplementary Table S2.

#### Clinical Proteomic Tumor Analysis Consortium (CPTAC) RNA and protein analyses

Transcriptomic, proteomic, and clinical data for pancreatic cancer were obtained from the Clinical Proteomic Tumor Analysis Consortium (CPTAC) (21,22). Among 83 patients with matched tumor GDF15 RNA and GDF-15 protein measurements, 82 with recorded ductal adenocarcinoma histology were included; one patient with recorded undifferentiated carcinoma was excluded. RNA was represented as log2(x+1) upper-quartile-normalized RSEM expression and protein as normalized log2 reference intensity. RNA-protein association was evaluated using two-sided Spearman correlation.

#### The Cancer Genome Atlas (TCGA) cohort analyses

One primary-tumor RNA result per patient was selected from 178 patients with available TCGA data. Eligibility followed the published specimen-level curation of Nicolle et al. (23), excluding 28 specimens for diagnostic, specimen or treatment-related reasons and yielding 150 PDAC cases. Cohort selection did not use *GDF15* expression or immune outcomes. Two patients lacked pathologic stage, leaving 148 complete cases for models adjusted for age, sex and categorical stage I-IV.

*GDF15* expression was calculated from GDC STAR unstranded counts using edgeR trimmed mean of M-values (TMM) normalization and log2 counts per million.

Gene-wise associations with continuous *GDF15* were estimated using limma-voom (24,25) (limma RRID:SCR_010943). GDF15 expression and age were standardized in the 150-patient cohort before complete-case restriction. Low-expression features were removed using edgeR filterByExpr with the corresponding model design; retained counts were TMM-normalized and transformed using voom. Models were fitted with limma and robust empirical Bayes moderation. For median-split sensitivity analyses, patients were classified below versus at or above the cohort median *GDF15* expression, producing groups of 75; the split was determined without reference to outcomes. Group-only differential-expression analyses applied BH correction across all 21,017 retained Ensembl features.

Preranked enrichment used moderated t statistics for GDF15. Nonfinite statistics, missing symbols and GDF15 itself were excluded. Ten immune-related programs were evaluated: CD8 markers, CTL markers, cytolytic activity, IFN-γ, inflamed, dysfunction, exclusion, T-cell inflamed, resistance up and resistance down. Exact memberships followed the archived source definitions, including the 12-gene Spranger inflamed set and the specified Ayers, Rooney, Jiang and Jerby-Arnon sets. Gene memberships were intersected with the ranked universe without general alias remapping. Gene-set memberships and references are provided in Supplementary Table S2.

Enrichment used fgsea’s multilevel algorithm with minSize=2, maxSize=5,000, eps=0, standard scoring and gseaParam=1. BH correction covered the ten programs separately within each model. Sensitivity models included the median split, continuous unadjusted *GDF15* and age-adjusted *GDF15*; the fully adjusted model included age, sex and stage. Positive normalized enrichment scores indicate enrichment among genes positively associated with *GDF15*. Analyses were performed using R 4.5.1, edgeR 4.6.3, limma 3.64.3 and fgsea 1.34.2.

Survival analyses used the survival package version 3.8-6 in R 4.5.1. Overall survival used the adopted TCGA Clinical Data Resource (TCGA-CDR) endpoints (26), measured from diagnosis to death from any cause, with survivors censored at last contact. Eligible cases required positive follow-up and a valid event indicator, yielding 149 patients. Median-split assignments remained fixed from the original 150-patient expression cohort. Kaplan-Meier curves and two-sided log-rank tests compared the groups. Continuous *GDF15* associations were estimated by Cox proportional-hazards regression using Efron handling of ties, with *GDF15* standardized to the mean and sample standard deviation of the original 150-patient cohort. Models were unadjusted, age-adjusted, or adjusted for age, sex, and categorical stage. The first two models included 149 patients and the full model included 147; all included 82 deaths. Hazard ratios and 95% Wald confidence intervals were reported per standard deviation, with nominal two-sided Wald P values.

#### Human Protein Atlas (HPA) analyses

HPA pancreatic-cancer blood protein comparisons used archived protein-level summary statistics for pancreatic cancer versus healthy participants and versus other cancers. The exports contained log fold changes and adjusted P values for 1,162 proteins and were accessed on September 9, 2025. The supplied log fold changes and adjusted P values were used directly to generate volcano plots; differential-abundance tests were not recalculated from participant-level data.

#### GFRAL and CD48 candidate receptor expression

*CD48* expression was summarized across the deposited Peng cell-type annotations using mean log1p-normalized abundance and the fraction of cells with at least one detected transcript. *GFRAL* was absent from the deposited Peng gene matrix and was treated as unavailable rather than as zero expression. *GFRAL* expression in the 150 curated TCGA tumors was summarized descriptively from GDC STAR transcript-per-million values.

#### Artificial Intelligence (AI)-assisted computational workflows

OpenAI’s ChatGPT and Codex tools were used to assist with developing and revising analysis scripts, troubleshooting code, preparing data visualizations, creating a schematic graphic, and checking consistency among source data, statistical outputs, and reported results. Analyses were executed using the software and statistical procedures specified in the relevant **Methods** and **Supplementary Methods** sections. Verification included comparison with source records and independent recalculation of results. The authors reviewed the analysis methods and outputs and are responsible for analytical decisions, interpretation, and reporting.

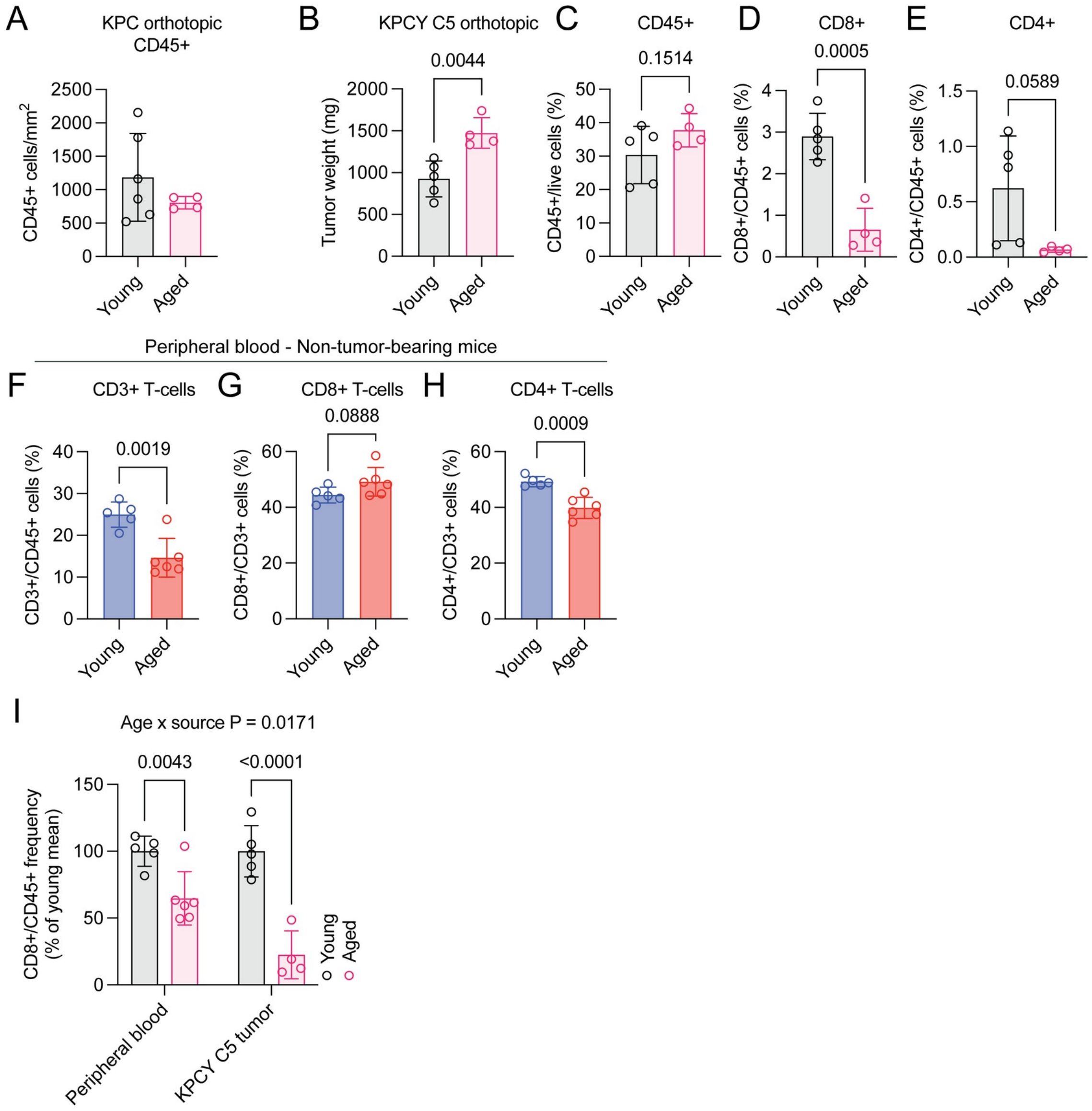


Supplementary Figure S1

**Supplementary Figure S1. Tumor growth and immune cell populations in young and aged mice.**

**(A)** Quantification of CD45+ cell density in viable orthotopic KPC tumors from young and aged female C57BL/6 mice (n = 6 young and 4 aged mice).

**(B)** Tumor weights 21 days after orthotopic injection of KPCY C5 cells in young (8-week-old) and aged (18-month-old) female C57BL/6 mice (**n** = 5 young and 4 aged).

**(C-E)** Flow-cytometric analysis of tumors from the mice shown in B: **(C)** CD45+ cells as a percentage of live cells, **(D)** CD8+ and **(E)** CD4+ cells as percentages of CD45+ cells (n = 5 young and 4 aged for C-E).

**(F-H)** Flow-cytometric analysis of peripheral blood from young and aged tumor-free female C57BL/6 mice: **(F)** CD3+ cells as a percentage of CD45+ cells, **(G)** CD8+, and **(H)** CD4+ cells as percentages of CD3+ cells (n = 5 young and 6 aged).

**(I)** Relative CD8+ T-cell frequency among CD45+ cells in peripheral blood from the tumor-free mice shown in **(F-H)** and KPCY C5 tumors from the independent cohort shown in D. Blood CD8+/CD45+ frequencies were calculated for each mouse as (CD3+/CD45+ percentage x CD8+/CD3+ percentage)/100. Each mouse’s CD8+/CD45+ frequency was normalized to its own cohort’s young-group mean and expressed as a percentage. Sample sizes were 5 young and 6 aged mice for blood and 5 young and 4 aged mice for tumors.

Each dot represents one mouse; bars show mean ± SD. Statistical comparisons used (A-H) two-sided unpaired Welch’s t tests and (I) ordinary two-way ANOVA of normalized frequencies with age and specimen source as factors, including their interaction, followed by Fisher’s LSD comparisons between young and aged mice within each source. The age x specimen-source interaction P value is shown in I.

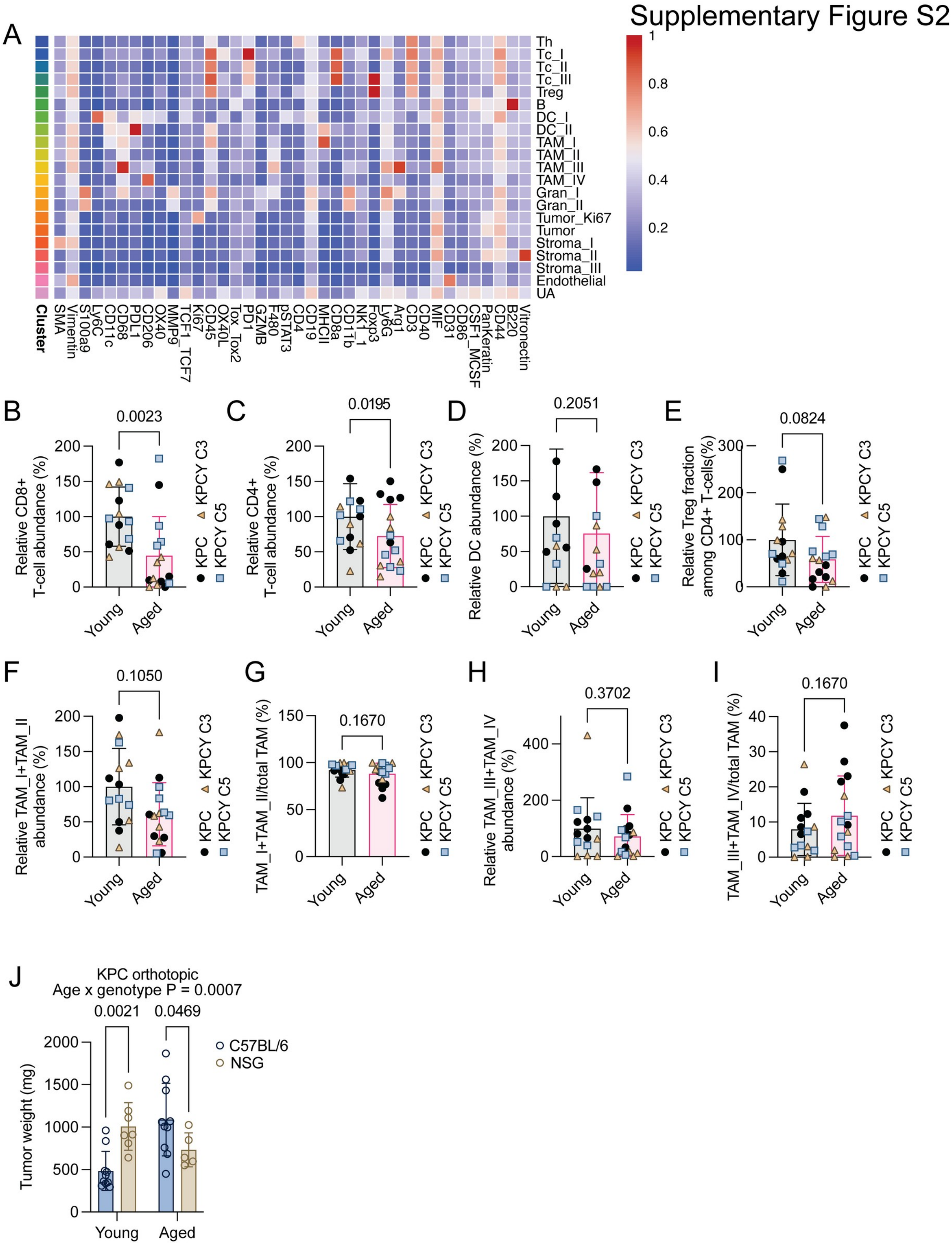


**Supplementary Figure S2. Immune cell composition and orthotopic tumor growth across young and aged hosts.**

**(A)** Marker-expression heatmap across annotated cell populations from the complete imaging mass cytometry (IMC) dataset. Rows represent annotated populations and columns represent markers; heatmap colors indicate relative marker expression on the displayed 0-1 scale. The colored strip identifies the annotated populations; UA, unassigned.

**(B)** Relative CD8+ T-cell abundance in young and aged mice bearing parental KPC, KPCY C3, or KPCY C5 tumors. CD8+ T-cells are comprised of Tc_I, Tc_II, and Tc_III clusters and are expressed as a fraction of all annotated cells, normalized to the young-group mean within each experiment. Symbols identify tumor models. These are the same mice summarized in Figure 1F (14 young and 15 aged).

**(C-D)** Relative (C) CD4+ T-cell and (D) DC abundance, expressed as fractions of all annotated cells and normalized to the young-group mean within each experiment, across KPC, KPCY C3, and KPCY C5 tumors. Each panel includes 14 young and 15 aged mice.

(E) Foxp3+ Tregs as a fraction of annotated CD4+ T-cells, normalized to the young-group mean within each experiment. The annotated CD4+ compartment comprises the Th and Treg clusters.

(F-G) Combined TAM_I and TAM_II populations expressed as (F) their fraction among all annotated cells, normalized to the young-group mean within each experiment, and (G) their percentage of total TAMs.

(H-I) Combined TAM_III and TAM_IV populations expressed as (H) their fraction among all annotated cells, normalized to the young-group mean within each experiment, and (I) their percentage of total TAMs.

(B-I) Analyses included the same KPC, KPCY C3, and KPCY C5 cohorts (14 young and 15 aged mice). Each dot represents one mouse. Symbols identify tumor models, and bars show mean ± SD. P values are two-sided tests of the age coefficient from mouse-level linear models fitted to proportions before normalization, with age group and experiment as fixed effects. Panel B reports the same CD8+ abundance test as Figure 1F. Total TAMs comprise TAM_I through TAM_IV.

**(J) Tumor weights** after orthotopic injection of KPC cells in young (8-week-old) and aged (12-14-month-old) female C57BL/6 or NSG mice (young: n = 10 C57BL/6 and 7 NSG; aged: n = 10 C57BL/6 and 5 NSG).

(J) Each dot represents one mouse, and bars show mean ± SD. Statistical comparisons used ordinary two-way ANOVA with age and genotype as factors, followed by Fisher’s LSD comparisons between strains within each age group, using one family of two comparisons. The age x genotype interaction P value is shown.

Supplementary Figure S3

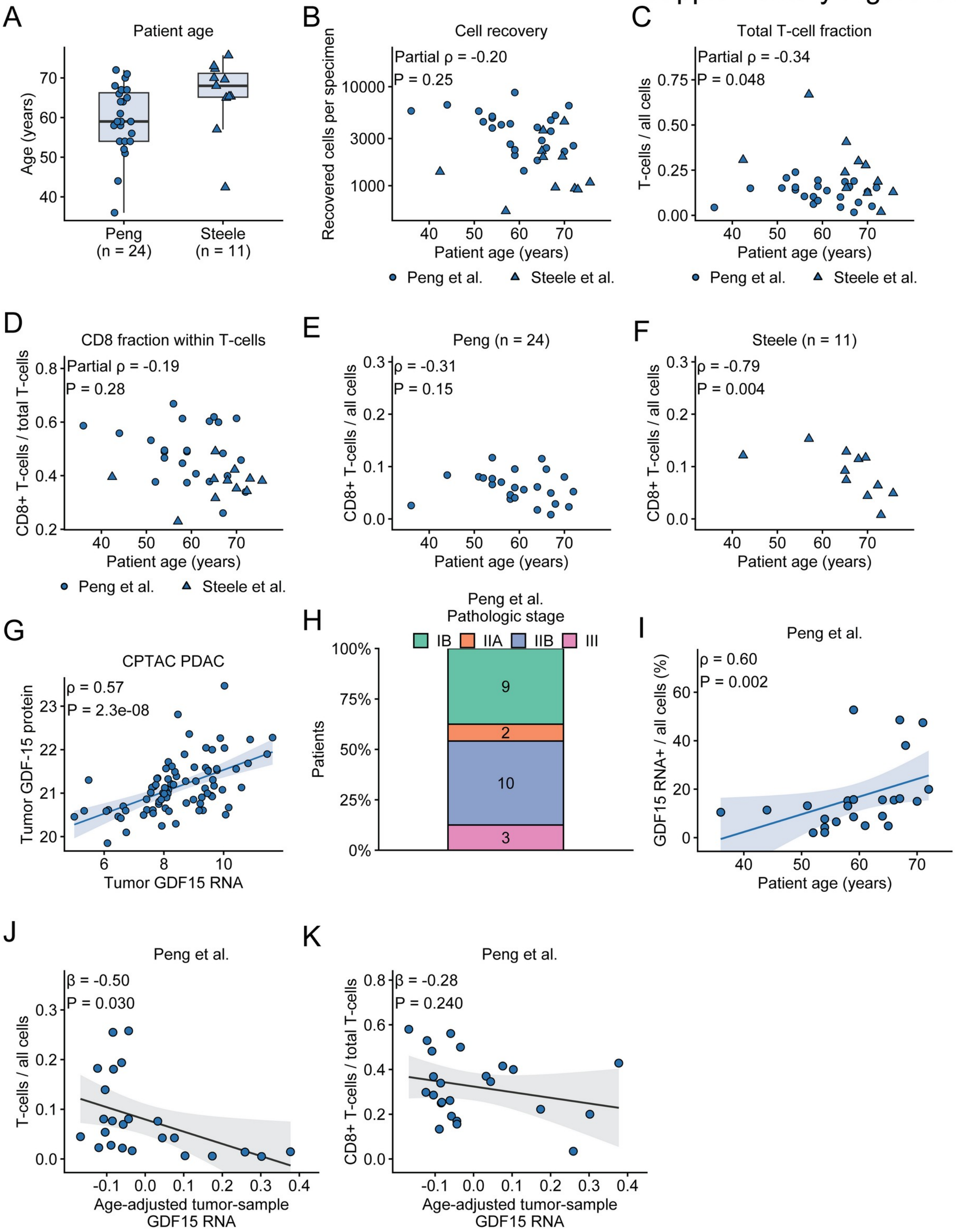


**Supplementary Figure S3. Age, GDF-15 expression, and T-cell abundance in human PDAC.**

**(A)** Patient age distributions by cohort. Boxes indicate the interquartile range, with the median marked; whiskers extend to the most extreme observations within 1.5 times the interquartile range. All individual observations are displayed.

**(B)** Association between patient age and the number of classified cells per specimen.

**(C)** Association between patient age and the fraction of total T-cells among all classified cells.

**(D)** Association between patient age and the fraction of CD8+ T-cells among total T-cells. CD8+ counts comprise seven published CD8 T-cell states; NK cells are excluded from the T-cell denominator.

**(E-F)** Associations between patient age and the fraction of CD8+ T-cells among all classified cells, shown separately for **(E)** Peng (n = 24) and **(F)** Steele (n = 11). Annotations report unadjusted within-cohort Spearman correlations and nominal two-sided t-test P values.

For B-D, annotations report cohort-adjusted partial rank correlations and nominal, two-sided t-test P values. Analyses include the same 24 Peng and 11 Steele patients used in Figure 1P. Circles indicate Peng and triangles indicate Steele; each point represents one patient.

**(G)** Association between tumor *GDF15* RNA expression and GDF-15 protein abundance in CPTAC PDAC (n = 82 patients). RNA values represent $\log_2$-transformed upper-quartile-normalized RSEM expression [$\log_2(x + 1)$]; protein values represent normalized $\log_2$ reference intensity. Each point represents one patient. Two-sided Spearman correlation; line and shading indicate an unadjusted linear fit and its 95% confidence interval.

**(H)** Pathologic stage distribution of the 24 Peng cohort patients used in the Figure 2D and 2F expression analyses. Stacked segments indicate percentages, and numbers indicate patient counts.

**(I)** Association between patient age and the percentage of *GDF15*-positive cells among all deposited tumor-sample cells in the Peng dataset (n = 24 patients). Positivity was defined as at least one detected *GDF15* unique molecular identifier (UMI). Each point represents one patient. The annotation reports Spearman $\rho$ and a nominal two-sided P value calculated using the asymptotic t approximation. The line and shading indicate an unadjusted linear fit and pointwise 95% confidence interval for the mean response.

**(J-K)** Age-adjusted associations between tumor-sample *GDF15* expression and the fraction of total T-cells among all cells **(J)** or the fraction of CD8+ T-cells among total T-cells **(K)** in the Peng dataset (n = 24 patients). *GDF15* expression was calculated as mean log1p-transformed expression across all deposited tumor-sample cells after normalization to 10,000 counts per cell. CD8+ T-cells were defined as annotated T-cells with at least one detected CD8A or CD8B UMI. Each point represents one patient. The x-axes show *GDF15* expression residuals after regression on age; y-axes show observed cell fractions. Annotations report standardized *GDF15* coefficients from joint linear models containing *GDF15* expression and age, with nominal two-sided coefficient t-test P values (21 residual degrees of freedom). Lines and shading indicate fitted associations at mean age and pointwise 95% confidence intervals for the mean response.

P values displayed in I, J, and K are nominal.

### Supplementary Figure S4

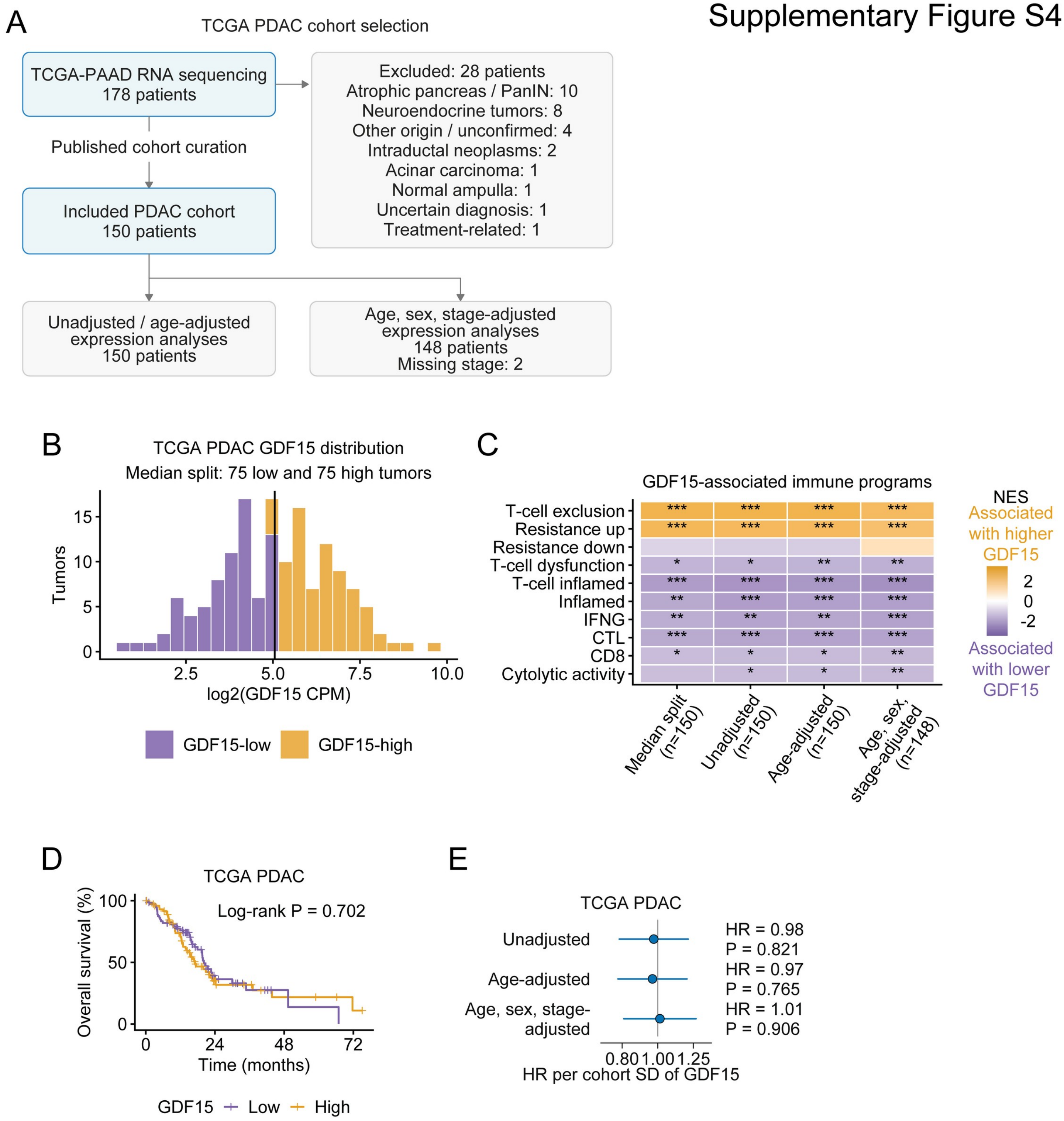



**Supplementary Figure S4. *GDF15*-associated immune programs and survival analyses in TCGA pancreatic ductal adenocarcinoma.**

**(A)** Selection of the TCGA pancreatic ductal adenocarcinoma (PDAC) cohort using published cohort curation. Of 178 patients with primary-tumor RNA-sequencing data, 28 were excluded for the indicated reasons, yielding 150 patients for unadjusted and age-adjusted analyses. Two patients lacked pathologic stage information, leaving 148 for analyses adjusted for age, sex, and stage.

**(B)** Distribution of bulk-tumor *GDF15* expression, shown as trimmed mean of M-values-normalized $\log_2$ counts per million (CPM). The vertical line marks the cohort median, separating *GDF15*-low (purple; n = 75) and *GDF15*-high (orange; n = 75) tumors.

**(C)** Enrichment of the ten programs shown in Figure 2H across median-split (n = 150), continuous unadjusted (n = 150), age-adjusted (n = 150), and age-, sex-, and stage-adjusted (n = 148) analyses of *GDF15* expression. Colors indicate normalized enrichment scores (NES); positive and negative values indicate enrichment among genes positively and inversely associated with *GDF15*, respectively. Preranked enrichment used limma-voom moderated t statistics, with *GDF15* excluded from the ranked genes. Benjamini-Hochberg correction was applied across ten programs separately within each model. *FDR < 0.05; **FDR < 0.01; ***FDR < 0.001.

**(D)** Kaplan-Meier estimates of overall survival using TCGA Pan-Cancer Clinical Data Resource (TCGA-CDR) endpoints and the fixed expression median from B (*GDF15*-low, n = 75; *GDF15*-high, n = 74; 82 deaths overall). One patient with zero recorded follow-up was excluded. Crosses indicate censored observations. The nominal P value was calculated using an unadjusted log-rank test ($\chi^2$ reference distribution, 1 degree of freedom).

**(E)** Associations between continuous *GDF15* expression and overall survival using TCGA-CDR endpoints, estimated by Cox proportional-hazards regression: unadjusted (n = 149), age-adjusted (n = 149), or adjusted for age, sex, and categorical pathologic stage (n = 147). Each model included 82 deaths. Points indicate hazard ratios (HR) per one standard deviation of GDF15 $\log_2$ CPM in the original 150-patient cohort; horizontal bars indicate 95% confidence intervals. The vertical line marks HR = 1. Nominal two-sided P values are from Wald z tests.

### Supplementary Figure S5

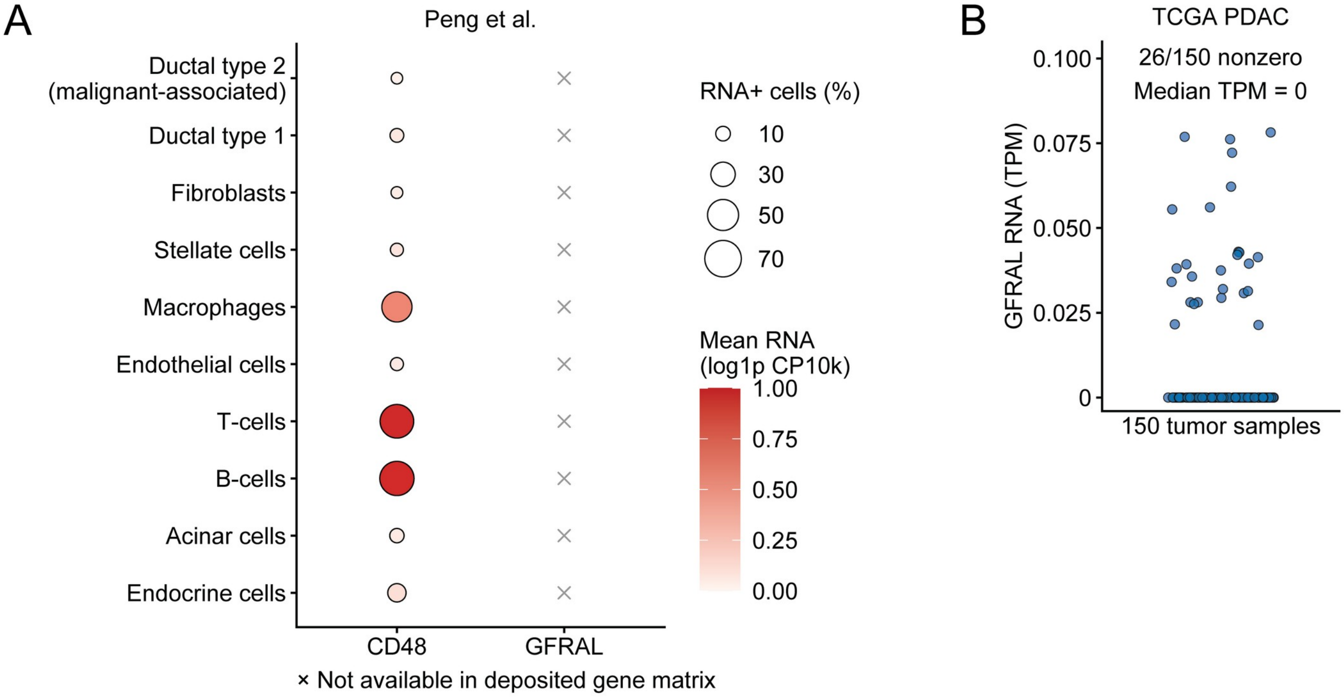


**Supplementary Figure S5. Candidate GDF-15 receptor expression in human PDAC.**

**(A)** *CD48* RNA expression across deposited cell-type annotations in the Peng dataset (41,986 tumor-sample cells from 24 patients). Dot area indicates the percentage of cells with at least one detected gene UMI; color indicates mean log1p-transformed expression after normalization to 10,000 counts per cell, including zeros. Cells are pooled across patients within each cell type. Crosses indicate that GFRAL was unavailable in the deposited gene matrix, rather than zero expression. “Malignant-associated” describes the deposited ductal type 2 group.

**(B)** *GFRAL* RNA abundance in 150 curated TCGA PDAC primary-tumor samples, expressed as transcripts per million (TPM) from the GDC STAR assay. Each point represents one patient.

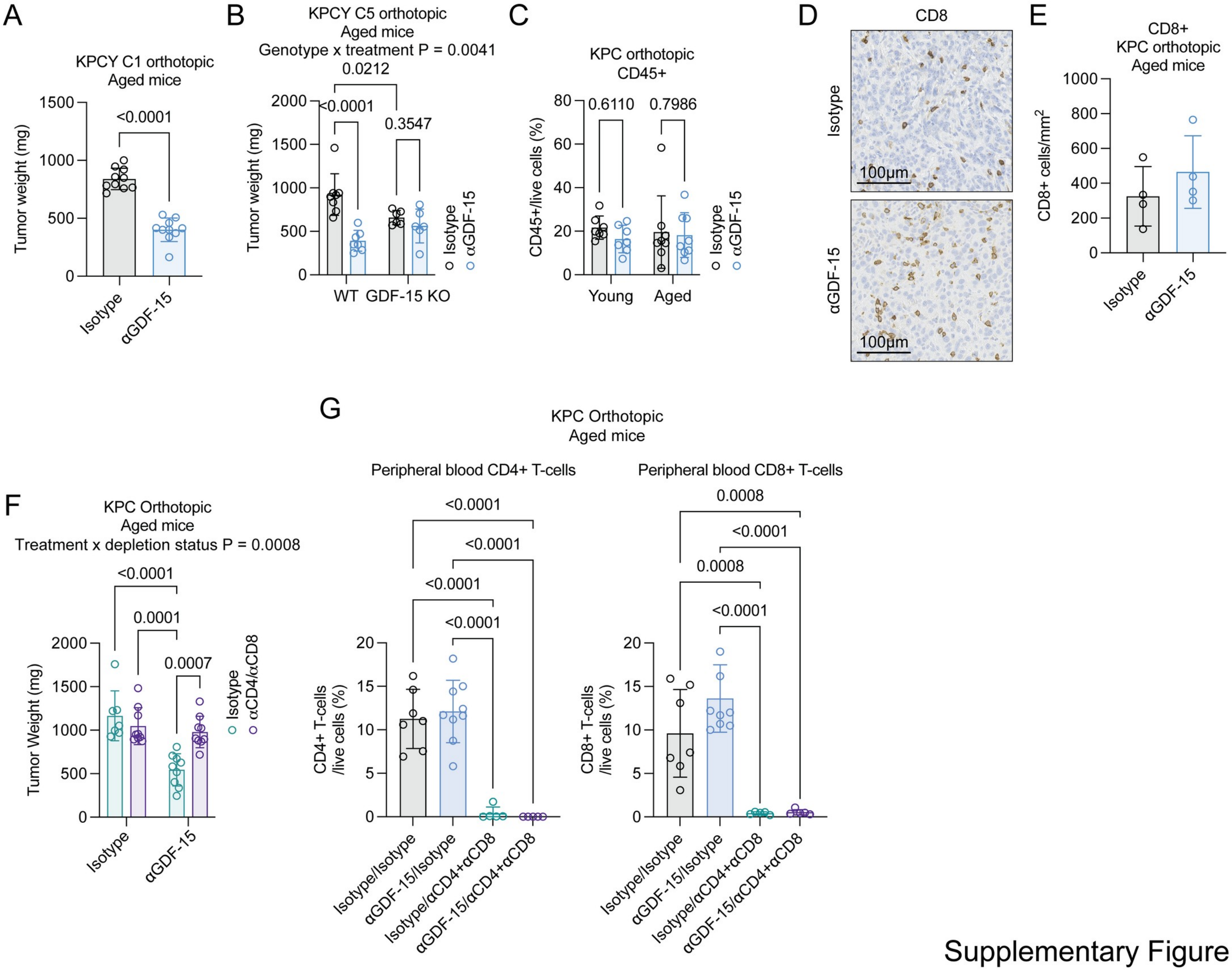


Supplementary Figure S6

**Supplementary Figure S6. GDF-15 neutralization and T-cell depletion in aged mice bearing orthotopic pancreatic tumors.**

**(A)** Tumor weights in aged male C57BL/6 mice (15 months old) bearing orthotopic KPCY C1 tumors. Anti-GDF-15 (10 mg/kg) or mouse IgG control was administered intraperitoneally twice weekly beginning on day 8; tumors were collected on day 23. n = 10 mice/group.

**(B)** Tumor weights in aged female WT and host GDF-15-knockout mice (17-20 months old) bearing orthotopic KPCY C5 tumors. Anti-GDF-15 or mouse IgG1 control was administered intraperitoneally at 10 mg/kg twice weekly beginning on day 7; tumors were collected on day 20. n = 8 WT/isotype, 7 WT/anti-GDF-15, and 6 mice in each knockout group.

**(C)** Flow-cytometric quantification of CD45+ cells as a percentage of live cells in tumors from the experiment shown in Figure 3G-M. n = 7 young/isotype, 7 young/anti-GDF-15, 8 aged/isotype, and 8 aged/anti-GDF-15 mice.

**(D)** Representative CD8 immunohistochemistry and **(E)** quantification of CD8+ cell density in tumors from aged mice in the same experiment. IHC was performed when sufficient tissue was available for both flow cytometry and histology. One section per mouse was analyzed, averaging densities across 7-15 equal-area viable-tumor regions. n = 4 mice/group. Scale bars, 100 µm.

**(F)** Tumor weights in aged female C57BL/6 mice (13-15 months old) bearing orthotopic KPC tumors, treated with anti-GDF-15 or isotype control, with or without combined CD4/CD8 depletion daily starting prior to and until KPC injection. Anti-GDF-15 treatment began on day 6 post injection, with both regimens administered twice weekly thereafter. Antibodies were administered intraperitoneally: anti-GDF-15, 10 mg/kg; anti-CD4 (GK1.5) and anti-CD8 (2.43), 250 µg each/dose. Tumors were collected on day 21. $n = 7$ dual-isotype controls and 9 mice in each other group.

**(G)** Peripheral blood CD4+ and CD8+ T-cell frequencies at harvest from the experiment in F, expressed as percentages of live cells following lymphocyte and singlet gating. $n = 7$ dual-isotype, 9 anti-GDF-15/isotype, 5 isotype/depletion, and 5 anti-GDF-15/depletion mice.

Each point represents one mouse; bars show mean ± SD. Statistical analyses: (A, E) two-sided unpaired Welch’s t tests; (B) ordinary two-way ANOVA with genotype, treatment, and their interaction, followed by Holm-Šídák correction for three selected comparisons; (C) ordinary two-way ANOVA with age, treatment, and their interaction, followed by Holm-Šídák correction for two within-age treatment comparisons; (F) ordinary two-way ANOVA with anti-GDF-15 treatment, depletion, and their interaction, followed by Holm-Šídák correction across all six pairwise comparisons; (G) ordinary one-way ANOVA with Holm-Šídák correction across all six pairwise comparisons separately for CD4 and CD8. Displayed pairwise P values are nominal unless multiplicity-adjusted as noted above.

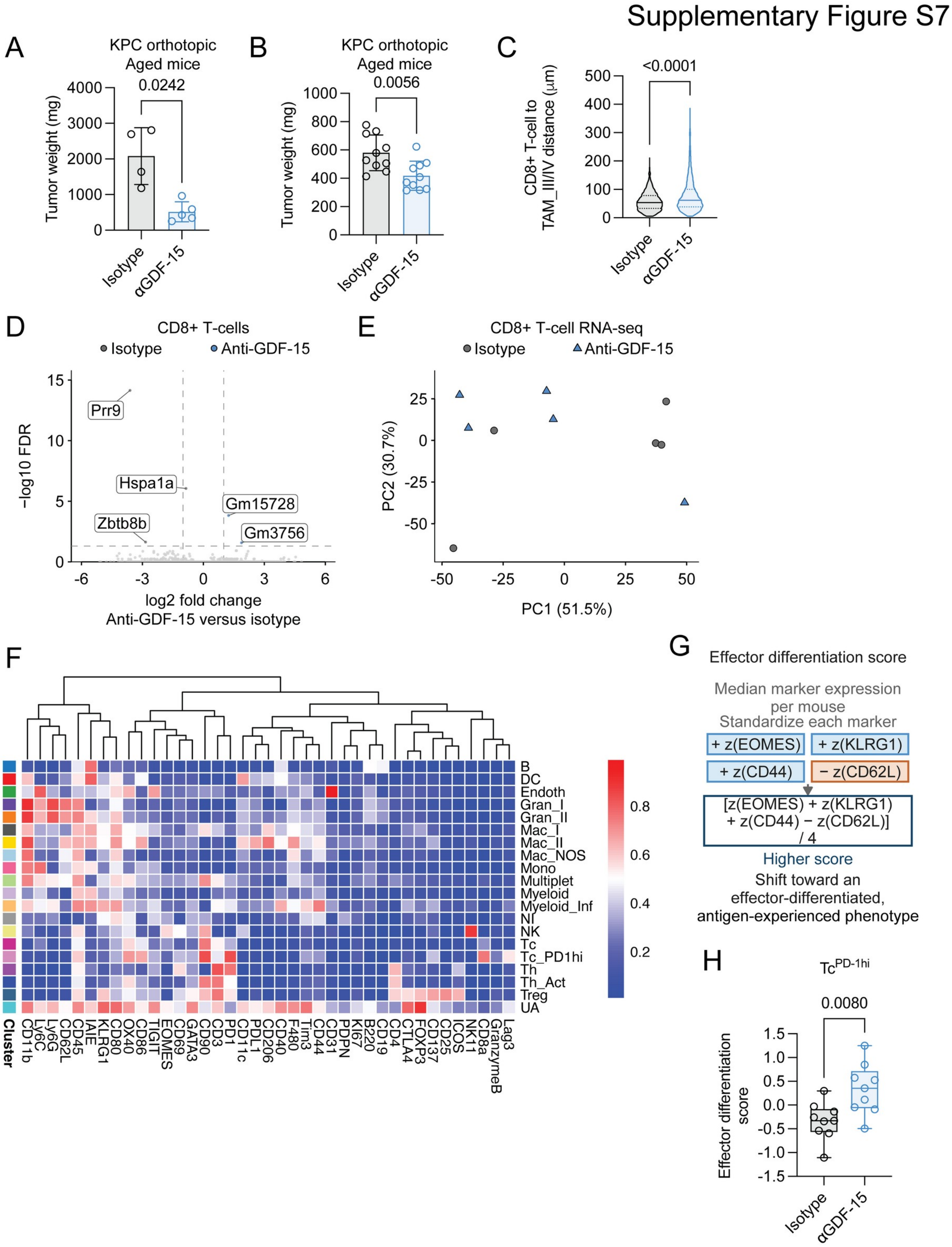


**Supplementary Figure S7. Transcriptomic and phenotypic characterization of tumor-infiltrating T-cells following GDF-15 blockade.**

**(A)** Tumor weights from the cohort used for IMC analyses: female C57BL/6 mice aged 15-19 months at orthotopic injection of 50,000 parental KPC cells. Isotype control or anti-GDF-15 antibody was administered intraperitoneally beginning on day 8 and twice weekly thereafter; tumors were collected on day 20 (n = 4 and 5 mice, respectively).

**(B)** Tumor weights from the cohort used for CyTOF analyses, collected 18 days after orthotopic injection of 100,000 KPC cells into female C57BL/6 mice aged 16-21 months at injection. Anti-GDF-15 or mouse IgG1 isotype control was administered intraperitoneally at 10 mg/kg, beginning on day 5 and twice weekly thereafter. n = 10 mice per group. Bars show mean ± SD; two-sided unpaired Welch’s t test.

**(C)** Distances from individual CD8+ T-cells to the nearest cell in the combined TAM_III/TAM_IV population in tumors. Violin plots show 1,191 CD8+ T-cell observations from four isotype-treated mice and 2,047 observations from four anti-GDF-15-treated mice. Four mice per group were included in the IMC tissue microarray because of cost constraints.

(A) Points represent individual mice and bars show mean ± SD. (A, C) P values are nominal and derived from two-sided Welch’s t tests.

**(D)** Differential gene expression in tumor-derived CD8+ T-cell-enriched isolates from isotype-treated and anti-GDF-15-treated mice (n = 5 mice per group). The volcano plot shows log2 fold change for anti-GDF-15 versus isotype and -log10 Benjamini-Hochberg-adjusted P values from two-sided DESeq2 Wald tests. Significant genes (FDR $<$ 0.05) are colored by direction of change; selected genes are labeled. The horizontal dashed line indicates FDR = 0.05, and vertical dashed lines indicate log2 fold changes of -1 and 1.

**(E)** Principal component analysis of the same ten RNA-seq samples using the 500 most variable genes following DESeq2 variance-stabilizing transformation. Each point represents one mouse.

**(F)** CyTOF marker-expression heatmap used to characterize annotated cell populations from KPC tumors treated with or without anti-GDF-15 originating in the experiment presented in B; NI, non-immune; UA, unassigned.

**(G)** Calculation of the effector differentiation score. Within each T-cell population, mouse-level median expression of EOMES, KLRG1, CD44, and CD62L was standardized across all 18 mice using the population standard deviation. The score was calculated as [z(EOMES) + z(KLRG1) + z(CD44) - z(CD62L)]/4, separately for Tc and Tc_PD1$^{hi}$ populations. Higher values indicate a shift toward a putative effector-differentiated phenotype.

**(H)** Effector differentiation scores in the Tc_PD1$^{hi}$ population from isotype-treated and anti-GDF-15-treated mice (n = 9 mice per group). Each point represents one mouse. Boxes show the median and interquartile range, with minimum-to-maximum whiskers. The nominal P value was calculated using a two-sided Welch’s t test.

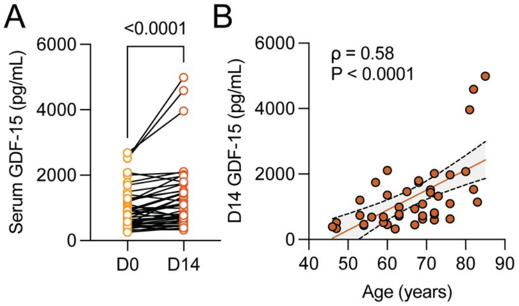



C

GVAX-treated resectable PDAC cohort

| Cohort and demographics | |
| --- | --- |
| Patients, n | 38 |
| Age, years | 68.0 (60.0-72.0) |
| Age, range, years | 46-85 |
| Female, n (%) | 18 (47.4%) |
| Male, n (%) | 20 (52.6%) |

| Trial allocation | |
| --- | --- |
| Arm A, n (%) | 16 (42.1%) |
| Arm B, n (%) | 14 (36.8%) |
| Arm C, n (%) | 8 (21.1%) |

| Serum GDF-15 | |
| --- | --- |
| D0 serum GDF-15, pg/mL | 827.7 (511.6-1224.2) |
| D14 serum GDF-15, pg/mL | 1037.4 (683.0-1524.9) |
| GDF-15 change from D0 to D14, % | 24.7 (5.0-51.7) |

| Pathologic response and clinical outcomes | |
| --- | --- |
| Pathologic response grade 2, n (%) | 6 (15.8%) |
| Pathologic response grade 3, n (%) | 32 (84.2%) |
| DFS events, n (%) | 32 (84.2%) |
| Deaths, n (%) | 26 (68.4%) |
| Observed DFS event/censoring time, days | 523 (214-972) |
| Observed death/last-follow-up time, days | 809 (572-1740) |
| Median follow-up (reverse KM), days | 2275 |

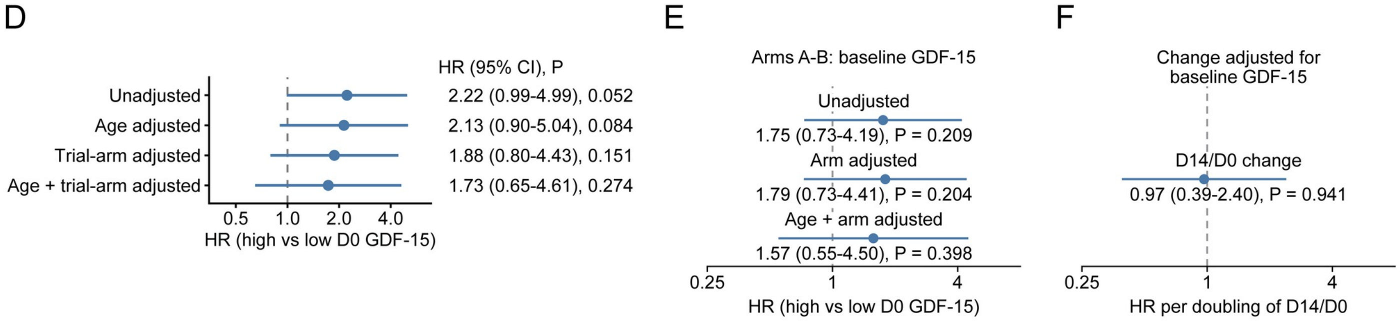



**Supplementary Figure S8. Serum GDF-15 and clinical outcomes in the GVAX-based immunotherapy cohort.**

**(A)** Paired serum GDF-15 concentrations before treatment (D0) and at D14 in patients from arms A-C of the trial (NCT02451982; n = 42). Lines connect samples from the same patient. Concentrations were determined using four-parameter logistic standard curves and compared using a two-sided paired Wilcoxon signed-rank test.

**(B)** Association between age and D14 serum GDF-15 (n = 42), assessed using Spearman correlation. Each point represents one patient; the fitted line and shaded band show a linear fit and its 95% confidence interval.

**(C)** Demographic, clinical and serum GDF-15 characteristics of the 38 patients included in the survival analysis. Values are median (interquartile range), number (percentage), or range, as indicated. Age and pathologic response were available for all 38 patients. Percentage change in GDF-15 was calculated within each patient as 100 x (D14 - D0)/D0. Outcome and follow-up intervals begin at first dose of study drug; median follow-up was estimated using the reverse Kaplan-Meier method. Disease-free survival events include documented recurrence or, in patients without documented progression, death within three months of the last imaging assessment.

**(D)** Hazard ratios for overall mortality comparing patients with high versus low D0 serum GDF-15, defined by the median in the 38-patient survival cohort. Cox proportional hazards models were unadjusted or adjusted for age, trial arm, or both, as indicated. All models included 38 patients with 26 deaths. Points and horizontal lines indicate hazard ratios and 95% confidence intervals; the dashed line marks a hazard ratio of 1.

(**E**) Sensitivity analysis of baseline GDF-15 and overall survival measured from first dose of study drug, restricted to trial arms A-B, retaining the high/low classification defined by the median D0 GDF-15 concentration in the full 38-patient arms A-C cohort (827.66 pg/mL; classification used the unrounded cutoff). High denotes values above the median; low includes values at or below the median. Cox models were unadjusted, adjusted for trial arm, or adjusted for age and trial arm. All models included 30 patients with 23 deaths.

(**F**) Association between the fold change in serum GDF-15 from D0 to D14 and overall survival measured from first dose of study drug, estimated using a Cox model containing log2(D14/D0) and log2(D0 GDF-15). The displayed hazard ratio represents the mortality hazard per doubling of the D14/D0 ratio, adjusted for baseline GDF-15 (n = 38 patients; 26 deaths).

(**D-F**) Overall survival was measured from first dose of study drug. Points and horizontal lines indicate hazard ratios and 95% confidence intervals; dashed lines mark a hazard ratio of 1. Displayed P values are nominal, two-sided Cox Wald P values.

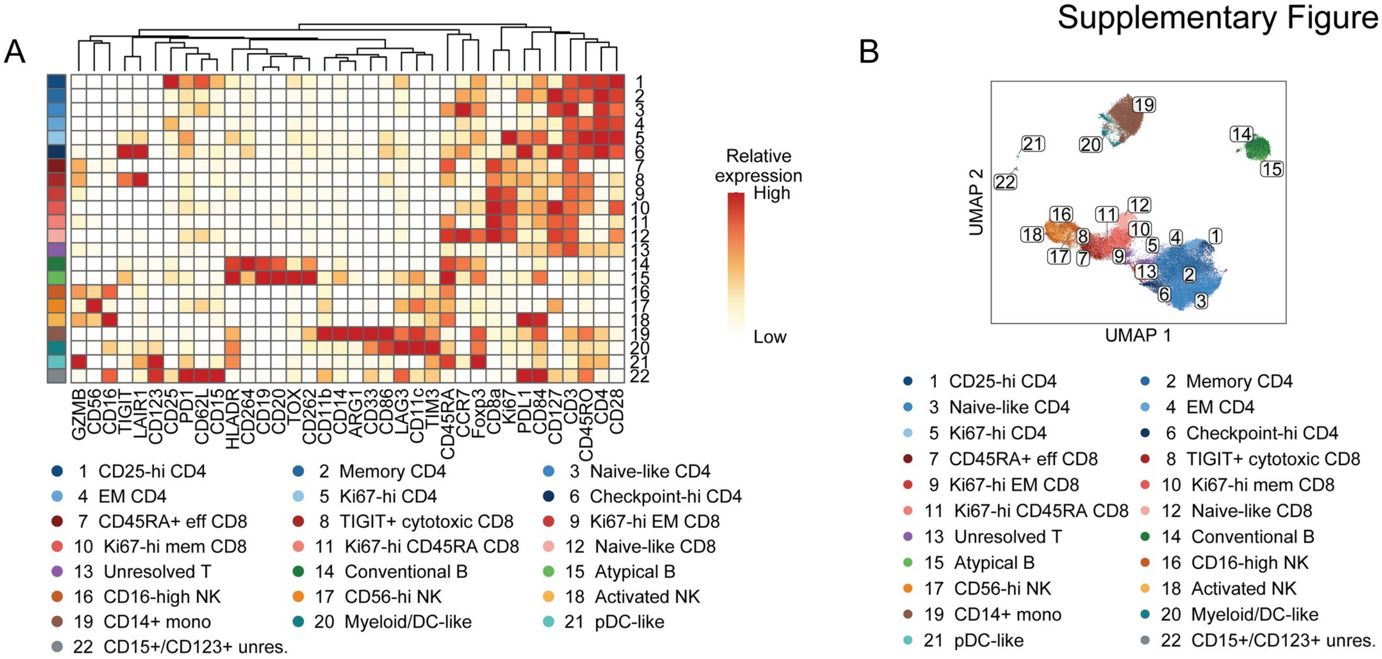



**Supplementary Figure S9. CyTOF identification and annotation of peripheral blood immune populations in the GVAX-based immunotherapy trial cohort.**

**(A)** Heatmap of mean transformed expression of 36 markers across 22 consolidated immune-cell populations in the full analyzed dataset. Expression was independently min-max scaled for each marker across populations, with colors indicating low to high relative expression. Population annotations were assigned using marker-expression profiles.

**(B)** Uniform manifold approximation and projection (UMAP) of 57,500 cells, comprising 500 cells randomly sampled without replacement from each sample and colored by population annotation. Numbers identify the populations listed in the key and correspond to the heatmap rows. The existing UMAP coordinates were retained for the PDAC-only cohort.

Both panels summarize the PDAC-only source CyTOF dataset, including trial arm D; downstream GDF-15 association analyses were restricted to arms A-C in which patients received treatment with GVAX. Analyses included 12,544,912 cells from 115 peripheral blood samples representing 58 patients in the clinical trial (NCT02451982).

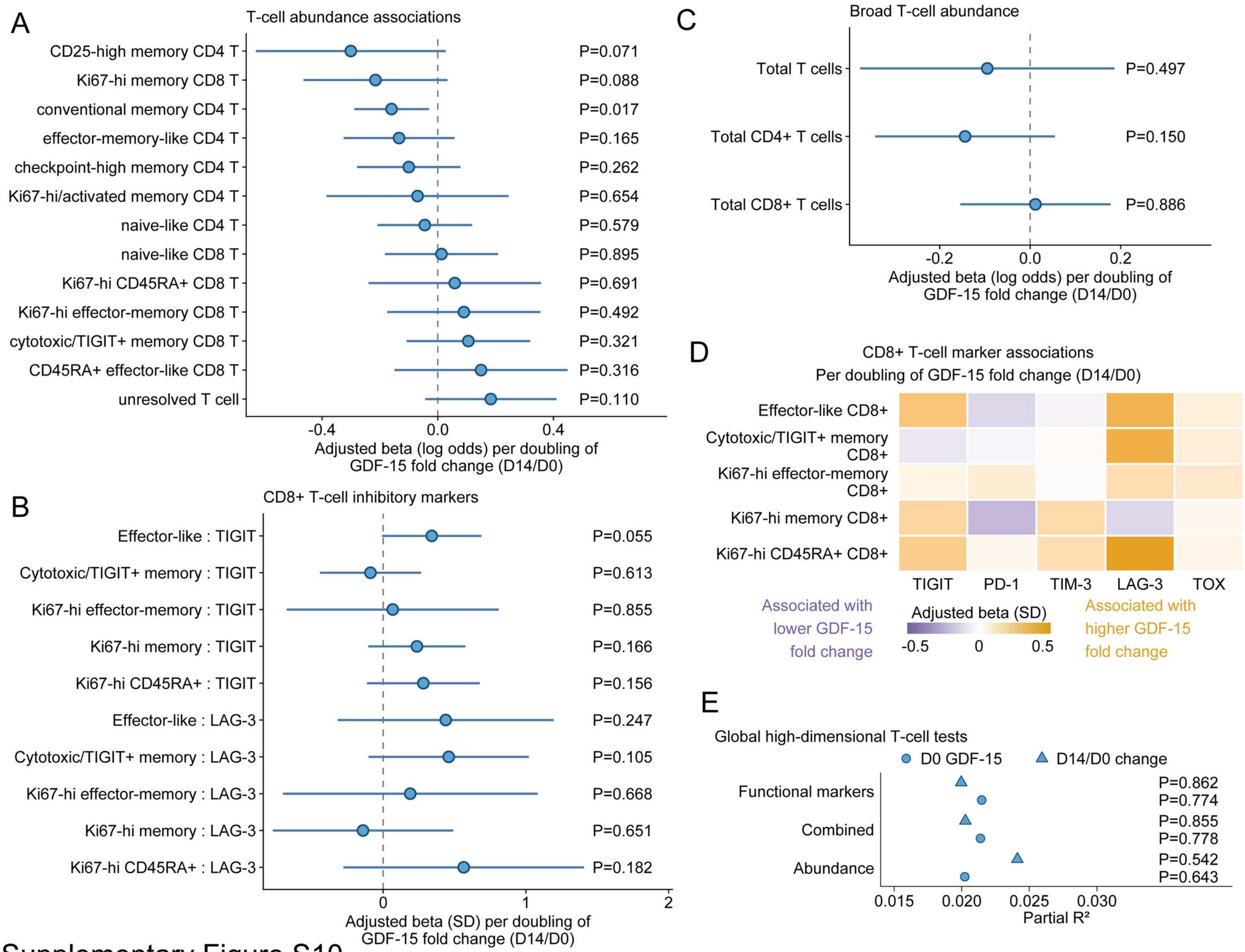


Supplementary Figure S10

**Supplementary Figure S10. Associations between serum GDF-15 and peripheral blood T-cell abundance and functional-marker expression in the GVAX-based immunotherapy trial cohort.**

**(A)** Associations between serum GDF-15 fold change, log2(D14/D0), and D14 abundance of the indicated T-cell populations.

**(B)** Associations between GDF-15 fold change and TIGIT or LAG-3 expression in the indicated CD8+ T-cell populations.

**(C)** Associations between GDF-15 fold change and total T-cell, CD4+ T-cell and CD8+ T-cell abundance. Total T-cells include CD4+, CD8+ and unresolved T-cell populations.

**(D)** Heatmap of associations between GDF-15 fold change and expression of TIGIT, PD-1, TIM-3, LAG-3 and TOX in the indicated CD8+ T-cell populations.

**(E)** Global associations of D0 serum GDF-15 or GDF-15 fold change with standardized D14-D0 changes in T-cell abundance, functional-marker profiles, or both. Points show partial $R^2$ values; P values were obtained using Freedman-Lane permutation tests with 9,999 permutations. Models adjusted for age, trial arm and acquisition batch; fold-change models additionally adjusted for D0 serum GDF-15.

Analyses included patients with PDAC from GVAX-treated trial arms A-C with paired CyTOF measurements and complete model covariates (n = 41). Serum GDF-15 concentrations were calculated using four-parameter logistic standard curves.

**(A-D)** D14 immune outcomes were modeled against GDF-15 fold change, adjusting for the corresponding D0 immune measurement, D0 serum GDF-15, age, trial arm and acquisition batch. Coefficients represent the change in log odds of abundance (A, C) or standardized marker expression (B, D) per doubling of the GDF-15 fold change. **(A-C)** Points and horizontal lines show adjusted coefficients and HC3 robust 95% confidence intervals; dashed lines indicate zero association. Displayed P values are nominal, two-sided values. **(D)** Colors indicate adjusted coefficients.

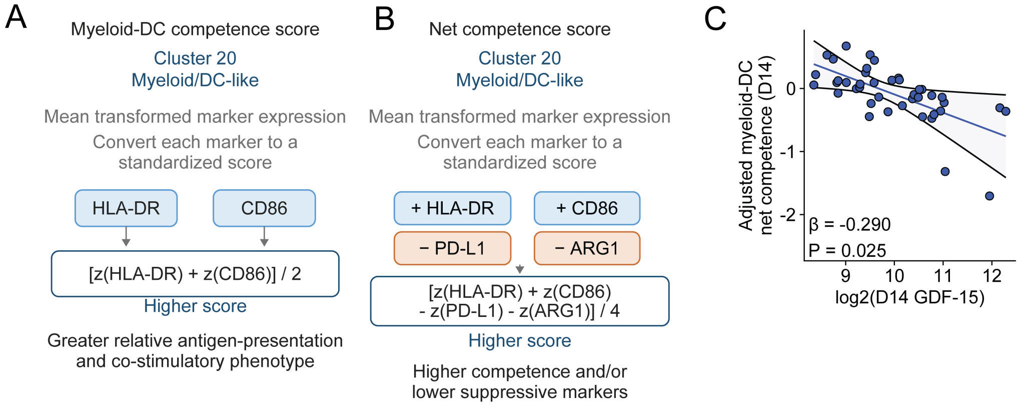


**Supplementary Figure S11. Myeloid-DC competence scores and their associations with serum GDF-15 in the GVAX-based immunotherapy trial cohort.**

**(A)** Definition of the myeloid-DC competence score: [z(HLA-DR) + z(CD86)]/2.

**(B)** Definition of the net competence score: [z(HLA-DR) + z(CD86) - z(PD-L1) - z(ARG1)]/4.

Scores were calculated from sample-level mean transformed marker expression in the myeloid/DC-like population (cluster 20 in Supplementary Figure S9). Each marker was standardized across available samples from patients with PDAC before restriction to GVAX-treated trial arms A-C. Higher scores indicate greater relative expression of antigen-presentation and costimulatory markers, with the net score additionally accounting for PD-L1 and ARG1 expression.

**(C)** Association between D14 serum GDF-15 and adjusted D14 myeloid-DC net competence. Each point represents one patient (n = 41); the fitted line and shaded band indicate the adjusted relationship and pointwise 95% confidence interval.

Analyses included patients with PDAC from GVAX-treated trial arms A-C with complete model covariates (n = 41), using serum GDF-15 concentrations calculated from four-parameter logistic standard curves. Models adjusted for the corresponding D0 competence score, age, trial arm and acquisition batch. Coefficients represent score differences per doubling of D14 GDF-15.

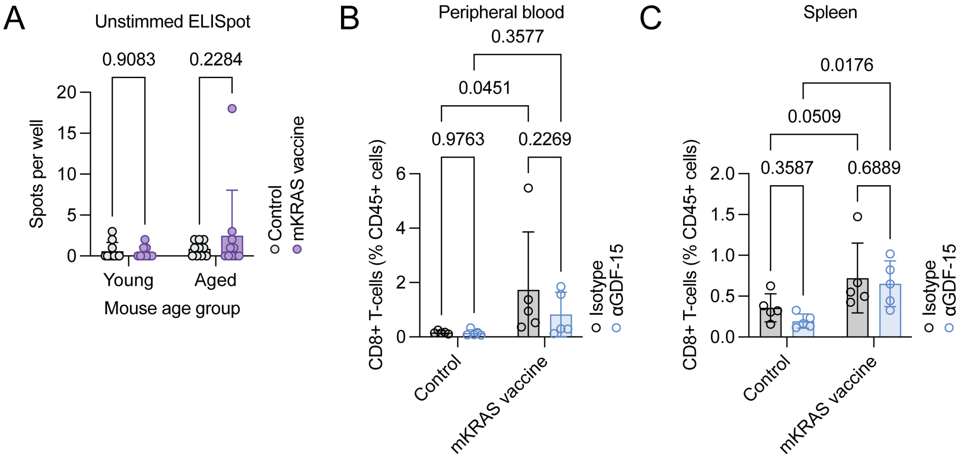


**Supplementary Figure S12. Additional characterization of immune responses in non-tumor-bearing mKRAS vaccination experiments.**

**(A)** Unstimulated ELISpot counts from young and aged female C57BL/6 mice receiving CpG adjuvant alone or mKRAS vaccine with adjuvant, corresponding to Figure 5I-K. Group sizes were n = 10 for young controls, n = 9 for young vaccinated mice, and n = 10 for each aged group.

**(B-C)** CD8+ T-cell abundance in **(B)** peripheral blood and **(C)** spleen from aged female C57BL/6 mice receiving CpG alone or mKRAS vaccine with CpG, together with anti-GDF-15 or isotype control, corresponding to Figure 5L-N. Samples were collected on D14 (n = 5 mice per group). CD3+ CD8+ T-cells are expressed as a percentage of CD45+ cells within the live, single-cell lymphocyte gate.

**(A-C)** Each point represents one mouse; bars show mean ± SD. Statistical comparisons used ordinary two-way ANOVA followed by uncorrected Fisher’s LSD tests for the indicated comparisons.

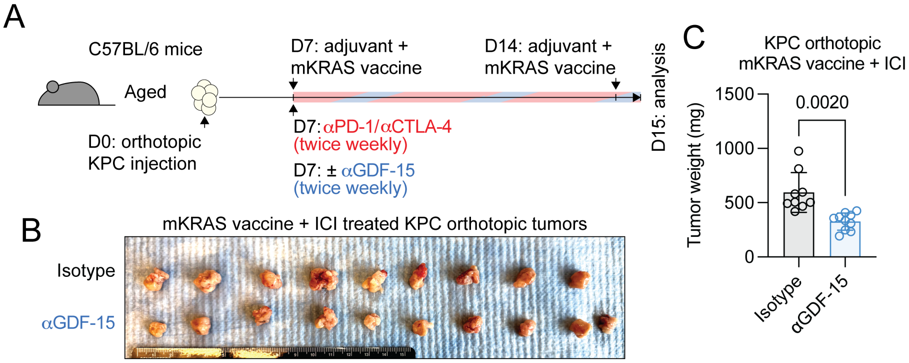



**Supplementary Figure S13. GDF-15 neutralization improves early tumor control during combined mKRAS vaccination and immune checkpoint blockade in aged mice.**

**(A)** Experimental design. Aged (19-24 months old) female C57BL/6 mice received orthotopic injections of 50,000 KPC cells on D0. Both groups received mKRAS vaccine with CpG on D7 and D14 and anti-PD-1/anti-CTLA-4 treatment twice weekly beginning on D7, together with anti-GDF-15 or its corresponding isotype control. Tumors were collected on D15.

**(B)** Photographs of tumors collected at experimental endpoint.

**(C)** Tumor weights in isotype-treated ($n = 9$) and anti-GDF-15-treated ($n = 10$) mice. Each point represents one mouse, and bars show mean ± SD. Groups were compared using a two-sided unpaired Welch’s t test.

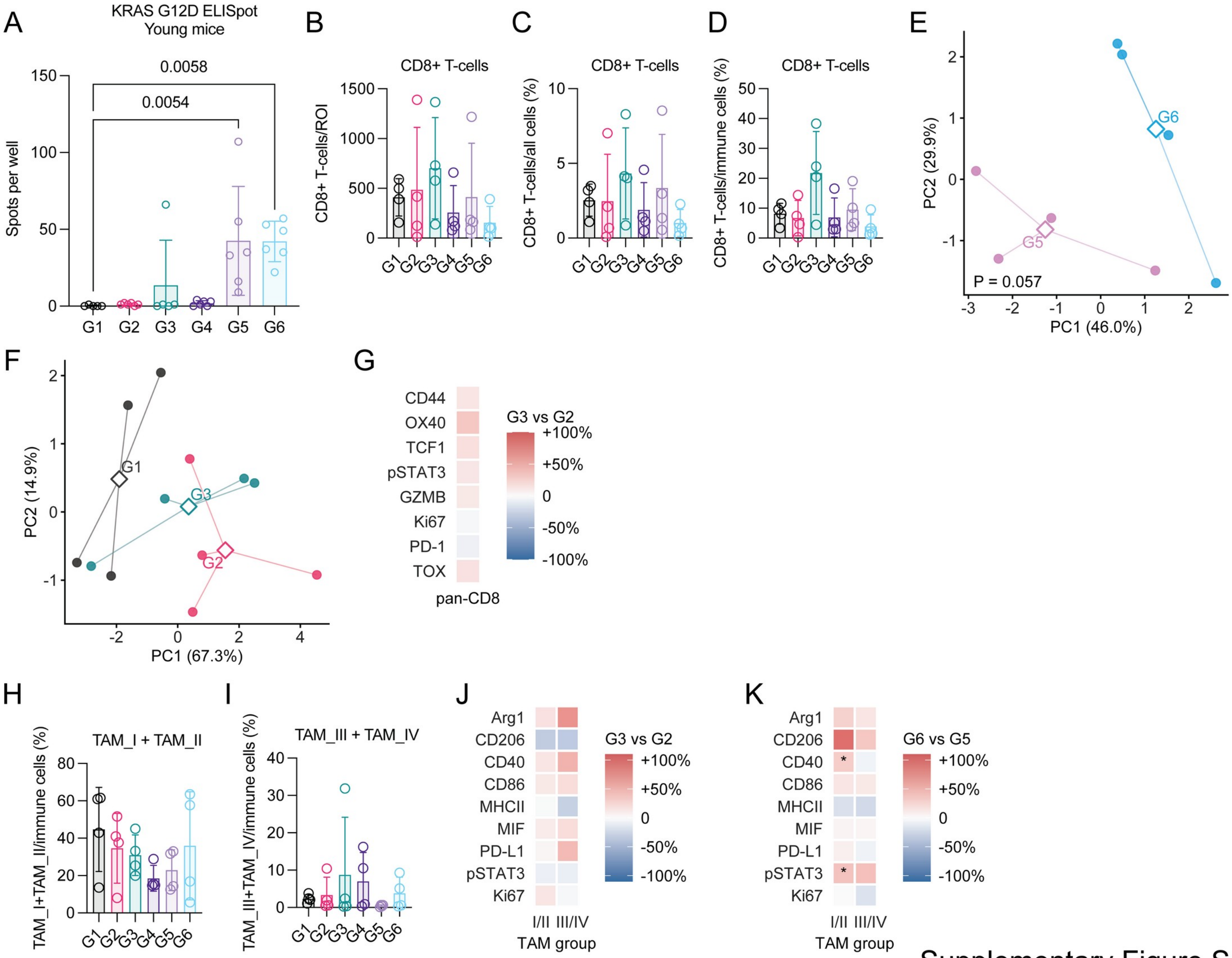


Supplementary Figure S14

**Supplementary Figure S14. T-cell and tumor-associated macrophage phenotypes with GDF-15 neutralization, immune checkpoint blockade, and mKRAS vaccination.**

**(A)** KRAS G12D-stimulated IFNγ ELISpot responses in young mice treated as described in Figure 6. Each point represents one mouse; n = 5, 6, 5, 6, 6, and 6 for G1-G6, respectively.

**(B-D)** IMC quantification of intratumoral CD8+ T-cells in aged mice, expressed as **(B)** cells per region of interest (ROI), **(C)** percentage of all analyzed cells, and **(D)** percentage of annotated immune cells. CD8+ T-cells comprise the Tc_I, Tc_II, and Tc_III populations. Repeat ROI counts were averaged within each mouse, and percentages were calculated from combined cell counts across that mouse’s ROIs; n = 4 mice per group.

**(E)** Principal component analysis (PCA) comparing ICI plus mKRAS vaccination without (G5) or with (G6) anti-GDF-15.

**(F)** PCA of mouse-level CD8+ T-cell marker-expression profiles across control (G1), anti-GDF-15 (G2), and anti-PD-1/anti-CTLA-4 (G3) groups.

**(G)** Percentage differences in mean marker expression between G3 and G2, calculated as 100 x (G3/G2 - 1); red indicates higher expression in G3 and blue indicates lower expression.

For (E-G), markers were CD44, OX40, TCF1, pSTAT3, GZMB, Ki67, PD1, and TOX; n = 4 mice per group. For each PCA, markers were standardized across the included mice. Circles represent individual mice, open diamonds indicate group centroids, and lines connect mice to their group centroid. Axis labels indicate the percentage of variance explained.

Bars in (A-D) show mean ± SD. Statistical analysis used (A) ordinary one-way ANOVA with Dunnett’s comparisons against G1, (E) an exact permutation test of group-centroid distance in the full standardized eight-marker space, considering all 70 possible group assignments, and (G) two-sided Welch’s t tests, with no significant marker differences.

**(H-I)** Imaging mass cytometry quantification of **(H)** combined TAM_I and TAM_II populations and **(I)** combined TAM_III and TAM_IV populations in aged mice treated as described in Figure 6. Cell populations were defined using the IMC cluster annotations and marker-expression profiles shown in Supplementary Figure S2A. Abundance is expressed as percentage of annotated immune cells. Percentages were calculated from combined cell counts across that mouse’s ROIs. Each point represents one mouse, and bars show mean ± SD; $n = 4$ mice per group.

**(J-K)** Relative differences in mean marker expression within the combined TAM_I and TAM_II or TAM_III and TAM_IV populations, comparing **(J)** ICI-treated mice with anti-GDF-15-treated mice (G3 versus G2) and **(K)** ICI plus mKRAS vaccination with versus without anti-GDF-15 (G6 versus G5). Values were calculated as 100 x (comparison-group mean/reference-group mean - 1). Red indicates higher expression in the comparison group; blue indicates lower expression. Analyses used one mean expression value per mouse, with $n = 4$ mice per group. Asterisks indicate nominal, unadjusted $P < 0.05$ by two-sided Welch’s t tests.

### Supplementary Table S1. Antibodies used in this study

#### IHC antibodies

| Target | Clone | Label | Manufacturer | Catalog no | RRID | Dilution or dose |
| --- | --- | --- | --- | --- | --- | --- |
| CD8 | EPR21769 | — | Abcam | ab217344 | AB_2890649 | 1:200 |
| CD4 | EPR19514 | — | Abcam | ab183685 | AB_2686917 | 1:200 |
| CD11c | D1V9Y | — | Cell Signaling Technology | 97585S | AB_2800282 | 1:200 |
| CD45 | Polyclonal | — | Abcam | ab10558 | AB_442810 | 1:200 |
| Ki67 | D3B5 | Unconjugated | Cell Signaling Technology | 12202 | AB_2620142 | 1:200 |
| Anti-rabbit secondary | Polyclonal | Biotin | Abcam | ab64256 | AB_2661852 | Ready to use (undiluted) |

#### ELISpot antibodies

| Target | Clone | Label | Manufacturer | Catalog no | RRID | Dilution or dose |
| --- | --- | --- | --- | --- | --- | --- |
| Mouse IFN-γ capture | AN18 | — | Mabtech | 3321-3-1000 | AB_907278 | 1:100 |
| Mouse IFN-γ detection | R4-6A2 | Biotin | Mabtech | 3321-6-1000 | AB_907270 | 1:1,000 |

#### In vivo treatment antibodies

| Target | Clone | Label | Manufacturer | Catalog no | RRID | Dilution or dose |
| --- | --- | --- | --- | --- | --- | --- |
| GDF-15 | — | — | CatalYm | — | — | 10 mg/kg |
| CD4 | GK1.5 | — | Bio X Cell | be0003 | AB_1107636 | 250 µg/dose |
| CD8 | 2.43 | — | Bio X Cell | be0061 | AB_1125541 | 250 µg/dose |
| Mouse IgG1 control | HKSP84 | — | Leinco Technologies | I-117 | AB_2830510 | 10 mg/kg |

| Target | Clone | Label | Manufacturer | Catalog no | RRID | Dilution or dose |
| --- | --- | --- | --- | --- | --- | --- |
| Rat IgG control | LTF-2 | — | Bio X Cell | BE0090 | AB_1107780 | 250 µg/dose for CD8-only depletion; 500 µg/dose total for combined CD4/CD8 depletion |
| PD-1 | RMP1-14 | Unconjugated | Leinco Technologies | P362 | AB_2737557 | 100 µg/dose |
| CTLA-4 | 9H10 | Unconjugated | Leinco Technologies | C1614 | AB_2737453 | 100 µg/dose |
| Rat IgG2a control | 1-1 | Unconjugated | Leinco Technologies | I-1177 | AB_2737530 | 100 µg/dose |
| Syrian hamster IgG control | Polyclonal | Unconjugated | Leinco Technologies | I-444 | AB_1107782 | 100 µg/dose |

##### Mouse flow cytometry antibodies

| Target | Clone | Label | Manufacturer | Catalog no | RRID | Dilution or dose |
| --- | --- | --- | --- | --- | --- | --- |
| CD16/CD32 | 2.4G2 | — | BD Biosciences | 553142 | AB_394657 | 1:50 |
| CD11b | M1/70 | PE-Dazzle 594 | BioLegend | 101256 | AB_2563648 | 1:200 |
| CD11c | HL3 | BUV737 | BD Biosciences | 612796 | AB_2870123 | 1:200 |
| CD11c | N418 | BV605 | BioLegend | 117333 | AB_11204262 | 1:200 |
| CD127 | A7R34 | APC | BioLegend | 135012 | AB_1937216 | 1:200 |
| CD25 | PC61 | BUV395 | BD Biosciences | 564022 | AB_2722574 | 1:200 |
| CD25 | PC61 | BV605 | BioLegend | 102036 | AB_2563059 | 1:200 |
| CD3 | 145-2C11 | FITC | BioLegend | 100306 | AB_312671 | 1:200 |
| CD3 | 17A2 | BV421 | BioLegend | 100228 | AB_2562553 | 1:200 |
| CD31 | 390 | BV421 | BioLegend | 102424 | AB_2650892 | 1:200 |
| CD4 | GK1.5 | PerCP | BioLegend | 100432 | AB_893323 | 1:200 |
| CD4 | GK1.5 | FITC | BioLegend | 100406 | AB_312691 | 1:200 |
| CD4 | GK1.5 | BV510 | BioLegend | 100449 | AB_2564587 | 1:200 |
| CD40 | 3/23 | PacBlue | BioLegend | 124625 | AB_2561475 | 1:200 |

| Target | Clone | Label | Manufacturer | Catalog no | RRID | Dilution or dose |
|---|---|---|---|---|---|---|
| CD44 | IM7 | EF506 | Thermo Scientific | 69-0441-82 | AB_2762676 | 1:200 |
| CD45 | 30-F11 | APC-Cy7 | BioLegend | 103116 | AB_312981 | 1:200 |
| CD69 | H1.2F3 | BV711 | BioLegend | 104537 | AB_2566120 | 1:200 |
| CD62L | MEL 14 | AF700 | BD Biosciences | 560517 | AB_1645210 | 1:200 |
| CD8 | 53-6.7 | BUV805 | BD Biosciences | 612898 | AB_2870186 | 1:200 |
| CD8 | 53-6.7 | PB | BD Biosciences | 558106 | AB_397029 | 1:200 |
| CD8 | 53-6.7 | PE | BD Biosciences | 553033 | AB_394571 | 1:200 |
| CD80 | 16-10A1 | APC | BioLegend | 104714 | AB_313135 | 1:200 |
| CD86 | GL1 | BUV805 | BD Biosciences | 741946 | AB_2871258 | 1:200 |
| E-cadherin | DECMA-1 | BV421 | BioLegend | 147319 | AB_2750483 | 1:200 |
| EpCAM | G8.8 | BV421 | BioLegend | 118225 | AB_2563983 | 1:200 |
| F4/80 | BM8 | BV510 | BioLegend | 123135 | AB_2562622 | 1:200 |
| Foxp3 | R16-715 | PE-CF594 | BD Biosciences | 567373 | AB_2916572 | 1:200 |
| GATA3 | L50-823 | BB700 | BD Biosciences | 566642 | AB_2813884 | 1:200 |
| LAG-3 | C9B7W | BV650 | BioLegend | 125227 | AB_2687209 | 1:200 |
| Ly6C | HK1.4 | BV605 | BioLegend | 128036 | AB_2562353 | 1:200 |
| Ly6C | AL21 | PerCP Cy 5.5 | BD Biosciences | 560525 | AB_1727558 | 1:200 |
| Ly6G | 1A8 | PE Cy7 | BioLegend | 127617 | AB_1877262 | 1:200 |
| MHC II | M5/114.15.2 | BV785 | BioLegend | 107645 | AB_2565977 | 1:200 |
| NK1.1 | S17016D | APC | BioLegend | 156506 | RRID:AB_2876525 | 1:200 |
| PD-1 | J43 | SB780 | Thermo Scientific | 78-9985-82 | AB_2734947 | 1:200 |
| PDPN | 8.1.1 | PE | BioLegend | 127408 | AB_2161928 | 1:200 |
| PDPN | 8.1.1 | PE-Cy7 | BioLegend | 127412 | AB_10613648 | 1:400 |
| RORγt | Q31-378 | AF647 | BD Biosciences | 562682 | AB_2687546 | 1:200 |
| T-bet | 4B10 | PE-Cy7 | BioLegend | 644824 | AB_2561761 | 1:200 |

| Target | Clone | Label | Manufacturer | Catalog no | RRID | Dilution or dose |
| --- | --- | --- | --- | --- | --- | --- |
| KLRG1 | 2F1/KLRG1 | PE | BioLegend | 138407 | AB_10574005 | 1:200 |

#### Mouse CyTOF antibodies

| Target | Clone | Label | Manufacturer | Catalog no | RRID | Dilution or dose |
| --- | --- | --- | --- | --- | --- | --- |
| PDPN | 8.1.1 | 89Y* | BioLegend | 127402 | AB_1089187 | 1:200 |
| CD31 | 390 | 106Cd* | BioLegend | 102401 | AB_312896 | 1:200 |
| CD90 | G7 | 110Cd* | BioLegend | 105202 | AB_313169 | 1:400 |
| Ly6G | 1A8 | 141Pr | Standard BioTools | 3141008B | AB_2814678 | 1:50 |
| CD11c | N418 | 142Nd | Standard BioTools | 3142003B | AB_2814737 | 1:100 |
| CD69 | H1.2F3 | 143Nd | Standard BioTools | 3143004B | AB_2827881 | 1:400 |
| B220 | RA3-6B2 | 144Nd | Standard BioTools | 3144011B | AB_2811239 | 1:200 |
| CD4 | RM4-5 | 145Nd | Standard BioTools | 3145002B | AB_2687832 | 1:200 |
| F4/80 | BM8 | 146Nd | Standard BioTools | 3146008B | AB_2895117 | 1:100 |
| CD45 | 30-F11 | 147Sm | Standard BioTools | 3147003B | AB_2811243 | 1:100 |
| CD11b | M1/70 | 148Nd | Standard BioTools | 3148003B | AB_2814738 | 1:100 |
| CD19 | 6D5 | 149Sm | Standard BioTools | 3149002B | AB_2814679 | 1:100 |
| Ly6C | HK1.4 | 150Nd | Standard BioTools | 3150010B | AB_2895118 | 1:100 |
| CD25 | 3C7 | 151Eu | Standard BioTools | 3151007B | AB_2827880 | 1:100 |
| CD3ε | 145-2C11 | 152Sm | Standard BioTools | 3152004B | AB_3076460 | 1:50 |
| PD-L1 | MIH5 | 153Eu | Standard BioTools | 3153031B | AB_3677868 | 1:100 |
| CTLA-4 (surface) | UC10-4B9 | 154Sm | Standard BioTools | 3154008B | AB_3665152 | 1:100 |
| CTLA-4 (intracellular) | UC10-4B9 | 154Sm | Standard BioTools | 3154008B | AB_3665152 | 1:200 |
| OX40 | OX-86 | 155Gd* | BioLegend | 119430 | AB_2810356 | 1:100 |

| Target | Clone | Label | Manufacturer | Catalog no | RRID | Dilution or dose |
|---|---|---|---|---|---|---|
| GATA3 | TWAJ | 156Gd* | eBioscience / Thermo Fisher | 14-9966-82 | AB_1210519 | 1:100 |
| KLRG1 | 2F1 | 158Gd* | MilliporeSigma | MABF467 | AB_3698876 | 1:400 |
| PD-1 | 29F.1A12 | 159Tb | Standard BioTools | 3159024B | AB_2687839 | 1:100 |
| TIM3 | RMT3-23 | 160Gd* | BioLegend | 119732 | AB_2810362 | 1:100 |
| CD40 | HM40-3 | 161Dy | Standard BioTools | 3161020B | AB_2885020 | 1:50 |
| Ki-67 | B56 | 162Dy | Standard BioTools | 3162012B | AB_2888928 | 1:200 |
| CD86 | GL-1 | 163Dy* | BioLegend | 105002 | AB_313145 | 1:400 |
| CD62L | MEL14 | 164Dy | Standard BioTools | 3164003B | AB_2885021 | 1:100 |
| FOXP3 | FJK-16s | 165Ho | Standard BioTools | 3165024A | AB_2687843 | 1:33 |
| TIGIT (Vstm3) | 1G9 | 166Er* | BioLegend | 142102 | AB_10960124 | 1:100 |
| EOMES | Dan11mag | 167Er* | eBioscience / Thermo Fisher | 14-4875-82 | AB_11042577 | 1:200 |
| CD8a | 53-6.7 | 168Er | Standard BioTools | 3168003B | AB_2811241 | 1:50 |
| CD206 | C068C2 | 169Tm | Standard BioTools | 3169021B | AB_2832249 | 1:100 |
| NK1.1 | PK136 | 170Er | Standard BioTools | 3170002B | AB_2885023 | 1:50 |
| CD44 | IM7 | 171Yb | Standard BioTools | 3171003B | AB_2895121 | 1:100 |
| CD137 | 17B5 | 172Yb* | BioLegend | 106113 | AB_2832348 | 1:100 |
| Granzyme B | GB11 | 173Yb | Standard BioTools | 3173006B | AB_2811095 | 1:66 |
| LAG-3 | C9B7W | 174Yb | Standard BioTools | 3174019B | AB_3665154 | 1:100 |
| CD80 | 16-10A1 | 175Lu* | BioLegend | 104702 | AB_313123 | 1:400 |
| ICOS | 7E.17G9 | 176Yb | Standard BioTools | 3176014B | AB_3665155 | 1:400 |
| MHC II (I-A/I-E) | M5/114.15.2 | 209Bi | Standard BioTools | 3209006B | AB_2885025 | 1:100 |

* Custom metal conjugation. Catalog numbers and RRIDs identify the antibody before conjugation. CTLA-4 was stained at both the surface and intracellular steps, at the dilutions listed.

#### Mouse IMC antibodies

| Target | Clone | Label | Manufacturer | Catalog no | RRID | Dilution or dose |
| --- | --- | --- | --- | --- | --- | --- |
| αSMA | 1A4 | 113In* | Cell Signaling Technology | 69319SF | AB_3492079 | 1:250 |
| Vimentin | D21H3 | 115In* | Cell Signaling Technology | 46173SF | AB_3679405 | 1:250 |
| S100A9 | D3U8M | 141Pr* | Cell Signaling Technology | 74641SF | AB_3698878 | 1:250 |
| Ly6C | EPR27220-23 | 142Nd* | Abcam | ab314121 | AB_3714725 | 1:125 |
| CD11c | D1V9Y | 143Nd* | Cell Signaling Technology | 39143SF | AB_2924836 | 1:250 |
| CD68 | E3O7V | 144Nd* | Cell Signaling Technology | 29176SF | AB_3698879 | 1:250 |
| PD-L1 | D5V3B | 145Nd* | Cell Signaling Technology | 85095SF | AB_3698880 | 1:250 |
| CD206 | C068C2 | 146Nd* | Biolegend | 141701 | AB_10900263 | 1:167 |
| OX40 | EPR22229-5 | 147Sm* | Abcam | ab229021 | AB_3065191 | 1:250 |
| MMP9 | L51/82 | 148Nd* | Biolegend | 819701 | AB_2564833 | 1:250 |
| TCF1/TCF7 | C63D9 | 149Sm* | Cell Signaling Technology | 85942SF | AB_3675764 | 1:250 |
| Ki67 | B56 | 150Nd | Standard BioTools | 3150035D | AB_3678083 | 1:250 |
| CD45 | D3F8Q | 151Eu | Standard BioTools | 91H029151 | AB_3678247 | 1:250 |
| OX40L | polyclonal | 152Sm* | ThermoFisher Scientific | PA5-116057 | AB_2900691 | 1:250 |
| TOX/TOX2 | E6I3Q | 153Eu* | Cell Signaling Technology | 62886SF | AB_3675995 | 1:250 |
| PD-1 | EPR20665 | 154Sm* | Abcam | ab228857 | AB_3698881 | 1:250 |
| Granzyme B | EPR22645-206 | 155Gd | Standard BioTools | 91H026155 | AB_3678233 | 1:250 |
| F4/80 | D2S9R | 156Gd | Standard BioTools | 91H030156 | AB_3678252 | 1:250 |

| Target | Clone | Label | Manufacturer | Catalog no | RRID | Dilution or dose |
|---|---|---|---|---|---|---|
| pSTAT3 (Tyr705) | D3A7 | 158Gd* | Cell Signaling Technology | 73533SF | AB_3675996 | 1:250 |
| CD4 | BLR167J | 159Tb | Standard BioTools | 91H031159 | AB_3678255 | 1:250 |
| CD19 | D4V4B | 160Gd* | Cell Signaling Technology | 86916SF | AB_3698884 | 1:250 |
| MHC II | M5/114.15.2 | 161Dy | Standard BioTools | 91H038161 | AB_3678287 | 1:250 |
| CD8a | EPR21769 | 162Dy | Standard BioTools | 91H023162 | AB_3678218 | 1:250 |
| CD11b | EPR1344 | 163Dy | Standard BioTools | 91H007163 | AB_3678174 | 1:250 |
| NK1.1 | PK136 | 164Dy* | Leinco | N123 | AB_2737553 | 1:250 |
| Foxp3 | FJK-16s | 165Ho | Standard BioTools | 91H032165 | AB_3678262 | 1:250 |
| Ly6G | 1A8 | 166Er | Standard BioTools | 91H037166 | AB_3678284 | 1:250 |
| Arg1 | D4E3M | 167Er* | Cell Signaling Technology | 89872SF | AB_3697304 | 1:250 |
| CD3 | E4T1B | 168Er* | Cell Signaling Technology | 73484SF | AB_3698885 | 1:250 |
| CD40 | E2Z7J | 169Tm* | Cell Signaling Technology | 19554SF | AB_2800074 | 1:250 |
| MIF | EPR12463 | 170Er* | Abcam | ab183302 | AB_3719818 | 1:250 |
| CD31 | EPR17259 | 171Yb | Standard BioTools | 91H027171 | AB_3678239 | 1:250 |
| CD86 | E5W6H | 172Yb* | Cell Signaling Technology | 20018SF | AB_3698949 | 1:250 |
| CSF1/M-CSF | EPR20948 | 173Yb* | Abcam | ab234259 | AB_2892678 | 1:250 |
| Pan-keratin | AE-1/AE-3 | 174Yb | Standard BioTools | 91H006174 | AB_3678172 | 1:250 |
| CD44 | IM7 | 175Lu* | Biolegend | 103002 | AB_312953 | 1:250 |
| B220 | RA3-6B2 | 176Yb | Standard BioTools | 91H036176 | AB_3678281 | 1:250 |
| Vitronectin | D-8 | 89Y* | Santa Cruz Biotechnology | sc-74484 | AB_1131298 | 1:250 |

* Custom metal conjugation. Catalog numbers and RRIDs identify the antibody before conjugation.

#### Human PBMC CyTOF antibodies

| Target | Clone | Label | Manufacturer | Catalog no | RRID | Dilution or dose |
| --- | --- | --- | --- | --- | --- | --- |
| Human Fc block | — | Unconjugated | BD Biosciences | 564220 | AB_2869554 | 2.5 µg per $10^6$ cells in 50–100 µL staining buffer |
| CD3 | UCHT1 | 141Pr | Standard BioTools | 3141019B | AB_2938864 | 1:100 |
| CD19 | HIB19 | 142Nd | Standard BioTools | 3142001B | AB_3661857 | 1:100 |
| HLADR | L243 | 143Nd | Standard BioTools | 3143013B | AB_3661844 | 1:200 |
| CD11b | ICRF44 | 144Nd | Standard BioTools | 3144001B | AB_2714152 | 1:200 |
| CD4 | RPA-T4 | 145Nd | Standard BioTools | 3145001B | AB_3661845 | 1:200 |
| CD8a | RPA-T8 | 146Nd | Standard BioTools | 3146001B | AB_3661846 | 1:200 |
| CD20 | 2H7 | 147Sm* | BioLegend | 302302 | AB_314250 | 1:100 |
| CD14 | RMO52 | 148Nd | Standard BioTools | 3148010B | AB_2858228 | 1:100 |
| CD25 | 2A3 | 149Sm | Standard BioTools | 3149010B | AB_2756416 | 1:400 |
| CD45RO | UCHL1 | 150Nd* | BioLegend | 304202 | AB_314418 | 1:100 |
| CD123 | 6H6 | 151Eu | Standard BioTools | 3151001B | AB_3661860 | 1:200 |
| TOX | REA473 | 152Sm* | Miltenyi Biotec | 130-126-455 | AB_2889793 | 1:200 |
| TIM3 | F38-2E2 | 153Eu | Standard BioTools | 3153008B | AB_2938868 | 1:100 |
| CD84 | CD84.1.21 | 154Sm | Standard BioTools | 3154013B | AB_3677873 | 1:100 |
| CD56 | B159 | 155Gd | Standard BioTools | 3155008B | AB_2861412 | 1:400 |
| PDL1 | 29E.2A3 | 156Gd | Standard BioTools | 3156026B | AB_3665426 | 1:100 |
| CD262Dr5 | DJR2-2 | 158Gd* | BioLegend | 307302 | AB_314672 | 1:100 |
| CD11c | Bu15 | 159Tb | Standard BioTools | 3159001B | AB_3106964 | 1:400 |
| CD28 | CD28.2 | 160Gd | Standard BioTools | 3160003B | AB_2868400 | 1:200 |
| CD264DcR2 | 242916C11 | 161Dy* | Proteintech | 85425-2-PBS-100UG | AB_3744208 | 1:100 |
| Ki67 | B56 | 162Dy | Standard BioTools | 3162012B | AB_2888928 | 1:66 |
| TIGIT | A15153G | 163Dy* | BioLegend | 372702 | AB_2632714 | 1:100 |

| Target | Clone | Label | Manufacturer | Catalog no | RRID | Dilution or dose |
|---|---|---|---|---|---|---|
| ARG1 | 14D2C43 | 164Dy | Standard BioTools | 3164030B | AB_3677956 | 1:400 |
| LAIR1 | E7X6I | 165Ho* | Cell Signaling Technology | 25289SF | AB_3756974 | 1:100 |
| CD45RA | HI100 | 166Er | Standard BioTools | 3166031D | AB_2924387 | 1:400 |
| CCR7 | G043H7 | 167Er | Standard BioTools | 3167009A | AB_2858236 | 1:400 |
| Foxp3 | PCH101 | 168Er* | Thermo Fisher | 14-4776-82 | AB_467554 | 1:133 |
| CD33 | WM53 | 169Tm | Standard BioTools | 3169010B | AB_2802111 | 1:400 |
| CD86 | IT2.2 | 170Er* | BioLegend | 305402 | AB_314522 | 1:100 |
| GZMB | GB11 | 171Yb | Standard BioTools | 3171002B | AB_2687652 | 1:66 |
| CD15 | W6D3 | 172Yb | Standard BioTools | 3172021B | AB_2802113 | 1:100 |
| CD62L | DREG-56 | 173Yb* | BioLegend | 304802 | AB_314462 | 1:100 |
| PD1 | MIH4 | 174Yb* | eBioscience | 14-9969-82 | AB_468643 | 1:100 |
| LAG3 | 11C3C65 | 175Lu | Standard BioTools | 3175033B | AB_2888932 | 1:100 |
| CD127 | A019D5 | 176Yb | Standard BioTools | 3176004B | AB_3665122 | 1:100 |
| CD16 | 3G8 | 209Bi | Standard BioTools | 3209002B | AB_2756431 | 1:100 |

* Custom metal conjugation. Catalog numbers and RRIDs identify the antibody before conjugation.

### Supplementary Table S2. Gene sets used in the TCGA, Peng, and mouse CD8+ T-cell RNA-seq analyses.

#### TCGA PDAC analysis (Figure 2H; Supplementary Figure S4C)

| Gene set | Reference | Gene members |
| --- | --- | --- |
| CD8 | Defined two-gene marker set | CD8A, CD8B |
| CTL | Jiang et al. 2018 (PMID: 30127393) | CD8A, CD8B, GZMA, GZMB, PRF1 |
| Cytolytic activity | Rooney et al. 2015 (PMID: 25594174) | GZMA, PRF1 |
| IFNG | Ayers et al. 2017 (PMID: 28650338) | IFNG, STAT1, CCR5, CXCL9, CXCL10, CXCL11, IDO1, PRF1, GZMA, HLA-DRA |
| Inflamed | Spranger et al. 2015 (PMID: 25970248); Table S1a, 12-gene set | CD8A, CCL2, CCL3, CCL4, CXCL9, CXCL10, ICOS, GZMK, IRF1, HLA-DMB, HLA-DOA, HLA-DOB |
| T-cell dysfunction | Jiang et al. 2018 (PMID: 30127393); Figure 1c positive 48-gene subset | KCNMA1, ADAM19, NDST3, VOPP1, CD5, IL2RB, RORA, GPR155, BTN3A1, ICOS, TREML1, CD274, ZNFX1, NLRC5, POU2F2, ADGRG5, ELMO1, SPN, NFATC3, TGFB1, ANKRD29, PNMT, STARD3, ARID3B, KCNA5, LRMP, FAM65B, COQ10A, SERPINB9, NDST4, DNAJC30, TMPRSS3, USH1G, GUCA1A, VSNL1, COL11A2, SFN, NAV2, ADAMTS17, WNT10A, XCL1, KHNYN, MAL, WFS1, DIDO1, NUB1, LIME1, TMEM130 |
| T-cell exclusion | Jerby-Arnon et al. 2018 (PMID: 30388455) | BZW2, CCT3, CDK4, GPATCH4, ISYNA1, MDH2, PPIA, RPL31, RPL37A, RPL41, RPS21, RPS27A, RUVBL2, SAE1, UBA52, AHCY, C17ORF76-AS1, C19ORF48, C1QBP, CCT6A, CHCHD2, CTPS1, EEF1G, EIF2S3, EIF3K, EIF4A1, FARSA, FBL, FKBP4, GAS5, GNB2L1, GPI, HNRNPA1, HNRNPC, IDH2, ILF2, NACA, NCL, NME1, NOLC1, PABPC1, PAICS, PFN1, POLD2, PPA1, PTMA, PUF60, RPL10A, RPL11, RPL12, RPL13, RPL13A, RPL13AP5, RPL17, RPL18, RPL18A, RPL21, RPL26, RPL27, RPL28, RPL29, RPL3, RPL36, RPL36A, RPL37, RPL4, RPL5, RPL6, RPL8, RPLP0, RPLP1, RPS10, RPS11, RPS13, RPS14, RPS15, RPS15A, RPS16, RPS17, RPS17L, RPS18, RPS19, RPS23, RPS24, RPS27, RPS28, RPS3, RPS4X, RPS5, RPS6, RPS7, RPS8, RPS9, RPSA, RRS1, SERPINF1, SET, SHMT2, SLC19A1, SLC25A13, SNHG6, SNRPE, SOX4, SSR2, TIMM50, TOP1MT, TUBB, UQCRFS1, UQCRH, VDAC2, APP, ATP5D, ATP5G3, BOP1, BTF3, C6ORF48, CACYBP, CCT4, CCT7, CDCA7, DARS, DCTPP1, DDX21, EEF1B2, EEF1D, EEF2, EIF3E, EIF3F, EIF3G, EIF3M, ENO1, EXOSC5, FAM92A1, GGH, GNL3, HMGB1, HNRNPH1, HNRNPM, HSPD1, IFRD2, ILF3, IMPDH2, LDHB, LSM4, LSM7, LYPLA1, MAGEC1, MCM7, MKI67IP, MRPL15, MRPL37, MRPL4, MRPS12, NDUFA11, NME2, NOP16, NPM1, NREP, PLEKHJ1, POLR1D, POLR2E, PRMT1, RPL10, RPL14, RPL15, RPL19, RPL22, RPL27A, RPL30, RPL32, RPL35, RPL39, RPL7, RPL7A, RPL9, RPLP2, RPS2, RPS20, RPS25, RPS3A, RQCD1, RSL1D1, SERBP1, SLC25A6, SMARCA4, SMIM15, SNHG15, SNRPB, SNRPC, SNRPD1, SNRPD2, SRM, SSB, TIMM13, TIMM44, TPI1, TRAP1, TRIM28, TYMS, UCK2, UHRF1, XIST, ZFAS1 |
| T-cell inflamed | Ayers et al. 2017 (PMID: 28650338) | TIGIT, CD27, CD8A, PDCD1LG2, LAG3, CD274, CXCR6, CMKLR1, NKG7, CCL5, PSMB10, IDO1, CXCL9, HLA-DQA1, CD276, STAT1, HLA-DRB1, HLA-E |
| Resistance up | Jerby-Arnon et al. 2018 (PMID: 30388455) | BZW2, CCT3, CDK4, GPATCH4, ISYNA1, MDH2, PPIA, RPL31, RPL37A, RPL41, RPS21, RPS27A, RUVBL2, SAE1, UBA52, AHCY, C17ORF76-AS1, C19ORF48, C1QBP, CCT6A, CHCHD2, CTPS1, EEF1G, EIF2S3, EIF3K, EIF4A1, FARSA, FBL, FKBP4, GAS5, GNB2L1, GPI, HNRNPA1, HNRNPC, IDH2, ILF2, NACA, NCL, NME1, NOLC1, NONO, PABPC1, PAICS, PFN1, POLD2, PPA1, PTMA, PUF60, RPL10A, RPL11, RPL12, RPL13, RPL13A, RPL13AP5, RPL17, RPL18, RPL18A, RPL21, RPL26, RPL27, RPL28, RPL29, RPL3, RPL36, RPL36A, RPL37, RPL4, RPL5, RPL6, RPL8, RPLP0, RPLP1, RPS10, RPS11, RPS13, RPS14, RPS15, RPS15A, RPS16, RPS17, RPS17L, RPS18, RPS19, RPS23, RPS24, RPS27, RPS28, RPS3, RPS4X, RPS5, RPS6, RPS7, RPS8, RPS9, RPSA, RRS1, SERPINF1, SET, SHMT2, SLC19A1, SLC25A13, SNHG6, SNRPE, SOX4, SSR2, TIMM50, TOP1MT, TUBB, UQCRFS1, UQCRH, VDAC2, ACTB, AEN, ANP32E, APP, ARMC6, ATP5A1, ATP5D, ATP5G2, ATP5G3, BOLA2, |

| Gene set | Reference | Gene members |
| --- | --- | --- |
| | | BOLA2B, BOP1, BTF3, C20ORF112, C6ORF48, CA14, CACYBP, CBX5, CCT2, CCT4, CCT7, CDC123, CDCA7, CFL1, CKS1B, CMSS1, CNRIP1, CS, DARS, DCAF13, DCT, DCTPP1, DDX21, DDX39A, DDX39B, DLL3, DNAJC9, EEF1B2, EEF1D, EEF2, EIF3E, EIF3F, EIF3G, EIF3M, EIF4EBP2, ENO1, EXOSC5, FAM174B, FAM60A, FAM92A1, FBLN1, FOXRED2, FTL, FUS, GABARAP, GGH, GNL3, GRWD1, H3F3A, H3F3AP4, HMGA1, HMGB1, HN1, HNRNPA1P10, HNRNPH1, HNRNPM, HSP90AB1, HSPA8, HSPD1, IFRD2, ILF3, IMPDH2, ITM2C, KIAA0101, LDHB, LSM4, LSM7, LYPLA1, MAGEA4, MAGEC1, MCM7, METAP2, MID1, MIR4461, MKI67IP, MLLT11, MPZL1, MRPL15, MRPL37, MRPL4, MRPL47, MRPS12, MRPS21, NDUFA11, NDUFA13, NDUFS2, NME2, NOP16, NPM1, NREP, PA2G4, PAFAH1B3, PET100, PFDN2, PFDN4, PGAM1, PIH1D1, PLEKHJ1, POLR1D, POLR2E, PPP2R1A, PRMT1, PSMA7, PSMD4, RAN, RBM34, RNASEH2A, RNF2, ROMO1, RPAIN, RPL10, RPL14, RPL15, RPL19, RPL22, RPL27A, RPL30, RPL32, RPL35, RPL35A, RPL39, RPL7, RPL7A, RPL9, RPLP2, RPS12, RPS2, RPS20, RPS25, RPS3A, RQCD1, RSL1D1, RTKN, SCD, SCNM1, SERBP1, SF3B4, SKP2, SLC25A3, SLC25A6, SLIRP, SLMO2, SMARCA4, SMIM15, SMS, SNAI2, SNHG15, SNRPB, SNRPC, SNRPD1, SNRPD2, SNRPF, SNRPG, SRM, SRP14, SSB, TIMM13, TIMM44, TMC6, TP53, TPI1, TPRKB, TRAP1, TRIM28, TRPM1, TSR1, TUBA1B, TULP4, TXNDC17, TYMS, UBL5, UCK2, UHRF1, USMG5, USP22, VCY1B, VPS72, XIST, YWHAE, ZFAS1, ZNF286A |
| Resistance down | Jerby-Arnon et al. 2018 (PMID: 30388455) | AHNAK, APOD, ATP1A1, B2M, CD44, CD63, CTSB, CTSD, FOS, GRN, HLA-A, HLA-B, HLA-C, HLA-E, HLA-H, LAMP2, LGALS3, LGALS3BP, NPC2, PSAP, SERPINE2, TAPBP, TIMP2, A2M, ACSL3, AEBP1, AGA, APOC2, APOE, ATP1B1, CD151, CD47, CD58, CD59, CDH19, CSPG4, CST3, CTSA, CTSL1, CTSO, CYP27A1, DAG1, DDR1, EEA1, EMP1, EVA1A, FBXO32, FGFR1, GAA, GPNMB, GSN, HLA-F, HSPA1A, IRF4, ITGA3, KCNN4, KLF4, LEF1-AS1, LRPAP1, MFGE8, MIA, MT2A, NEAT1, NPC1, NSG1, PROS1, S100A6, S100B, SAT1, SCARB2, SDC3, SEC11C, SERPINA3, SGK1, SLC26A2, SLC5A3, STOM, STX7, TAPBPL, TIMP1, TIMP3, TM4SF1, TMED10, TPP1, TSC22D3, TYR, UBC, VAT1, WBP2, XAGE1D, ACSL4, ACTA2, ADM, ANGPTL4, ANXA1, ANXA2, APLP2, APOL1, ARL6IP5, ARSA, ATF3, ATP1B3, ATP6V0C, BACE2, BBX, BCL6, C4A, C6ORF226, CALU, CARD16, CASP1, CAST, CAV1, CAV2, CCND3, CCR10, CD9, CDH1, CHI3L1, CITED1, CLIC4, CORO1A, CRELD1, CRYAB, CSGALNACT1, CXCR4, CYP4V2, DCBLD2, DDX17, DDX5, DPYSL2, DUSP4, DUSP6, ECM1, EGR1, EPHX2, ERBB3, EZH1, FAM3C, FCGR2C, FCRLA, FLJ39051, FLJ43663, FLNA, FMN1, FRZB, FSTL3, FTH1, GADD45B, GATSL3, GEM, GJB1, GOLGB1, GPR155, GPR56, HLA-DRB5, HLA-G, HPCAL1, HTATIP2, IDI2-AS1, IFI27, IFI27L2, IFI35, IFI6, IGF1R, IGFBP7, IGSF8, IL1RAP, IL6ST, ITGA6, ITGA7, ITGB1, ITGB3, ITM2B, JMJD7, JUN, KLF6, LAMB2, LCP1, LEPROT, LGALS1, LGMN, LINC00518, LOC100126784, LOC100506190, LOC100506714, LOC100507463, LPL, LY6E, LY96, LYRM9, MAGEC2, MALAT1, MATN2, MCAM, MFI2, MMP14, MPZ, MT1E, MT1M, MT1X, MTRNR2L1, MTRNR2L10, MTRNR2L2, MTRNR2L3, MTRNR2L4, MTRNR2L5, MTRNR2L6, MTRNR2L7, MTRNR2L8, MYO1D, NAV2, NFE2L1, NFKBIA, NFKBIZ, NMRK1, NNMT, NR4A1, P2RX4, PAGE5, PDE4DIP, PDK4, PERP, PIK3IP1, PLP2, PRKCDBP, PRNP, PRSS23, PSMB9, PTRF, PYGB, QPCT, RAB27A, RBP7, RDH5, RNF145, RNF213, RPS4Y1, RTP4, S100A1, S100A13, SCCPDH, SDCBP, SEL1L, SEMA3B, SERINC1, SERPINA1, SGCE, SHC4, SLC20A1, SLC22A18, SLC39A14, SLC7A5P1, SLC7A8, SNX9, SOD1, SORT1, SP100, SPESP1, SPINT1, SPON2, SPP1, SPRY2, SQSTM1, SRPX, ST3GAL6-AS1, ST6GALNAC2, STRIP2, SYNE2, SYNGR2, SYPL1, TF, TFAP2A, TGOLN2, THBD, TMBIM6, TMED9, TMEM255A, TMEM66, TMX4, TNC, TNFSF4, TRIM22, TRIML2, TSPYL2, TTLL1, TXNIP, UCN2, UPP1, WDFY1, ZBTB20, ZBTB38 |

#### Peng T-cell analysis (Figure 2I)

| Gene set | Reference | Gene members |
|---|---|---|
| T-cell cytotoxicity | MSigDB GO biological process; MSigDB 2026.1.Hs; GOBP_T_CELL_MEDIATED_CYTOTOXICITY; https://amigo.geneontology.org/amigo/term/GO:0001913 | AGER, AZGP1, B2M, CADM1, CD1A, CD1B, CD1C, CD1D, CD1E, CEACAM1, CRTAM, CTSC, CTSH, CYRIB, EBAG9, EMP2, FADD, FCGR2B, GFUS, GZMM, HLA-A, HLA-B, HLA-C, HLA-DRA, HLA-DRB1, HLA-E, HLA-F, HLA-G, HLA-H, HPRT1, IL12A, IL12B, IL12RB1, IL23A, IL23R, IL7R, KLRC1, KLRD1, LILRB1, MICA, MR1, NCKAP1L, NECTIN2, P2RX7, PPP3CB, PRF1, PTPRC, PVR, RAB27A, RAET1E, RAET1G, RAET1L, RIPK3, SLC22A13, STX7, TAP2, ULBP1, ULBP2, ULBP3, XCL1 |
| TCR signaling | MSigDB GO biological process; MSigDB 2026.1.Hs; GOBP_T_CELL_RECEPTOR_SIGNALING_PATHWAY; https://amigo.geneontology.org/amigo/term/GO:0050852 | ABL1, ADA, BCAR1, BCL10, BRAF, BTK, BTN1A1, BTN2A1, BTN2A2, BTN2A3P, BTN3A1, BTN3A2, BTN3A3, BTNL10P, BTNL2, BTNL3, BTNL8, BTNL9, BTRC, CACNB3, CACNB4, CARD11, CBL, CBLB, CCR7, CD160, CD226, CD247, CD274, CD276, CD28, CD2AP, CD300A, CD3D, CD3E, CD3G, CD4, CD80, CD81, CD86, CD8A, CD8B, CEACAM1, CLEC2A, CLEC2B, CLEC2D, CRKL, CSK, CTLA4, CYLD, DENND1B, DGKZ, DUSP22, DUSP3, EIF2B1, EIF2B2, EIF2B3, EIF2B4, EIF2B5, ELF1, ERMAP, EZR, FCHO1, FGL1, FOSL2, FOXP3, FYB1, FYB2, FYN, GATA3, GBP1, HHLA2, HLA-A, HLA-DPB1, HLA-DQB1, HLA-DRB1, HLA-DRB3, HRAS, ICOSLG, IKBKB, IKBKG, INPP5D, ITK, ITPRIPL1, KCNN4, KHDRBS1, LAG3, LAPTM5, LAT, LCK, LCP2, LGALS3, LILRB4, LIME1, LIPA, MALT1, MAP3K7, MAPK1, MOG, NCK1, NECTIN2, NFKBID, NFKBIZ, PAWR, PDCD1, PDCD1LG2, PDE4B, PDE4D, PHPT1, PIK3CA, PIK3CD, PLCG1, PLCG2, PRAM1, PRKD2, PRNP, PSEN1, PTPN11, PTPN2, PTPN22, PTPN6, PTPRC, PTPRJ, PVRIG, RAB29, RBCK1, RC3H1, RC3H2, RFTN1, RIPK2, RNF31, SH2D1A, SHB, SIVA1, SKAP1, SLA2, SLC39A6, SPPL3, STK11, STOML2, TEC, TESPA1, THEMIS, THEMIS2, THY1, TNFRSF21, TRAC, TRAF6, TRAT1, TRBC1, TRBC2, TRDC, TRGC1, TRGC2, TXK, UBASH3A, UBE2N, UBR2, VTCN1, WNK1, ZAP70, ZC3H12A, ZNF683 |
| CD8 T-cell activation | MSigDB GO biological process; MSigDB 2026.1.Hs; GOBP_CD8_POSITIVE_ALPHA_BETA_T_CELL_ACTIVATION; https://amigo.geneontology.org/amigo/term/GO:0036037 | BCL2, CBFB, CD274, CLEC4A, CRTAM, DAPL1, EOMES, GPR18, HFE, HLA-A, HLA-E, IRF1, LILRB1, LILRB4, MAPK8IP1, NCKAP1L, PSMA1, PSMA2, PSMA3, PSMA4, PSMA5, PSMA6, PSMA7, PSMB1, PSMB10, PSMB11, PSMB2, PSMB3, PSMB4, PSMB9, RUNX1, RUNX3, SH3RF1, SLC4A2, SOCS1, TNFSF8, TOX, VSIR, WDFY4, XCL1, ZBTB7B |
| IFN-gamma response | MSigDB Hallmark; Liberzon et al. 2015 (PMID: 26771021); MSigDB 2026.1.Hs; HALLMARK_INTERFERON_GAMMA_RESPONSE | ADAR, APOL6, ARID5B, ARL4A, AUTS2, B2M, BANK1, BATF2, BPGM, BST2, BTG1, C1R, C1S, CASP1, CASP3, CASP4, CASP7, CASP8, CCL2, CCL5, CCL7, CD274, CD38, CD40, CD69, CD74, CD86, CDKN1A, CFB, CFH, CIITA, CMKLR1, CMPK2, CMTR1, CSF2RB, CXCL10, CXCL11, CXCL9, DDX60, DHX58, EIF2AK2, EIF4E3, EPSTI1, FAS, FCGR1A, FGL2, FPR1, GBP4, GBP6, GCH1, GPR18, GZMA, HELZ2, HERC6, HIF1A, HLA-A, HLA-B, HLA-DMA, HLA-DQA1, HLA-DRB1, HLA-G, ICAM1, IDO1, IFI27, IFI30, IFI35, IFI44, IFI44L, IFIH1, IFIT1, IFIT2, IFIT3, IFITM2, IFITM3, IFNAR2, IL10RA, IL15, IL15RA, IL18BP, IL2RB, IL4R, IL6, IL7, IRF1, IRF2, IRF4, IRF5, IRF7, IRF8, IRF9, ISG15, ISG20, ISOC1, ITGB7, JAK2, KLRK1, LAP3, LATS2, LCP2, LGALS3BP, LY6E, LYSMD2, MARCHF1, MT2A, MTHFD2, MVP, MX1, MX2, MYD88, NAMPT, NCOA3, NFKB1, NFKBIA, NLRC5, NMI, NOD1, NUP93, OAS2, OAS3, OASL, OGFR, P2RY14, PARP12, PARP14, PDE4B, PELI1, PFKP, PIM1, PLA2G4A, PLSCR1, PML, PNP, PNPT1, PSMA2, PSMA3, PSMB10, PSMB2, PSMB8, PSMB9, PSME1, PSME2, PTGS2, PTPN1, PTPN2, PTPN6, RAPGEF6, RBCK1, RIGI, RIPK1, RIPK2, RNF213, RNF31, RSAD2, RTP4, SAMD9L, SAMHD1, SECTM1, SELP, SERPING1, SLAMF7, SLC25A28, SOCS1, SOCS3, SOD2, SP110, SPPL2A, SRI, SSPN, ST3GAL5, ST8SIA4, STAT1, STAT2, STAT3, STAT4, TAP1, TAPBP, TDRD7, TMT1B, TNFAIP2, TNFAIP3, TNFAIP6, TNFSF10, TOR1B, TRAFD1, TRIM14, TRIM21, TRIM25, TRIM26, TXNIP, UBE2L6, UPP1, USP18, VAMP5, VAMP8, VCAM1, WARS1, XAF1, XCL1, ZBP1, ZNFX1 |
| IL-2/STAT5 signaling | MSigDB Hallmark; Liberzon et al. 2015 | ABCB1, ADAM19, AGER, AHCY, AHNAK, AHR, ALCAM, AMACR, ANXA4, APLP1, ARL4A, |

| Gene set | Reference | Gene members |
| --- | --- | --- |
| | (PMID: 26771021); MSigDB 2026.1.Hs; HALLMARK_IL2_STAT5_SIGNALING | BATF, BATF3, BCL2, BCL2L1, BHLHE40, BMP2, BMPR2, CA2, CAPG, CAPN3, CASP3, CCND2, CCND3, CCNE1, CCR4, CD44, CD48, CD79B, CD81, CD83, CD86, CDC42SE2, CDC6, CDCP1, CDKN1C, CISH, CKAP4, COCH, COL6A1, CSF1, CSF2, CST7, CTLA4, CTSZ, CXCL10, CYFIP1, DCPS, DENND5A, DHRS3, DRC1, ECM1, EEF1AKMT1, EMP1, ENO3, ENPP1, EOMES, ETFBKMT, ETV4, F2RL2, FAH, FGL2, FLT3LG, FURIN, GABARAPL1, GADD45B, GALM, GATA1, GBP4, GLIPR2, GPR65, GPR83, GPX4, GSTO1, GUCY1B1, HIPK2, HK2, HOPX, HUWE1, HYCC2, ICOS, IFITM3, IFNGR1, IGF1R, IGF2R, IKZF2, IKZF4, IL10, IL10RA, IL13, IL18R1, IL1R2, IL1RL1, IL2RA, IL2RB, IL3RA, IL4R, IRF4, IRF6, IRF8, ITGA6, ITGAE, ITGAV, ITIH5, KLF6, LCLAT1, LIF, LRIG1, LRRC8C, LTB, MAFF, MAP3K8, MAP6, MAPKAPK2, MUC1, MXD1, MYC, MYO1C, MYO1E, NCOA3, NCS1, NDRG1, NFIL3, NFKBIZ, NOP2, NRP1, NT5E, ODC1, P2RX4, P4HA1, PDCD2L, PENK, PHLDA1, PHTF2, PIM1, PLAGL1, PLEC, PLIN2, PLPP1, PLSCR1, PNP, POU2F1, PRAF2, PRKCH, PRNP, PTCH1, PTGER2, PTH1R, PTRH2, PUS1, RABGAP1L, RGS16, RHOB, RHOH, RNH1, RORA, RRAGD, S100A1, SCN9A, SELL, SELP, SERPINB6, SERPINC1, SH3BGRL2, SHE, SLC1A5, SLC29A2, SLC2A3, SLC39A8, SMPDL3A, SNX14, SNX9, SOCS1, SOCS2, SPP1, SPRED2, SPRY4, ST3GAL4, SWAP70, SYNGR2, SYT11, TGM2, TIAM1, TLR7, TNFRSF18, TNFRSF1B, TNFRSF21, TNFRSF4, TNFRSF8, TNFRSF9, TNFSF10, TNFSF11, TRAF1, TTC39B, TWSG1, UCK2, UMPS, WLS, XBP1 |
| T-cell dysfunction | Jiang et al., Nature Medicine 2018 (PMID: 30127393); Figure 1c positive 48-gene subset | ADAM19, ADAMTS17, ADGRG5, ANKRD29, ARID3B, BTN3A1, CD274, CD5, COL11A2, COQ10A, DIDO1, DNAJC30, ELMO1, FAM65B, GPR155, GUCA1A, ICOS, IL2RB, KCNA5, KCNMA1, KHNYN, LIME1, LRMP, MAL, NAV2, NDST3, NDST4, NFATC3, NLRC5, NUB1, PNMT, POU2F2, RORA, SERPINB9, SFN, SPN, STARD3, TGFB1, TMEM130, TMPRSS3, TREML1, USH1G, VOPP1, VSNL1, WFS1, WNT10A, XCL1, ZNFX1 |
| GZMK+ exhausted-like program | Zheng et al., Science 2021 (PMID: 34914499); CD8.c11.Tex.PDCD1 top-50 markers | ACP5, AKAP5, CADM1, CCL3, CCL3L3, CCL5, CD200R1, CD27, CD38, CD74, CST7, CTLA4, CXCL13, CXCR6, DUSP4, FABP5, GZMA, GZMK, HAVCR2, HLA-A, HLA-DMA, HLA-DPA1, HLA-DPB1, HLA-DQA1, HLA-DQB1, HLA-DRA, HLA-DRB1, HLA-DRB5, HMOX1, HNRNPLL, ICOS, ITM2A, LAG3, LYST, MIR155HG, NAB1, NKG7, PDCD1, PTMS, RGS1, SIRPG, SNAP47, TIGIT, TMEM155, TNFRSF9, TNFSF4, TOX, TSC22D1, TTN, VCAM1 |
| Terminally exhausted program | Zheng et al., Science 2021 (PMID: 34914499); CD8.c12.Tex.CXCL13 top-50 markers | ACP5, AFAP1L2, AHI1, AKAP5, CD200, CD27, CD82, CTLA4, CXCL13, DUSP4, ENTPD1, ETV1, FAM3C, FKBP1A, GAPDH, GEM, GOLIM4, GZMB, HAVCR2, HMOX1, KIR2DL4, KRT86, LAG3, LAYN, LMCD1, MIR155HG, MS4A6A, MYO1E, MYO7A, NDFIP2, PDCD1, PDE7B, PDLIM4, PHLDA1, RBPJ, RGS1, RGS2, SIRPG, SNAP47, SNX9, SRGAP3, TBC1D4, TIGIT, TNFRSF18, TNFRSF9, TNFSF4, TNS3, TOX, VCAM1, ZBED2 |
| TCF7+ progenitor-like program | Zheng et al., Science 2021 (PMID: 34914499); CD8.c14.Tex.TCF7 top-50 markers | BATF, BTLA, C1orf228, CAV1, CCR7, CD200, CD27, CD79A, CHGB, CHN1, COL9A2, CORO1B, CPM, CXCL13, EBI3, EEF1A1, EPHX2, FAAH2, FGFR1, GEM, GK, GNG4, IGFBP4, IGFL2, IL6R, ITM2A, LHFP, LIMS2, LY96, MAGEH1, MS4A6A, MYL6B, NMB, NR3C1, PASK, PHACTR2, PTPN13, PTPN14, RPS8, SELL, SESN3, SMCO4, TBC1D4, TCF7, THADA, TIGIT, TNFRSF4, TOX, TSHZ2, UNQ6494 |

#### Mouse CD8+ T-cell RNA-seq analysis (Figure 4I)

All 13 tested programs are listed. * indicates the nine programs displayed in Figure 4I (FDR $< 0.05$, Benjamini-Hochberg correction across all 13). Gene members are the frozen mouse-mapped definitions before filtering to the ranked gene list; symbols retain the uppercase format used in the analysis.

| Gene set | Reference | Gene members |
| --- | --- | --- |
| Interferon gamma response * | MSigDB 2026.1.Hs; mouse ortholog mapping. HALLMARK_INTERFERON_GAMMA_RESPONSE | ADAR, APOL6, ARID5B, ARL4A, AUTS2, B2M, BANK1, BATF2, BPGM, BST2, BTG1, C1RB, C1S1, CASP1, CASP3, CASP4, CASP7, CASP8, CCL2, CCL5, CCL7, CD274, CD38, CD40, CD69, CD74, CD86, CDKN1A, CFB, CFH, CIITA, CMKLR1, CMPK2, CMTR1, CSF2RB2, CXCL10, CXCL11, CXCL9, DDX60, DHX58, EIF2AK2, EIF4E3, EPSTI1, FAS, FCGR1, FGL2, |

| Gene set | Reference | Gene members |
| --- | --- | --- |
| | Liberzon et al. 2015 (PMID: 26771021). | FPR1, GBP3, GBP10, GBP4, GBP8, GBP9, GCH1, GPR18, GZMA, HELZ2, HERC6, HIF1A, H2-Q10, H2-Q7, GM8909, H2-D1, H2-M2, H2-DMA, H2-AA, H2-EB1, H2-M3, ICAM1, IDO1, IFI27, IFI27L2B, IFI30, IFI35, IFI44, IFI44L, IFIH1, IFIT1BL1, IFIT2, IFIT3, IFITM2, IFITM3, IFNAR2, IL10RA, IL15, IL15RA, IL18BP, IL2RB, IL4RA, IL6, IL7, IRF1, IRF2, IRF4, IRF5, IRF7, IRF8, IRF9, ISG15, ISG20, ISOC1, ITGB7, JAK2, KLRK1, LAP3, LATS2, LCP2, LGALS3BP, LY6E, LYSMD2, MARCHF1, MT2, MTHFD2, MVP, MX2, MYD88, NAMPT, NCOA3, NFKB1, NFKBIA, NLRC5, NMI, NOD1, NUP93, OAS2, OAS3, OASL1, OGFR, F630111L10RIK, PARP12, PARP14, PDE4B, PELI1, PFKP, PIM1, PLA2G4A, PLSCR1, PML, PNP2, PNPT1, PSMA2, PSMA3, PSMB10, PSMB2, PSMB8, PSMB9, PSME1, PSME2, PTGS2, PTPN1, PTPN2, PTPN6, RAPGEF6, RBCK1, RIGI, RIPK1, RIPK2, RNF213, RNF31, RSAD2, RTP4, SAMD9L, SAMHD1, SECTM1A, SELP, SERPING1, SLAMF7, SLC25A28, SOCS1, SOCS3, SP110, SPPL2A, SRI, SSPN, ST3GAL5, ST8SIA4, STAT1, STAT2, STAT3, STAT4, TAP1, TAPBP, TDRD7, METTL7B, TNFAIP2, TNFAIP3, TNFAIP6, TNFSF10, TOR1B, TRAFD1, TRIM14, TRIM21, TRIM25, TRIM26, TXNIP, UBE2L6, UPP1, USP18, VAMP5, VAMP8, VCAM1, WARS1, XAF1, XCL1, ZBP1, ZNFX1 |
| Interferon alpha response * | MSigDB 2026.1.Hs; mouse ortholog mapping.<br>HALLMARK_INTERFERON_ALPHA_RESPONSE<br>Liberzon et al. 2015 (PMID: 26771021). | ADAR, B2M, BATF2, BST2, C1S1, CASP1, CASP8, CCRL2, CD47, CD74, CMPK2, CMTR1, CNP, CSF1, CXCL10, CXCL11, DDX60, DHX58, EIF2AK2, ELF1, EPSTI1, GBP2, GBP3, GMPR, HELZ2, HERC6, H2-Q10, H2-Q7, IFI27, IFI27L2B, IFI30, IFI35, IFI44, IFI44L, IFIH1, IFIT2, IFIT3, IFITM1, IFITM2, IFITM3, IL15, IL4RA, IL7, IRF1, IRF2, IRF7, IRF9, ISG15, ISG20, LAMP3, LAP3, LGALS3BP, LPAR6, LY6E, MOV10, MVB12A, MX2, NCOA7, NMI, NUB1, OAS1A, OAS1G, OASL1, OGFR, PARP12, PARP14, PARP9, PLSCR1, PNPT1, PROCR, PSMA3, PSMB8, PSMB9, PSME1, PSME2, RIPK2, RNF31, RSAD2, RTP4, SAMD9L, SELL, SLC25A28, SP110, STAT2, TAP1, TDRD7, TENT5A, TMEM140, TRAFD1, TRIM14, TRIM21, TRIM25, TRIM26, TRIM12C, TRIM5, TXNIP, UBA7, UBE2L6, USP18, WARS1 |
| Allograft rejection * | MSigDB 2026.1.Hs; mouse ortholog mapping.<br>HALLMARK_ALLOGRAFT_REJECTION<br>Liberzon et al. 2015 (PMID: 26771021). | AARS, ABCE1, ABI1, ACHE, ACVR2A, AKT1, APBB1, B2M, BCAT1, BCL10, BCL3, BRCA1, C2, CAPG, CARTPT, CCL11, CCL19, CCL2, CCL22, CCL4, CCL5, CCL7, CCND2, CCND3, CCR1, CCR2, CCR5, CD1D1, CD2, CD247, CD28, CD3D, CD3E, CD3G, CD4, CD40, CD40LG, CD47, CD7, CD74, CD79A, CD80, CD86, CD8A, CD8B1, CD96, CDKN2A, CFP, CRTAM, CSF1, CSK, CTSS, CXCL13, CXCL9, CXCR3, DARS, DEGS1, DYRK3, EGFR, EIF3A, EIF3D, EIF3J1, EIF3J2, EIF4G3, EIF5A, ELANE, ELF4, EREG, ETS1, F2, F2R, FAS, FASL, FCGR2B, FGR, FLNA, FYB, GALNT1, GBP2, GCNT1, GLMN, GPR65, GZMA, GZMB, HCLS1, HDAC9, HIF1A, H2-Q10, H2-Q7, H2-DMA, H2-DMB1, H2-OA, H2-OB, H2-AA, H2-EA, H2-T23, H2-M3, ICAM1, ICOSL, IFNAR2, IFNG, IFNGR1, IFNGR2, IGSF6, IKBKB, IL10, IL11, IL12A, IL12B, IL12RB1, IL13, IL15, IL16, IL18, IL18RAP, IL1B, IL2, IL27RA, IL2RA, IL2RB, IL2RG, IL4, IL4RA, IL6, IL7, IL9, INHBA, INHBB, IRF4, IRF7, IRF8, ITGAL, ITGB2, ITK, JAK2, KLRD1, KRT1, LCK, LCP2, LIF, LTB, LY75, LY86, LYN, MAP3K7, MAP4K1, MBL2, MMP9, MRPL3, MTIF2, NCF4, NCK1, NCR1, NLRP3, NME1, NOS2, NPM1, PF4, PRF1, PRKCB, PRKCG, PSMB10, PTPN6, PTPRC, RARS, RIPK2, RPL39, RPL3L, RPL9, RPS19, RPS3A1, RPS9, SIT1, SOCS1, SOCS5, SPI1, SRGN, ST8SIA4, STAB1, STAT1, STAT4, TAP1, TAP2, TAPBP, TGFB1, TGFB2, THY1, TIMP1, TLR1, TLR2, TLR3, TLR6, TNF, TPD52, TRAF2, TRAT1, UBE2D1, UBE2N, WARS1, WAS, ZAP70 |
| Inflammatory response * | MSigDB 2026.1.Hs; mouse ortholog mapping.<br>HALLMARK_INFLAMMATORY_RESPONSE<br>Liberzon et al. 2015 (PMID: 26771021). | ABCA1, ABI1, ACVR1B, ACVR2A, ADGRE1, ADM, ADORA2B, ADRM1, AHR, APLNR, AQP9, ATP2A2, ATP2B1, ATP2C1, AXL, BDKRB1, BEST1, BST2, BTG2, C3AR1, C5AR1, CALCRL, CCL17, CCL2, CCL20, CCL22, CCL24, CCL5, CCL7, CCR7, CCRL2, CD14, CD40, CD48, CD55, CD55B, CD69, CD70, CD82, CDKN1A, CHST2, CLEC5A, CMKLR1, CSF1, CSF3, CSF3R, CX3CL1, CXCL10, CXCL11, CXCL5, CXCL9, CXCR6, CYBB, DCBLD2, EBI3, EDN1, EIF2AK2, EMP3, EREG, F3, FFAR2, FPR1, FZD5, GABBR1, GCH1, GNA15, GNAI3, GP1BA, GPC3, GPR132, GPR183, HAS2, HBEGF, HIF1A, HPN, HRH1, ICAM1, ICAM4, ICOSL, IFITM1, |

| Gene set | Reference | Gene members |
| --- | --- | --- |
| | | IFNAR1, IFNGR2, IL10, IL10RA, IL12B, IL15, IL15RA, IL18, IL18R1, IL18RAP, IL1A, IL1B, IL1R1, IL2RB, IL4RA, IL6, IL7R, INHBA, IRAK2, IRF1, IRF7, ITGA5, ITGB3, ITGB8, KCNA3, KCNJ2, KCNMB2, KIF1B, KLF6, LAMP3, LCK, LCP2, LDLR, LIF, LPAR1, LTA, LY6E, LYN, MARCO, MEFV, MEP1A, MET, MMP14, MSR1, MXD1, MYC, NAMPT, NDP, NFKB1, NFKBIA, NLRP3, NMI, NMUR1, NOD2, NPFFR2, OLR1, OPRK1, OSM, OSMR, P2RX4, P2RX7, P2RY2, PCDH7, PDE4B, PDPN, PIK3R5, PLAUR, PROK2, PSEN1, PTAFR, PTGER2, PTGER4, PTGIR, PTPRE, PVR, RAF1, RASGRP1, RELA, RGS1, RGS16, RHOG, RIPK2, RNF144B, ROS1, RTP4, SCARF1, SCN1B, SELE, SELENOS, SELL, SEMA4D, SERPINE1, SGMS2, SLAMF1, SLC11A2, SLC1A2, SLC28A2, SLC28A2B, SLC31A1, SLC31A2, SLC4A4, SLC7A1, SLC7A2, SPHK1, SRI, STAB1, TACR1, TACR3, TAPBP, TIMP1, TLR1, TLR2, TLR3, TNFAIP6, TNFRSF1B, TNFRSF9, TNFSF10, TNFSF15, TNFSF9, TPBG, VIP |
| Interferon gamma signaling * | MSigDB 2026.1.Hs; mouse ortholog mapping.<br>REACTOME_INTERFERON_GAMMA_SIGNALING<br>Reactome: https://reactome.org/ | B2M, CAMK2A, CAMK2B, CAMK2D, CAMK2G, CD44, CIITA, FCGR1, GBP2, GBP3, GBP5, GBP10, GBP4, GBP8, GBP9, GBP7, H2-Q10, H2-Q7, GM8909, H2-D1, H2-M2, H2-AA, H2-AB1, H2-EA, H2-EB1, H2-T23, H2-M3, H2-Q1, H2-Q2, ICAM1, IFI30, IFNG, IFNGR1, IFNGR2, IRF1, IRF2, IRF3, IRF4, IRF5, IRF6, IRF7, IRF8, IRF9, JAK1, JAK2, MAPK1, MAPK3, MID1, MT2, NCAM1, OAS1A, OAS1G, OAS2, OAS3, OASL1, PIAS1, PML, PRKCD, PTAFR, PTPN1, PTPN11, PTPN2, PTPN6, RAF1, SMAD7, SOCS1, SOCS3, SP100, STAT1, SUMO1, TRIM10, TRIM14, TRIM17, TRIM2, TRIM21, TRIM25, TRIM26, TRIM29, TRIM3, TRIM31, TRIM34A, TRIM35, TRIM38, TRIM45, TRIM46, TRIM12C, TRIM5, TRIM6, TRIM62, TRIM68, TRIM8, VCAM1, YBX1 |
| IL-6/JAK/STAT3 signaling * | MSigDB 2026.1.Hs; mouse ortholog mapping.<br>HALLMARK_IL6_JAK_STAT3_SIGNALING<br>Liberzon et al. 2015 (PMID: 26771021). | A2M, ACVR1B, ACVRL1, BAK1, CBL, CCL7, CCR1, CD14, CD36, CD38, CD44, CD9, CNTFR, CRLF2, CSF1, CSF2, CSF2RA, CSF2RB2, CSF3R, CXCL1, CXCL2, CXCL3, CXCL10, CXCL11, CXCL13, CXCL9, DNTT, EBI3, FAS, GRB2, HAX1, HMOX1, IFNAR1, IFNGR1, IFNGR2, IL10RB, IL12RB1, IL13RA1, IL15RA, IL17RA, IL17RB, IL18R1, IL1B, IL1R1, IL1R2, IL2RA, IL2RG, IL3RA, IL4RA, IL6, IL6ST, IL7, IL9R, INHBE, IRF1, IRF9, ITGA4, ITGB3, JUN, LEPR, LTB, LTBR, MAP3K8, MYD88, OSMR, PDGFC, PF4, PIK3R5, PIM1, PLA2G2A, PTPN1, PTPN11, PTPN2, REG1, SOCS1, SOCS3, STAM2, STAT1, STAT2, STAT3, TGFB1, TLR2, TNF, TNFRSF12A, TNFRSF1A, TNFRSF1B, TNFRSF21, TYK2 |
| TNF-alpha signaling via NF-kB * | MSigDB 2026.1.Hs; mouse ortholog mapping.<br>HALLMARK_TNFA_SIGNALING_VIA_NFKB<br>Liberzon et al. 2015 (PMID: 26771021). | ABCA1, ACKR3, AREG, ATF3, ATP2B1, B4GALT1, B4GALT5, BCL2A1A, BCL3, BCL6, BHLHE40, BIRC2, BIRC3, BMP2, BTG1, BTG2, BTG3, CCL2, CCL20, CCL4, CCL5, CCN1, CCND1, CCNL1, CCRL2, CD44, CD69, CD80, CD83, CDKN1A, CEBPB, CEBPD, CFLAR, CLCF1, CSF1, CSF2, CXCL1, CXCL2, CXCL3, CXCL10, CXCL11, CXCL5, DENND5A, DNAJB4, DRAM1, DUSP1, DUSP2, DUSP4, DUSP5, EDN1, EFNA1, EGR1, EGR2, EGR3, EHD1, EIF1, ETS2, F2RL1, F3, FJX1, FOS, FOSB, FOSL1, FOSL2, FUT4, G0S2, GADD45A, GADD45B, GCH1, GEM, GFPT2, GPR183, HBEGF, HES1, ICAM1, ICOSL, ID2, IER2, IER3, IER5, IFIH1, IFIT2, IFNGR2, IL12B, IL15RA, IL18, IL1A, IL1B, IL23A, IL6, IL6ST, IL7R, INHBA, IRF1, IRS2, JAG1, JUN, JUNB, KDM6B, KLF10, KLF2, KLF4, KLF6, KLF9, KYNU, LAMB3, LDLR, LIF, LITAF, MAFF, MAP2K3, MAP3K8, MARCKS, MCL1, MSC, MXD1, MYC, NAMPT, NFAT5, NFE2L2, NFIL3, NFKB1, NFKB2, NFKBIA, NFKBIE, NINJ1, NR4A1, NR4A2, NR4A3, OLR1, PANX1, PDE4B, PDLIM5, PER1, PFKFB3, PHLDA1, PHLDA2, PLAU, PLAUR, PLEK, PLK2, PLPP3, PMEPA1, PNRC1, PPP1R15A, PTGER4, PTGS2, PTPRE, PTX3, RCAN1, REL, RELA, RELB, RHOB, RIGI, RIPK2, RNF19B, SAT1, SDC4, SERPINB2, SERPINB8, SERPINE1, SGK1, SIK1, SLC16A6, SLC2A3, SLC2A6, SMAD3, SNN, SOCS3, SPHK1, SPSB1, SQSTM1, STAT5A, TANK, TAP1, TGIF1, TIPARP, TLR2, TNC, TNF, TNFAIP2, TNFAIP3, TNFAIP6, TNFAIP8, TNFRSF9, TNFSF9, TNIP1, TNIP2, TRAF1, TRIB1, TRIP10, TSC22D1, TUBB2A, VEGFA, YRDC, ZBTB10, ZC3H12A, ZFP36 |
| Phosphorylation of CD3 and TCR zeta | MSigDB 2026.1.Hs; mouse ortholog mapping. | CD247, CD3D, CD3E, CD3G, CD4, CSK, H2-AA, H2-AB1, H2-EA, H2-EB1, LCK, PAG1, |

| Gene set | Reference | Gene members |
| --- | --- | --- |
| chains * | REACTOME_PHOSPHORYLATION_OF_CD3_AND_TCR_ZETA_CHAINS<br>Reactome: https://reactome.org/ | PTPN22, PTPRC, PTPRJ, TRAV16, TRAV16D-DV11, TRAV16N, TRAV19, TRBV15 |
| IL-2/STAT5 signaling * | MSigDB 2026.1.Hs; mouse ortholog mapping.<br>HALLMARK_IL2_STAT5_SIGNALING<br>Liberzon et al. 2015 (PMID: 26771021). | ABCB1A, ADAM19, AGER, AHCY, AHNAK, AHR, ALCAM, AMACR, ANXA4, APLP1, ARL4A, BATF, BATF3, BCL2, BCL2L1, BHLHE40, BMP2, BMPR2, CAR2, CAPG, CAPN3, CASP3, CCND2, CCND3, CCNE1, CCR4, CD44, CD48, CD79B, CD81, CD83, CD86, CDC42SE2, CDC6, CDCP1, CDKN1C, CISH, CKAP4, COCH, COL6A1, CSF1, CSF2, CST7, CTLA4, CTSZ, CXCL10, CYFIP1, DCPS, DENND5A, DHRS3, DRC1, ECM1, EEF1AKMT1, EMP1, ENO3, ENPP1, EOMES, ETFBKMT, ETV4, F2RL2, FAH, FGL2, FLT3L, FURIN, GABARAPL1, GADD45B, GALM, GATA1, GBP3, GLIPR2, GPR65, GPR83, GPX4, GSTO1, GUCY1B1, HIPK2, HK2, HOPX, HUWE1, HYCC2, ICOS, IFITM3, IFNGR1, IGF1R, IGF2R, IKZF2, IKZF4, IL10, IL10RA, IL13, IL18R1, IL1R2, IL1RL1, IL2RA, IL2RB, IL3RA, IL4RA, IRF4, IRF6, IRF8, ITGA6, ITGAE, ITGAV, ITIH5, KLF6, LCLAT1, LIF, LRIG1, LRRC8C, LTB, MAFF, MAP3K8, MAP6, MAPKAPK2, MUC1, MXD1, MYC, MYO1C, MYO1E, NCOA3, NCS1, NDRG1, NFIL3, NFKBIZ, NOP2, NRP1, NT5E, ODC1, P2RX4, P4HA1, PDCD2L, PENK, PHLDA1, PHTF2, PIM1, PLAGL1, PLEC, PLIN2, PLPP1, PLSCR1, PNP2, POU2F1, PRAF2, PRKCH, PRNP, PTCH1, PTGER2, PTH1R, PTRH2, PUS1, RABGAP1L, RGS16, RHOB, RHOH, RNH1, RORA, RRAGD, S100A1, SCN9A, SELL, SELP, SERPINB6A, SERPINC1, SH3BGRL2, SHE, SLC1A5, SLC29A2, SLC2A3, SLC39A8, SMPDL3A, SNX14, SNX9, SOCS1, SOCS2, SPP1, SPRED2, SPRY4, ST3GAL4, SWAP70, SYNGR2, SYT11, TGM2, TIAM1, TLR7, TNFRSF18, TNFRSF1B, TNFRSF21, TNFRSF4, TNFRSF8, TNFRSF9, TNFSF10, TNFSF11, TRAF1, TTC39B, TWSG1, UCK2, UMPS, WLS, XBP1 |
| TCR signaling | MSigDB 2026.1.Hs; mouse ortholog mapping.<br>REACTOME_TCR_SIGNALING<br>Reactome: https://reactome.org/ | ADRM1, BCL10, BTRC, CARD11, CD101, CD247, CD3D, CD3E, CD3G, CD4, CDC34, CHUK, CSK, CUL1, ENAH, EVL, FBXW11, FYB, GRAP2, H2-AA, H2-AB1, H2-EA, H2-EB1, IKBKB, IKBKG, INPP5D, ITK, LAT, LCK, LCP2, MALT1, MAP3K7, NCK1, NFKB1, NFKBIA, PAG1, PAK1, PAK2, PAK3, PDPK1, PIK3CA, PIK3CB, PIK3R1, PIK3R2, PLCG1, PLCG2, PRKCQ, PSMA1, PSMA2, PSMA3, PSMA4, PSMA5, PSMA6, PSMA7, PSMB1, PSMB2, PSMB3, PSMB4, PSMB5, PSMB6, PSMB7, PSMC1, PSMC2, PSMC3, PSMC4, PSMC5, PSMC6, PSMD1, PSMD11, PSMD12, PSMD13, PSMD14, PSMD2, PSMD3, PSMD6, PSMD7, PSMD8, PTEN, PTPN22, PTPRC, PTPRJ, RELA, RIPK2, RPS27A, SEM1, SKP1, TAB2, TRAF6, TRAT1, TRAV16, TRAV16D-DV11, TRAV16N, TRAV19, TRBV15, UBA52, UBB, UBC, UBE2D1, UBE2D2A, UBE2N, UBE2V1, VASP, WAS, ZAP70 |
| Co inhibition by PD-1 | MSigDB 2026.1.Hs; mouse ortholog mapping.<br>REACTOME_CO_INHIBITION_BY_PD_1<br>Reactome: https://reactome.org/ | ADRM1, AGO1, AGO2, AGO3, AGO4, ASH2L, ATF3, B3GNT3, BRD4, BTRC, CCND1, CD247, CD274, CD3D, CD3E, CD3G, CD4, CDK4, COPS5, CREBBP, CSK, CSNK2A1, CSNK2A2, CSNK2B, CTNNB1, CUL1, CUL3, DAD1, DDOST, DERL1, DERL2, DERL3, DPY30, EED, EP300, EPAS1, ERLEC1, ERLIN1, ERLIN2, EZH2, FOS, FOSB, GSK3B, H2AB2, H2AC10, H2AC19, H2AC18, H2AC20, H2AC4, H2AC1, H2AC23, H2AC7, H2AC13, H2AJ, H2AX, H2AZ2, H2BC1, H2BC4, H2BC21, H2BC7, H2BC26-PS, H2BC3, H2BC8, H2BC14, H2BC6, H2BC18, H3F3A, H3F3B, H3C1, H3C11, H3C8, H3C3, H3C15, H3C2, H3C4, H3C7, H3C10, H4C4, H4C6, H4C11, H4C18, H4C2, H4C1, H4C16, H4C14, H4C3, H4C17, H4C12, H4C8, HIF1A, H2-AA, H2-AB1, H2-EA, H2-EB1, IRF1, JAK1, JUN, JUND, KMT2A, KMT2C, LCK, LEF1, MAGT1, MIB2, MOV10, MYC, MYCN, NEK2, NFE2L2, NFKB1, NFKB2, OS9, OST4, OSTC, PDCD1, PDCD1LG2, PRKAA1, PRKAA2, PRKAB1, PRKAB2, PRKAG1, PRKAG2, PRKAG3, PSMA1, PSMA2, PSMA3, PSMA4, PSMA5, PSMA6, PSMA7, PSMB1, PSMB2, PSMB3, PSMB4, PSMB5, PSMB6, PSMB7, PSMC1, PSMC2, PSMC3, PSMC4, PSMC5, PSMC6, PSMD1, PSMD11, PSMD12, PSMD13, PSMD14, PSMD2, PSMD3, PSMD6, PSMD7, PSMD8, PTPN11, PTPN6, RBBP4, RBBP5, RBBP7, RBX1, RELA, RNF185, RNF5, RPN1, RPN2, RPS27A, SEL1L, SEM1, SKP1, SPOP, STAT1, STAT3, STT3A, STT3B, SUZ12, TCF7, TCF7L1, TCF7L2, |

| Gene set | Reference | Gene members |
| --- | --- | --- |
| | | TEAD1, TEAD2, TEAD3, TEAD4, TMEM258, TNRC6A, TNRC6B, TNRC6C, TRAV16, TRAV16D-DV11, TRAV16N, TRAV19, TRBV15, TUSC3, UBA52, UBB, UBC, VCP, WDR5, WWTR1, YAP1, YWHAG |
| Downstream TCR signaling | MSigDB 2026.1.Hs; mouse ortholog mapping.<br>REACTOME_DOWNSTREAM_TCR_SIGNALING<br>Reactome: https://reactome.org/ | ADRM1, BCL10, BTRC, CARD11, CD247, CD3D, CD3E, CD3G, CD4, CDC34, CHUK, CUL1, FBXW11, H2-AA, H2-AB1, H2-EA, H2-EB1, IKBKB, IKBKG, INPP5D, LCK, MALT1, MAP3K7, NFKB1, NFKBIA, PDPK1, PIK3CA, PIK3CB, PIK3R1, PIK3R2, PRKCQ, PSMA1, PSMA2, PSMA3, PSMA4, PSMA5, PSMA6, PSMA7, PSMB1, PSMB2, PSMB3, PSMB4, PSMB5, PSMB6, PSMB7, PSMC1, PSMC2, PSMC3, PSMC4, PSMC5, PSMC6, PSMD1, PSMD11, PSMD12, PSMD13, PSMD14, PSMD2, PSMD3, PSMD6, PSMD7, PSMD8, PTEN, RELA, RIPK2, RPS27A, SEM1, SKP1, TAB2, TRAF6, TRAT1, TRAV16, TRAV16D-DV11, TRAV16N, TRAV19, TRBV15, UBA52, UBB, UBC, UBE2D1, UBE2D2A, UBE2N, UBE2V1 |
| Regulation of t cell activation by CD28 family | MSigDB 2026.1.Hs; mouse ortholog mapping.<br>REACTOME_REGULATION_OF_T_CELL_ACTIVATION_BY_CD28_FAMILY<br>Reactome: https://reactome.org/ | ADRM1, AGO1, AGO2, AGO3, AGO4, AKT1, AKT2, AKT3, ASH2L, ATF3, B3GNT3, BRD4, BTLA, BTRC, CCND1, CD247, CD274, CD28, CD3D, CD3E, CD3G, CD4, CD80, CD86, CDC42, CDK4, COPS5, CREBBP, CSK, CSNK2A1, CSNK2A2, CSNK2B, CTLA4, CTNNB1, CUL1, CUL3, DAD1, DDOST, DERL1, DERL2, DERL3, DPY30, EED, EP300, EPAS1, ERLEC1, ERLIN1, ERLIN2, EZH2, FOS, FOSB, FYN, GRAP2, GRB2, GSK3B, H2AB2, H2AC10, H2AC19, H2AC18, H2AC20, H2AC4, H2AC1, H2AC23, H2AC7, H2AC13, H2AJ, H2AX, H2AZ2, H2BC1, H2BC4, H2BC21, H2BC7, H2BC26-PS, H2BC3, H2BC8, H2BC14, H2BC6, H2BC18, H3F3A, H3F3B, H3C1, H3C11, H3C8, H3C3, H3C15, H3C2, H3C4, H3C7, H3C10, H4C4, H4C6, H4C11, H4C18, H4C2, H4C1, H4C16, H4C14, H4C3, H4C17, H4C12, H4C8, HIF1A, H2-AA, H2-AB1, H2-EA, H2-EB1, ICOS, ICOSL, IRF1, JAK1, JUN, JUND, KMT2A, KMT2C, LCK, LEF1, LYN, MAGT1, MAP3K14, MAP3K8, MAPKAP1, MIB2, MLST8, MOV10, MTOR, MYC, MYCN, NEK2, NFE2L2, NFKB1, NFKB2, OS9, OST4, OSTC, PAK1, PAK2, PAK3, PDCD1, PDCD1LG2, PDPK1, PIK3CA, PIK3CB, PIK3CD, PIK3CG, PIK3R1, PIK3R2, PIK3R3, PIK3R5, PIK3R6, PPP2CA, PPP2CB, PPP2R1A, PPP2R1B, PPP2R5A, PPP2R5B, PPP2R5C, PPP2R5D, PPP2R5E, PRKAA1, PRKAA2, PRKAB1, PRKAB2, PRKAG1, PRKAG2, PRKAG3, PRR5, PSMA1, PSMA2, PSMA3, PSMA4, PSMA5, PSMA6, PSMA7, PSMB1, PSMB2, PSMB3, PSMB4, PSMB5, PSMB6, PSMB7, PSMC1, PSMC2, PSMC3, PSMC4, PSMC5, PSMC6, PSMD1, PSMD11, PSMD12, PSMD13, PSMD14, PSMD2, PSMD3, PSMD6, PSMD7, PSMD8, PTPN11, PTPN6, RAC1, RBBP4, RBBP5, RBBP7, RBX1, RELA, RICTOR, RNF185, RNF5, RPN1, RPN2, RPS27A, SEL1L, SEM1, SKP1, SPOP, SRC, STAT1, STAT3, STT3A, STT3B, SUZ12, TCF7, TCF7L1, TCF7L2, TEAD1, TEAD2, TEAD3, TEAD4, THEM4, TMEM258, TNFRSF14, TNRC6A, TNRC6B, TNRC6C, TRAV16, TRAV16D-DV11, TRAV16N, TRAV19, TRBV15, TRIB3, TUSC3, UBA52, UBB, UBC, VAV1, VCP, WDR5, WWTR1, YAP1, YES1, YWHAG |
